# Whole-genome duplication drives reciprocal coevolution of rediploidization and 3D genome architecture

**DOI:** 10.64898/2026.12.01.770628

**Authors:** Jian-Hai Chen, Jen-Yu Wang, Elli Cryan, Tianpeng Wang, Yuvraj Chopra, Nandhakumar Shanmugaraj, Sunil K. Kenchanmane Raju, Brandon S. Gaut, J.J. Emerson

## Abstract

Whole-genome duplication (WGD) is a profound genomic perturbation whose resolution unfolds over millions of years. Here we dissect the coevolution of three-dimensional (3D) genome structure with gene loss and chromosome rearrangement after WGD by comparing *Zea mays* and *Tripsacum dactyloides*, which share an ancestral allotetraploid event, with their close diploid relative *Sorghum bicolor*. We pair a new haplotype-resolved tripsacum assembly with Hi-C-inferred 3D structures and chromatin profiles from all three species and find that ancestral A/B compartment status predicts duplicate gene loss (fractionation) long after WGD. In turn, genome rearrangements shift compartments by moving loci along chromosome arms, and local DNA loss eliminates TAD boundaries. At the largest scale, gene loss reorganizes the nucleus itself: in independently derived polyploids from grasses to *Xenopus*, condensin II dosage deficits accompany stronger centromere clustering.

## Introduction

Whole-genome duplication (WGD) is often followed by rediploidization, during which duplicate genes are lost through fractionation and chromosomes undergo fusions and other rearrangements^1^. WGD events can also lead to the proliferation of transposable elements (TEs), which further reshape genome size and architecture^2^. All of these changes are integrated into three-dimensional (3D) genome structures that affect chromosome integrity, replication timing, gene regulation, and can also sequester TEs in inactive heterochromatin^3–5^. These 3D structures are hierarchical; they range from smaller loops and topologically associating domains (TADs) to Mb-scale A/B compartments, to the nuclear configuration of chromosomes within the nucleus^6–10^. Recent work has shown not only that some 3D structures are conserved across species despite sequence turnover^7,11^ but also that TADs and compartments can change after polyploid events^12^. Nonetheless, the extent of 3D conservation over evolutionary time remains debated^13^, and potential associations among 3D structure, gene fractionation, and rediploidization remain unexplored.

It is known, however, that fractionation is biased by gene function and the subgenome of origin^14–16^. In many polyploids, the subgenome that retains more genes is also more highly expressed, a pattern known as subgenome dominance^17–19^. One hypothesis explaining subgenome dominance is the TE-silencing model, which attributes fractionation bias to reduced expression of genes near TEs; it predicts that TE load drives the loss of homoeologous gene copies^17,18,20–23^. An alternative model considers that the broader chromatin environment of the ancestral locus determines gene loss, because subgenomes can differ in chromatin accessibility^24^. It remains unclear, however, whether differences in TE abundance and chromatin organization predispose genes to loss or arise as a consequence of fractionation, because previous studies have largely characterized these features in the same genomes in which gene loss occurred. One way to examine this temporal progression is to utilize an outgroup that diverged before a WGD event, because it can provide information about the ancestral chromatin state. Information about ancestral chromatin states can, in turn, facilitate assessment of the relative impacts of TE abundance and gene expression on rediploidization and fractionation. It is worth noting that WGD events, fractionation and rearrangement change the amount and arrangement of DNA available to fold. Yet it is unclear how these processes relate to 3D structure and the arrangement of whole chromosomes in the nucleus.

The grass tribe Andropogoneae provides a unique opportunity to investigate evolutionary associations among rediploidization, gene fractionation and 3D structure, based on comparisons among three species: *Zea mays* subsp. *mays* (hereafter ‘maize’), *Tripsacum dactyloides* (hereafter ‘tripsacum’), and *Sorghum bicolor* (hereafter ‘sorghum’). Maize and tripsacum descended from a single shared allotetraploid event that occurred after their divergence from sorghum ∼5–12 million years ago^25–28^ (Fig. 1a). The two genera shared a polyploid ancestral lineage until they diverged 0.7–1.2 million years ago^28^. Hence their post-WGD history includes both a shared polyploidization and independent speciation events that led to their current haploid chromosome numbers of 10 and 18. Gene fractionation has been studied extensively in these species^29,30^. In maize, for example, only 39% of WGD gene pairs remain duplicated; most but not all of these fractionation events occurred prior to the split of maize and tripsacum^17,30,31^. The dominant subgenome (or subgenome 1) of both species retains more genes than the recessive subgenome (or subgenome 2)^17,30,31^ perhaps reflecting different chromatin environments and TE loads between subgenomes^24,32^.

**Fig. 1.**
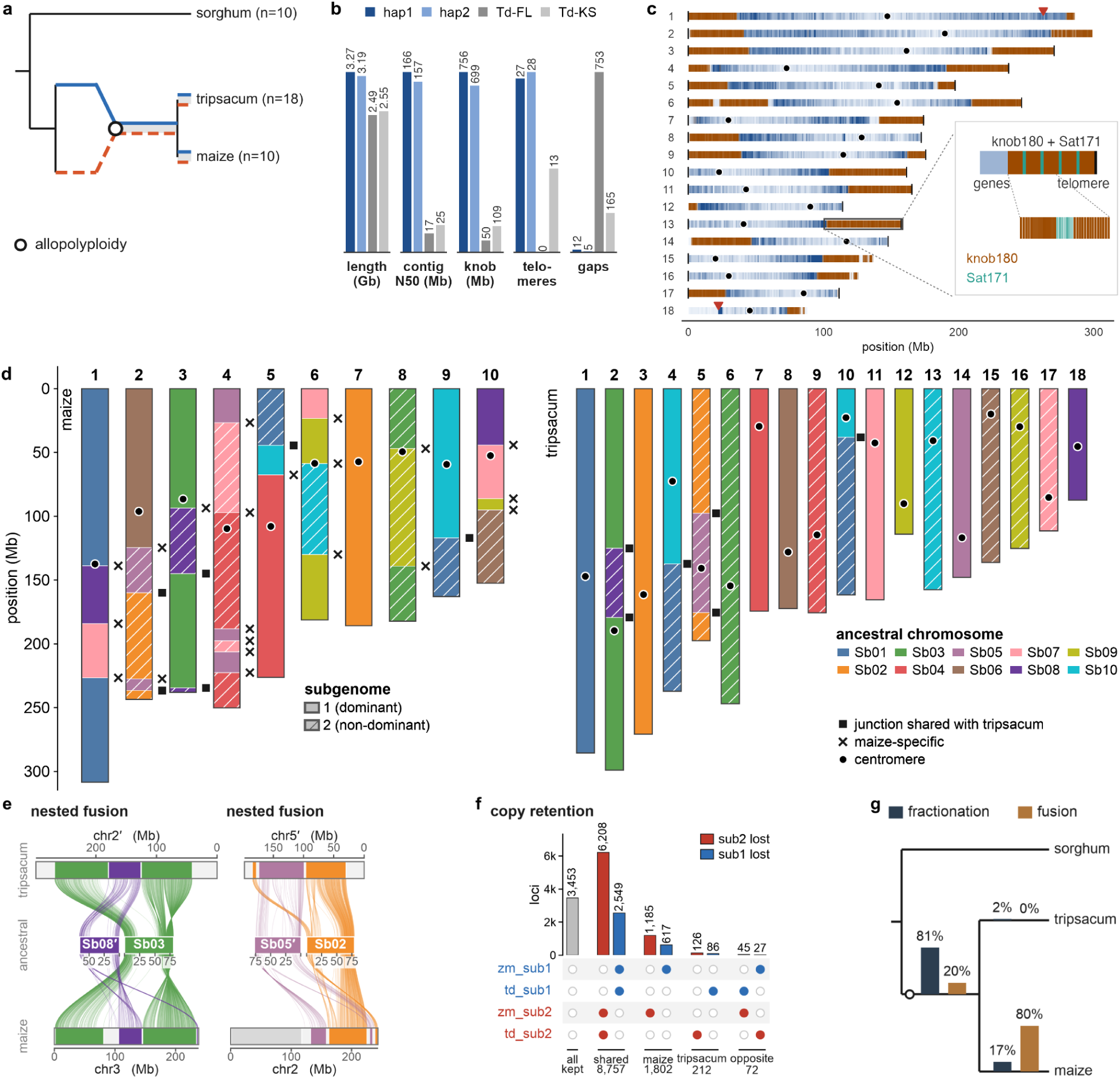
Genome rearrangement and fractionation after the Tripsacinae whole-genome duplication. **a**, Phylogeny of sorghum, tripsacum and maize; open circle, the allopolyploid event; n, haploid chromosome number; blue solid and orange dashed lines, the two parental lineages of the allopolyploid event. **b**, Length, contig N50, knob180 (satellite repeat) content (21-mers from hap1 knob180 arrays, the same set for all four assemblies), telomeric ends (of 36) and gaps of chromosomes 1–18 in the tripsacum assembly Pete2 (haplotypes hap1 and hap2; blue) and in the published Td-FL and Td-KS assemblies^29^ (gray). **c**, Pete2 hap1 chromosomes: gene density (blue), knob180 repeats (brown), centromeres (dots), telomeric repeats (ticks) and contig joins (red triangles). Inset, knob180 interspersed with Sat171 repeats near the chromosome 13 telomere (Sat171 consensus sequence in Supplementary Note 2). **d**, Maize and tripsacum chromosomes colored by sorghum homolog (Sb01–Sb10); hatching, subgenome 2; squares, shared junctions; crosses, maize-specific junctions; dots, centromeres. **e**, The two shared nested fusions (Sb08 into Sb03; Sb05 into Sb02) that reduced 20 chromosomes to 18; top to bottom, tripsacum, ancestral (sorghum) chromosome units and maize; lines, collinear genes; ′, drawn in reverse orientation. **f**, Copy retention at 14,296 sorghum-anchored loci (filled, lost copy; open, retained). Columns, branch of loss: no copy lost (all kept; 3,453; gray), same copy lost in both species (shared; 8,757), maize loss only (1,802), tripsacum loss only (212) or loss in different subgenomes in the two species (opposite; 72). Bars, copies lost from subgenome 2 (red) and subgenome 1 (blue). **g**, Percentage of gene-loss events (navy; n = 10,771) and chromosome fusions (brown; n = 10, from 20 to 10 chromosomes in maize, two shared with tripsacum) on each branch; open circle, allopolyploidy as in a.

Here we study the evolution of 3D structures in the context of a historical polyploidy event and subsequent genome rearrangement and gene fractionation. To do so, we combine a near-complete, haplotype-resolved tripsacum (Pete2) assembly with Hi-C, ATAC-seq and DNA methylation data from all three species. We first reconstruct the timing of gene loss and chromosome fusions, both before and after the divergence of maize and tripsacum, and use these data to address three broad sets of questions. First, which pre-existing chromatin features predict gene fractionation? Using sorghum as an outgroup, and the retained tripsacum copies for losses after the split, we test two models of fractionation: local TE silencing and the broader chromatin environment, including ancestral A/B compartment status. Second, how do 3D structures evolve after WGD? We ask whether chromatin states are inherited with each subgenome, and how rearrangement and fractionation affect different 3D structures at different scales. Finally, if 3D structure predicts fractionation, is this relationship reciprocal? We find that fractionation impacts 3D structure evolution up to the largest scale, the configuration of chromosomes in the nucleus, not only in maize and tripsacum but also in other independently derived species with histories of polyploidy and rediploidization.

## Results

### A near-complete tripsacum assembly recovers the terminal knob arrays

To study the 3D genome evolution following the WGD shared by maize and tripsacum, we used the maize B73 (v5)^33^ and sorghum BTx623 (T2T)^34^ reference genomes (Fig. 1a) and generated a haplotype-resolved assembly of the heterozygous diploid tripsacum accession Pete2 (Pete2 v3). The two published tripsacum assemblies^29^ total 2.60–2.74 Gb, below the estimated genome size of 3.4–3.6 Gb^35,36^. Using ∼58× Nanopore reads (Extended Data Fig. 1a) and Hi-C phasing, we recovered haplotype assemblies of 3.46 and 3.56 Gb (3.27 and 3.19 Gb in chromosomes 1–18), with contig N50 values of 157–166 Mb compared with 17–25 Mb in the published assemblies (Fig. 1b and Extended Data Fig. 1b). Each haplotype contained 10 chromosomes with telomeric repeats at both ends and 99.2–99.4% gene-space completeness, and all 18 chromosomes corresponded one-to-one with those of the published assemblies (Supplementary Figs. 1, 2 and 3, Supplementary Table 1 and Supplementary Note 16). Much of the newly recovered sequence consisted of tandem repeats, particularly the 180-bp knob repeat (knob180)^37^, which accounted for 0.95 Gb (27% of hap1), 74% of it within 30 Mb of chromosome ends, consistent with the large terminal knobs observed cytologically on every chromosome^38^ (Fig. 1c; Supplementary Figs. 4 and 5). The knob180 sub-arrays were separated by arrays of a distinct 171-bp satellite (Sat171; Extended Data Fig. 1c).

### A burst of chromosome fusions on the *Zea* stem lineage

To identify genome rearrangements and subgenomes, we used AnchorWave^39^ to align the maize reference and tripsacum haplotype 1 (hap1) to the sorghum genome. The alignments assigned 88.3% of the B73 genome and 69.0% of tripsacum hap1 to either subgenome 1 (zm_sub1, td_sub1) or subgenome 2 (zm_sub2, td_sub2). Most of the unassigned tripsacum genome consisted of knob180 arrays and centromeres. At the gene level, the maize subgenome assignments matched 99.7% of a published gene-level classification (23,457 of 23,522 genes) and all 37 segments matched published block-level assignments^17,40^ (Fig. 1d; Supplementary Tables 2 and 3). Maize has been reported to be unusually rearranged during rediploidization^29^, and these subgenome assignments allowed us to identify chromosome junctions and rearrangements. We identified at least 27 junctions that combined ancestral chromosomes in maize but only six in tripsacum. All six were, however, shared with maize and therefore predate the divergence of the two genera (Fig. 1d). Four of the shared junctions arose from two nested fusions that reduced the ancestral chromosome number from 20 to 18 (Fig. 1d,e); the other two arose from a reciprocal translocation between Sb01 and Sb10 (Fig. 1d). Published assemblies of six additional *Zea* taxa placed at least eight further fusions (from 18 to 10 chromosomes) on the *Zea* lineage and none on the tripsacum lineage (Fig. 1d; Extended Data Fig. 2). These eight fusions probably occurred within ∼0.6–1.1 million years, between the maize–tripsacum split and the onset of diversification within *Zea*^28,41–43^, a burst of fusions inconsistent with a constant rate over time (exact multinomial test, P = 1.3 × 10⁻⁴; Methods).

### Most fractionation preceded the maize–tripsacum split

We next asked whether gene fractionation followed a similar dynamic—that is, accelerated rates in the maize lineage. Of 16,932 single-copy sorghum genes with collinear anchors in maize or tripsacum, 14,296 retained at least one copy in each genus; at these loci we recorded which subgenome copies (or both) were retained (Fig. 1f). Gene loss showed the opposite temporal pattern to chromosomal fusions: most (81%) of the 10,771 inferred gene-loss events were shared between maize and tripsacum, whereas 17% were maize-specific and 2% were tripsacum-specific (Fig. 1g; Supplementary Table 4), consistent with previous exon-level estimates^30^. The 212 tripsacum-specific losses were fewer than expected under a constant rate (binomial test, P < 10⁻⁵⁶; Supplementary Note 16). As expected, losses fell disproportionately on subgenome 2 in both species, accounting for 70% of the lost copies (71% before the split and 66% in maize afterward). These proportions were unchanged when loci were restricted to the 11,937 sorghum genes with a collinear *Setaria* ortholog, that is, genes present in both diploid outgroups (81% of losses before the split; Supplementary Fig. 6). The observations raise the question of what makes a copy more prone to loss.

### The ancestral A/B compartment predicts which genes are lost

The TE-silencing model attributes gene loss after WGD to nearby TEs^17,18,22,23^ and predicts that loss should track local TE abundance; whether gene loss is also associated with the ancestral or current state of 3D genome organization or other genomic features is not well substantiated. To examine genomic changes in the context of chromatin, we generated Hi-C, ATAC-seq and whole-genome bisulfite sequencing data from young leaves of the three species, identified A/B compartments at 100-kb resolution and called TAD boundaries and loops with three methods each (Methods). Each genome had 655–2,355 TAD boundaries and 760–2,333 loops supported by at least two methods (Extended Data Fig. 3). Compartment and insulation profiles were consistent across processing pipelines (r = 0.95–1.00; Supplementary Fig. 7) and agreed with an independent Hi-C dataset in maize^44^ (r = 0.90). ATAC-seq profiles were reproducible across replicates (r = 0.88–0.94; Supplementary Fig. 7e). Bisulfite conversion rates were at least 99%, and maize gene-body methylation estimates agreed with those from a published methylome^45^ (r = 0.99; Supplementary Note 16).

We asked whether ancestral chromatin state predicts copy loss after WGD. We inferred the ancestral compartment state of each locus from the first eigenvector (E1) of the sorghum outgroup, which lacks the shared WGD (Fig. 2a). Other ancestral features were likewise measured in sorghum (Fig. 2b); these ancestral states correlated with the same features measured at the retained maize and tripsacum copies for compartment, expression, promoter accessibility and CG methylation (Spearman ρ = 0.43–0.64) but only weakly for nearby TE content (ρ = 0.13–0.21; Supplementary Table 5). Across the 13,483 loci (the 14,296 loci of Fig. 1f, excluding 72 loci with opposite losses and 741 without a sorghum T2T position, compartment score or covariate values; Methods), ancestral B loci lost a copy more often than ancestral A loci (P ≤ 0.001; Fig. 2c). We found a similar pattern when ancestral compartments were inferred from a second diploid outgroup, *Setaria italica* (Supplementary Fig. 8a,b). This difference held across most levels of local repeat content, and repeat content itself showed little association with loss among ancestral A loci (Extended Data Fig. 4a). Most of the excess loss at ancestral B loci involved subgenome 2: the subgenome 2 copy was lost at 58% of ancestral B loci and 51% of ancestral A loci (odds ratio, 1.30; 95% CI, 1.14–1.50), whereas loss of the subgenome 1 copy was similar in the two compartments (24% versus 22%; odds ratio, 1.08; 95% CI, 0.94–1.22).

**Fig. 2.**
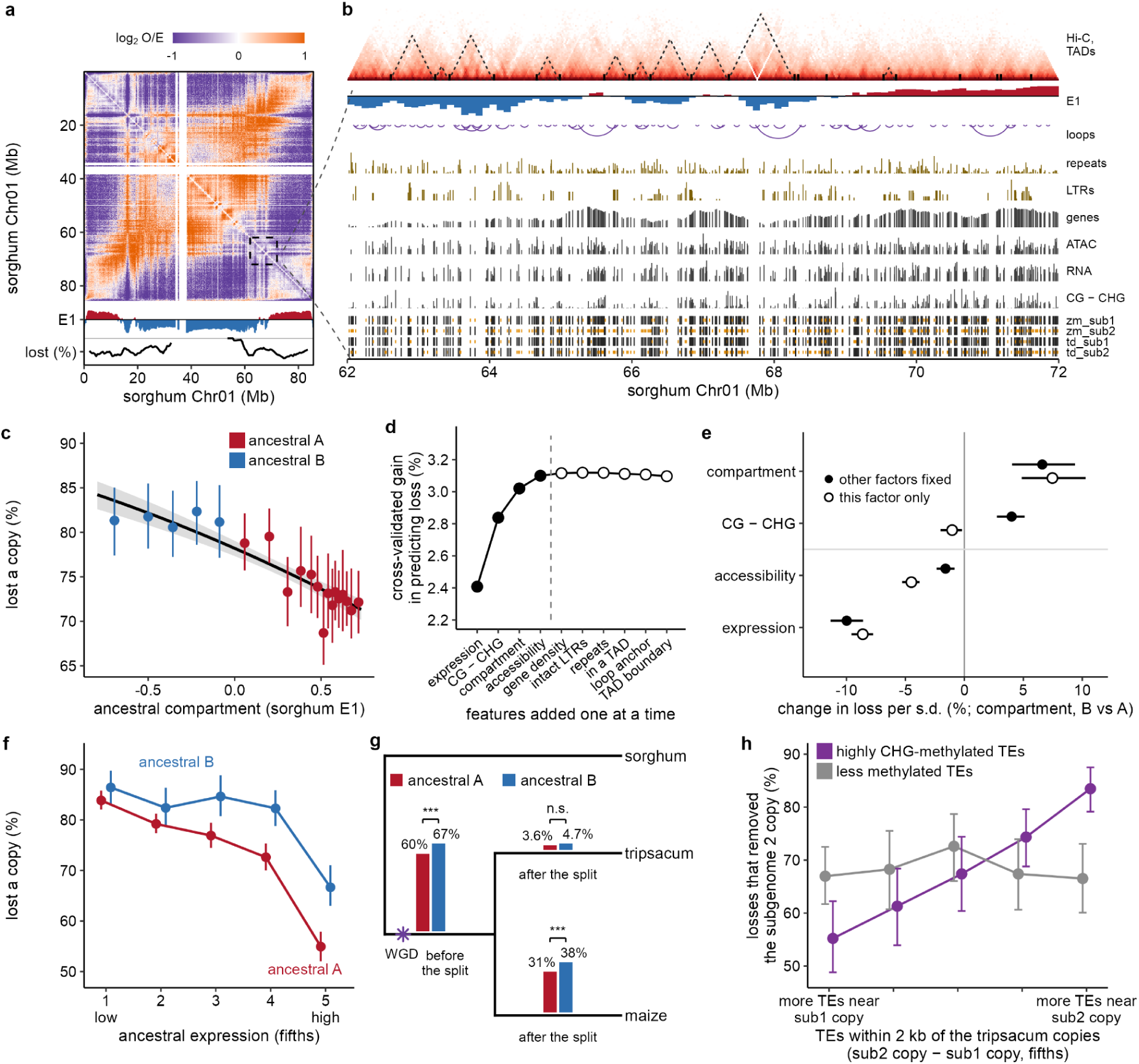
Ancestral compartment identity predicts gene fractionation. **a**, Hi-C contact map of sorghum chromosome 1 (100 kb; log₂ observed/expected), with the compartment score (E1; red, A; blue, B) and the percentage of ancestral loci that lost at least one of their four copies (two in maize, two in tripsacum) (4-Mb windows; 50–100%) below; dashed box, the region in b. **b**, Sorghum chromosome 1, 62–72 Mb: Hi-C contacts within 1 Mb of the diagonal (25 kb) with TAD boundaries (ticks) and TADs (dashed triangles; intervals between adjacent boundaries with ≥ 15% more contacts inside than across their boundaries at the same distance), E1, loops (purple), repeats within 10 kb, intact LTR retrotransposons within 50 kb, genes within 250 kb, promoter accessibility (ATAC), expression (RNA; log₂ of the median TPM across 11 tissue groups of a public sorghum expression atlas, E-MTAB-5956) and gene-body CG − CHG methylation, and the presence (black) or loss (orange) of each locus in zm_sub1, zm_sub2, td_sub1 and td_sub2. **c**, Percentage of loci that lost at least one of the four copies, separated into 20 equal-size groups by the ancestral (sorghum) compartment score (E1); points, means; line, logistic fit (95% CI); P ≤ 0.001 for the E1 slope. **d**, Cross-validated gain in predicting loss (reduction in out-of-fold deviance; Methods) as features are added one at a time in forward-selection order (filled, the four features of the final model; dashed line, end of the final model). **e**, Change in loss per s.d. of each factor in the final model, logit P(L = 1) = 1.09 + 0.39B − 0.56E + 0.23M − 0.09A (L = 1, copy lost; B = 1, ancestral B; E, M and A, standardized expression, gbM and promoter accessibility; compartment, B versus A), with the other factors fixed (filled) or this factor alone (open); negative values, less loss; positive values, more loss. **f**, Percentage of ancestral A (red) and B (blue) loci that lost a copy in each fifth of ancestral expression. **g**, Ancestral A and B loci that lost a copy (%) on each branch, among those with both copies at its start (losses: 8,294 before the split, 1,700 in maize and 197 in tripsacum). **h**, Percentage of maize-specific losses affecting the subgenome 2 copy (n = 1,150), grouped into fifths of the difference in local TE abundance between the two tripsacum copies. Differences were calculated separately for highly (purple; CHG methylation ≥ 0.5) and less (gray; < 0.5) CHG-methylated TEs within 2 kb of each copy. Loci, the loci of Fig. 1f (excluding opposite losses) with a sorghum compartment score and covariate values (13,483; 12,357 in d–f). Error bars (c, e, f, h), 95% CIs (5-Mb block bootstrap); two-sided P from the same replicates; brackets (g), A versus B (***P ≤ 0.001; n.s., P ≥ 0.05).

**Fig. 3.**
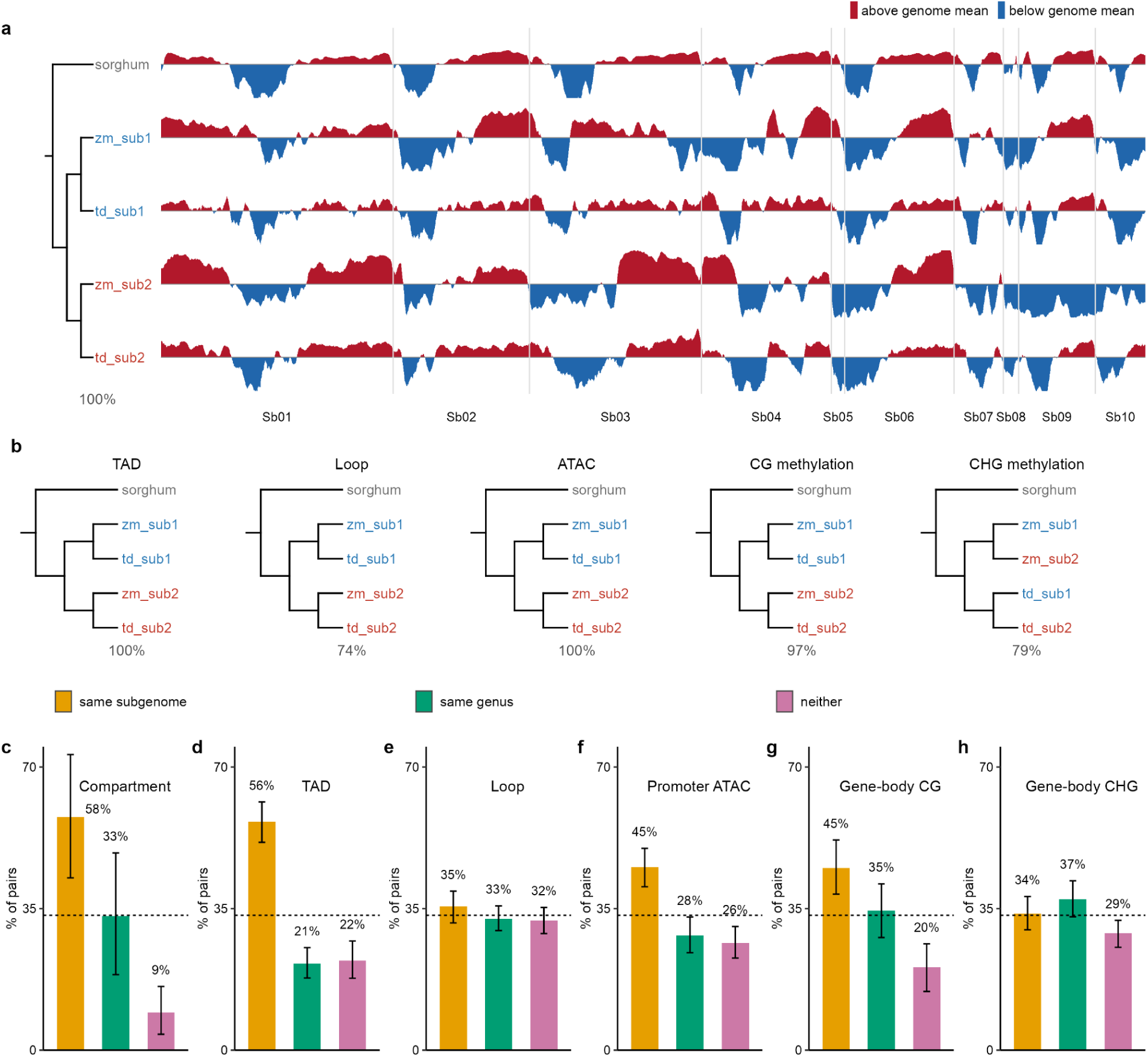
Compartments, TAD boundaries, promoter accessibility and gene-body CG methylation retain subgenome-specific patterns, whereas CHG methylation follows species. **a**, Compartment score (leading compartment eigenvector, 50 kb, MAPQ ≥ 30; Methods; red and blue, above and below the genome mean) in sorghum and the four subgenome copies (maize, zm_sub1 and zm_sub2; tripsacum, td_sub1 and td_sub2; blue and red labels, subgenomes 1 and 2) along the ten ancestral chromosomes (Sb01–Sb10) in ancestral gene order; values are z-scored within each genome and smoothed over 15 loci. Left, neighbor-joining tree (distance 1 − ρ; ρ, Spearman correlation of unsmoothed values across ancestral loci retained in all four copies with values in all five genomes; 2,908 for compartment); number below each tree, bootstrap support (%; 500 replicates over 5-Mb ancestral blocks) for the subgenome split or, for CHG methylation, the genus split. **b**, Neighbor-joining trees for the other five features, built as in a. **c–h**, Changes from the sorghum state. Each copy was scored as A or B (compartment) or as above or below the median (other features) and counted as changed if it differed from sorghum. At loci where exactly two of the four copies changed, the changed pair belonged to the same subgenome (orange), the same genus (green) or neither (pink); dashed line, chance expectation (one-third). Bars, percentage of changed pairs in each class: compartment (c), topologically associating domain (TAD) boundary density (d), loop focal enrichment (e), promoter accessibility by ATAC-seq (f), and gene-body CG (g) and CHG (h; H = A, C or T) methylation. Error bars, 95% CIs (1,000 bootstrap replicates over 5-Mb blocks); n = 483, 416, 1,006, 484, 171 and 491 loci (c–h); P (one-sided permutation test of subgenome labels within 5-Mb blocks) = 0.001, ≤ 0.0005, 0.14, ≤ 0.0005, ≤ 0.0005 and 0.073 (c–h).

### Compartment identity remains predictive after adjustment for other features

To test whether ancestral compartment identity predicts gene loss beyond other genomic and chromatin features, we fitted the logistic model logit P(L = 1) = β₀ + β_B_·B + Σ_k_ β_k_·x_k_, where L = 1 if a locus lost a copy, B = 1 for ancestral B-compartment loci (E1 < 0), and x_k_ are nine standardized sorghum features (repeat content, intact LTR retrotransposons, gene density, promoter accessibility, expression, gene-body methylation (gbM; standardized CG minus CHG methylation), and TAD and loop features). With all nine features in the model, ancestral B-compartment loci remained more likely to lose a copy than A-compartment loci (80.5% versus 73.5%; likelihood-ratio test, χ² = 42.5, P = 7 × 10⁻¹¹; Extended Data Fig. 4b). Compartment identity was nearly uncorrelated with ancestral expression and promoter accessibility (Spearman ρ = 0.04 and 0.01, respectively; all variance inflation factors < 1.7), and among loci with similar ancestral expression and promoter accessibility, ancestral B loci still lost a copy more often than ancestral A loci (difference, 7.3 percentage points; 95% CI, 4.3–10.3; Supplementary Table 5). Of the ten features (Extended Data Fig. 5a,b,e–l), model selection retained four: expression, gbM, compartment identity and promoter accessibility (Extended Data Fig. 4c; Methods); additional features—including nearby TE content—did not improve cross-validated prediction (Fig. 2d).

In the final model, ancestral B-compartment identity was the strongest risk factor (6.6 percentage points higher loss than A), followed by gbM (4.0 percentage points per s.d.), whereas ancestral expression was the strongest protective factor (10.0 percentage points lower per s.d.), followed by promoter accessibility (1.6 percentage points lower per s.d.; Fig. 2e). When all ten ancestral features were taken from *Setaria*, a consistent pattern was found for compartment identity, but the gbM association was not reproduced (Supplementary Fig. 8c–f). High ancestral expression was associated with lower loss in both compartments, but the association was weaker at ancestral B loci (compartment × expression interaction; likelihood-ratio test P = 0.014; 5-Mb block bootstrap P = 0.024; Fig. 2f; Supplementary Note 16). Among loci in the lowest 20% of ancestral expression, 86% of B loci and 84% of A loci lost a copy; among those in the highest 20%, 67% of B loci but only 55% of A loci did, so the gap between compartments widened (Supplementary Table 6).

We then asked whether this held before and after the maize–tripsacum split. Ancestral B-compartment loci lost a copy more often than A-compartment loci both before the maize–tripsacum split (67% versus 60%) and after the split in maize (38% versus 31%; both P ≤ 0.001, 5-Mb block bootstrap; Figs. 1f and 2g). Few losses occurred in tripsacum after the split (n = 197 of the 212 tripsacum-only losses in Fig. 1f, those with a sorghum T2T position), and the difference there was not significant (4.7% versus 3.6%; P = 0.19). When each factor of the final model was allowed a separate effect on each branch, compartment, gbM and expression showed similar associations before the split and in maize (Extended Data Fig. 4d). Thus, the association between ancestral compartment identity and gene loss persisted across successive stages of fractionation.

### Nearby silenced TEs also predict which copy is lost

Local TE abundance in sorghum added little to the prediction of copy loss in maize and tripsacum, and it was not retained by model selection (Fig. 2d; Extended Data Figs. 4c and 5h,i). Rapid TE turnover may limit its value as an ancestral proxy, however, because TE abundance near sorghum genes was only weakly correlated with TE abundances near retained gene copies in maize and tripsacum (Spearman ρ = 0.13–0.21; Supplementary Table 5). Local TE abundance was more strongly correlated between retained maize copies and their tripsacum counterparts (Spearman ρ = 0.36–0.42 within 2 kb), so as an alternative we used the two tripsacum copies to approximate the TE environments of the maize copies before loss.

The TE-silencing model makes a specific prediction about which homoeolog is lost—that is, the copy flanked by more silenced TEs is more likely to be lost. Silencing can be measured by features such as TE methylation, which is known to be associated with biased homoeolog expression^16,23,46^. We used bisulfite sequencing data from tripsacum to test this prediction at 1,150 of the 1,802 maize-only losses (Fig. 1f), those for which both tripsacum copies matched an annotated gene model and had methylation calls. We used high CHG methylation as a proxy for TE silencing, classifying TEs within 2 kb of each copy as highly CHG-methylated (≥ 0.5) or less methylated (< 0.5). We found that the maize copy was more likely to be lost when its tripsacum counterpart had more highly CHG-methylated TEs nearby (odds ratio, 1.34 per s.d. of the between-copy difference; 95% CI, 1.19–1.55; adjusted for between-copy differences in expression, compartment score and gene structure; Fig. 2h; Methods). In contrast, less methylated TEs showed no detectable association (odds ratio, 1.09; 95% CI, 0.95–1.31; Fig. 2h). Taken together, we have shown that the ancestral A/B compartment identity predicted gene loss across two successive stages of fractionation and that maize-specific loss is also influenced by the local abundance of nearby CHG-methylated TEs.

### Chromatin states are inherited with each subgenome

The long-lasting effect of ancestral B compartments on fractionation suggests that 3D genome organization has been largely conserved, even though the two subgenomes share one nucleus after WGD and are, by now, rediploidized. This raises the question of whether chromatin states are carried with the DNA of each subgenome (in *cis*) or reset by the shared nucleus (in *trans*). The two subgenomes originated from distinct progenitors^27,47^, which allows these alternatives to be distinguished. If chromatin states are determined primarily by *cis*-acting features, corresponding subgenomes should resemble each other across species (i.e., zm_sub1 with td_sub1 and zm_sub2 with td_sub2). If instead the shared nuclear environment dominates, the two subgenomes within each species should be more similar to each other. Across 2,954 of the 3,453 loci retained in all four copies (Fig. 1f) that passed anchor and Hi-C coverage filters (Methods; Supplementary Table 7), neighbor-joining trees built from the correlation of each feature across loci grouped the copies by subgenome for A/B compartment identity, TAD boundary density, promoter accessibility and gene-body CG methylation (bootstrap support 97–100%; Fig. 3a,b), but more weakly for loops (74–77%). By contrast, CHG methylation (79%; Fig. 3b; Extended Data Fig. 6; Supplementary Table 8) grouped by species, not by subgenome, reflecting shorter-term resetting of this feature after WGD. Rooting the trees on *Setaria* as a second outgroup also supported these groupings (Supplementary Fig. 9).

Because genome-wide similarity may largely reflect conserved ancestral states, we asked whether, at loci where two of the four copies differed from sorghum, the changed copies belonged to the same subgenome, the same genus or neither, with each pairing expected in one-third of cases by chance. Changes were shared by copies of the same subgenome in 58% of cases for compartment identity (n = 483 of the 2,908 loci with compartment values in all four copies), 56% for TAD boundaries, 45% for promoter accessibility and 45% for gene-body CG methylation (P = 0.001 for compartment identity and P ≤ 0.0005 for the others), but showed no significant subgenome bias for loops (35%; P = 0.14) or CHG methylation (34%, versus 37% within genus; P = 0.073; Fig. 3c–h). Because compartment state, TAD boundary density and promoter accessibility are only weakly intercorrelated (|ρ| ≤ 0.15 in every genome; Supplementary Note 16), the persistence of a subgenome signal across features of different scales is consistent with *cis* contributions to chromatin organization, rather than *trans* effects of the shared nuclear environment.

### Rearrangement and fractionation reshape the 3D genome

Although chromatin states are inherited with each subgenome, homoeologous copies often differ, raising the question of which *cis* features account for these differences. Because compartments in plants track position along the chromosome arm^12,48^, we first asked whether shifts in arm position explain differences in compartment identity between copies. In all three genomes, the proportion of 100-kb bins in the A compartment increased from nearly 0% near centromeres to 90–94% toward arm ends (Supplementary Fig. 10; Supplementary Table 9). Across 1,544 ancestral segments (intervals between adjacent loci retained in all four copies (Fig. 1f) that have compartment values in every copy and a rearrangement status for both anchors; Methods), differences in relative arm position (λ) and compartment identity were correlated both for segments moved to another chromosome (Spearman ρ = 0.60; 95% CI, 0.30–0.80) and for those that remained on their ancestral chromosome (ρ = 0.60; 95% CI, 0.47–0.70; both P ≤ 0.001; Fig. 4a,b). The association was evident before the maize–tripsacum split (ρ = 0.46) and on both descendant branches (maize, ρ = 0.60; tripsacum, ρ = 0.43; 1,696 segments with compartment values in both genera; Supplementary Table 10).

**Fig. 4.**
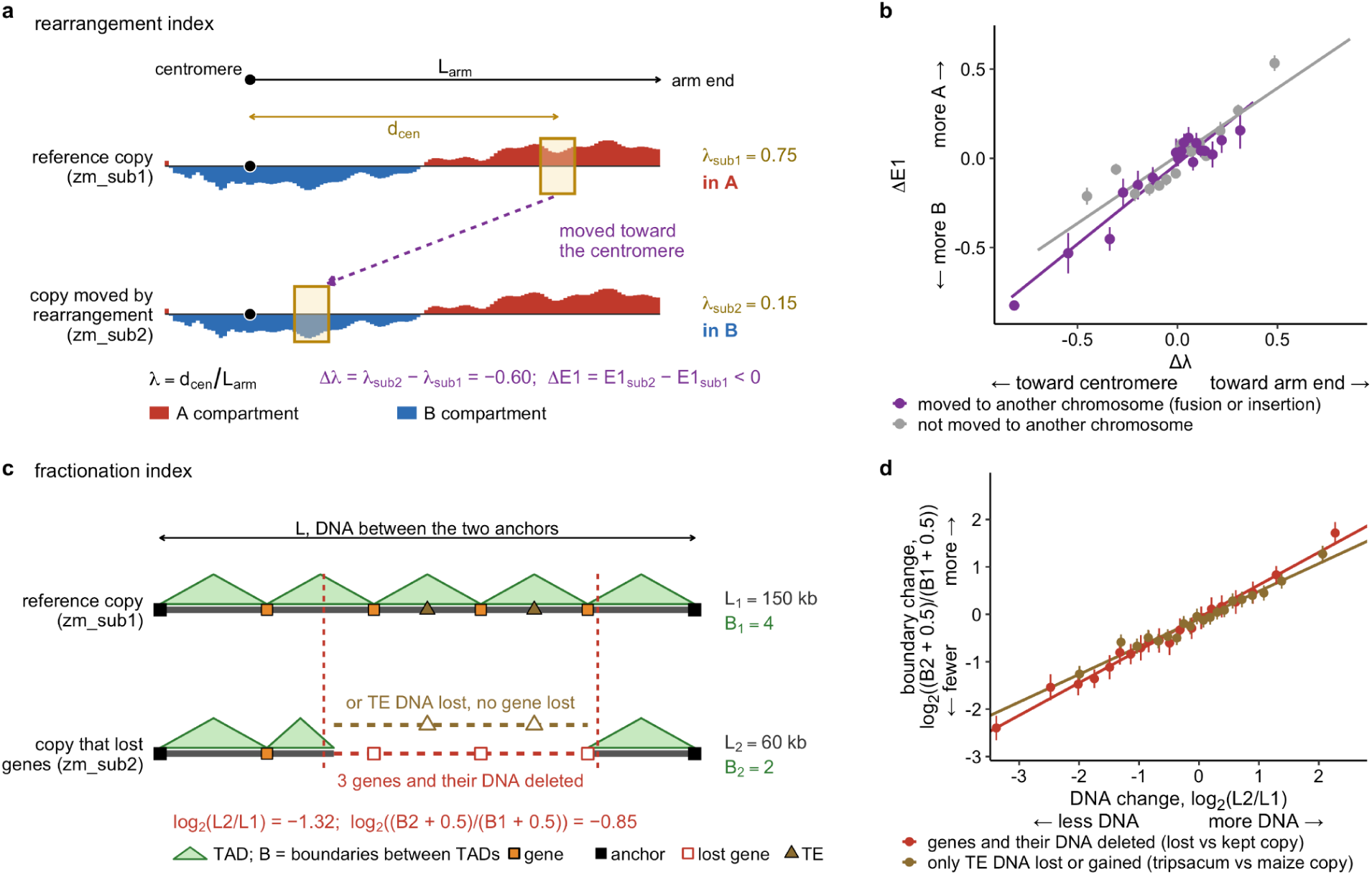
Compartment identity shifts with relative arm position after rearrangement, and TAD boundary number follows DNA length due to fractionation and TE changes. **a**, Schematic of the rearrangement index. Relative chromosome arm position (λ = d_cen_/L_arm_) ranges from 0 at the centromere (black dot) to 1 at the most distal syntenic gene. Tracks show compartment scores (E1; red, A compartment; blue, B compartment). The example illustrates a segment (yellow box) shifted from λ = 0.75 (A compartment) in zm_sub1 to λ = 0.15 (B compartment) in zm_sub2. **b**, Relationship between changes in relative arm position (Δλ = λ_sub2_ − λ_sub1_) and compartment score (ΔE1 = E1_sub2_ − E1_sub1_) for 1,544 segments, compared between subgenomes within species and pooled across evolutionary branches (601 moved and 2,487 not-moved segment–branch observations with Δλ ≠ 0). Purple, segments moved to another chromosome through fusion or insertion; gray, segments not moved to another chromosome. **c**, Schematic of the fractionation index. L denotes the interval length between two anchor genes (black squares), and B denotes the number of intervening TAD boundaries. In the example, deletion of three genes and their associated DNA (open red squares) shortens the interval from 150 to 60 kb and reduces the number of boundaries from four to two. Brown dashed line, equivalent DNA loss involving only transposable elements (TEs; triangles; open triangles indicate lost TEs). **d**, Relationship between changes in DNA length (log₂(L2/L1)) and TAD boundary number (log₂((B2 + 0.5)/(B1 + 0.5))) for intervals flanked by consecutive ancestral genes retained in both copies. Red, intervals with gene loss in only one copy, comparing the copy with gene loss (2) with the copy retaining the genes (1) within each species (maize, n = 580; tripsacum, n = 856). Brown, intervals in which only TE DNA was lost or gained (no gene loss), comparing the same subgenome between tripsacum (2) and maize (1) (n = 3,433). **b,d**, Points represent means of 20 equal-count bins; error bars, mean ± 1.96 s.e.m.; lines, least-squares fits; ρ, Spearman’s rank correlation coefficient (b, 0.60 for both moved and not-moved segments; d, 0.63 for intervals with gene loss and 0.44 for intervals with changes in TE DNA only). All P ≤ 0.001 (1,000 permutations within sorghum chromosomes).

**Fig. 5.**
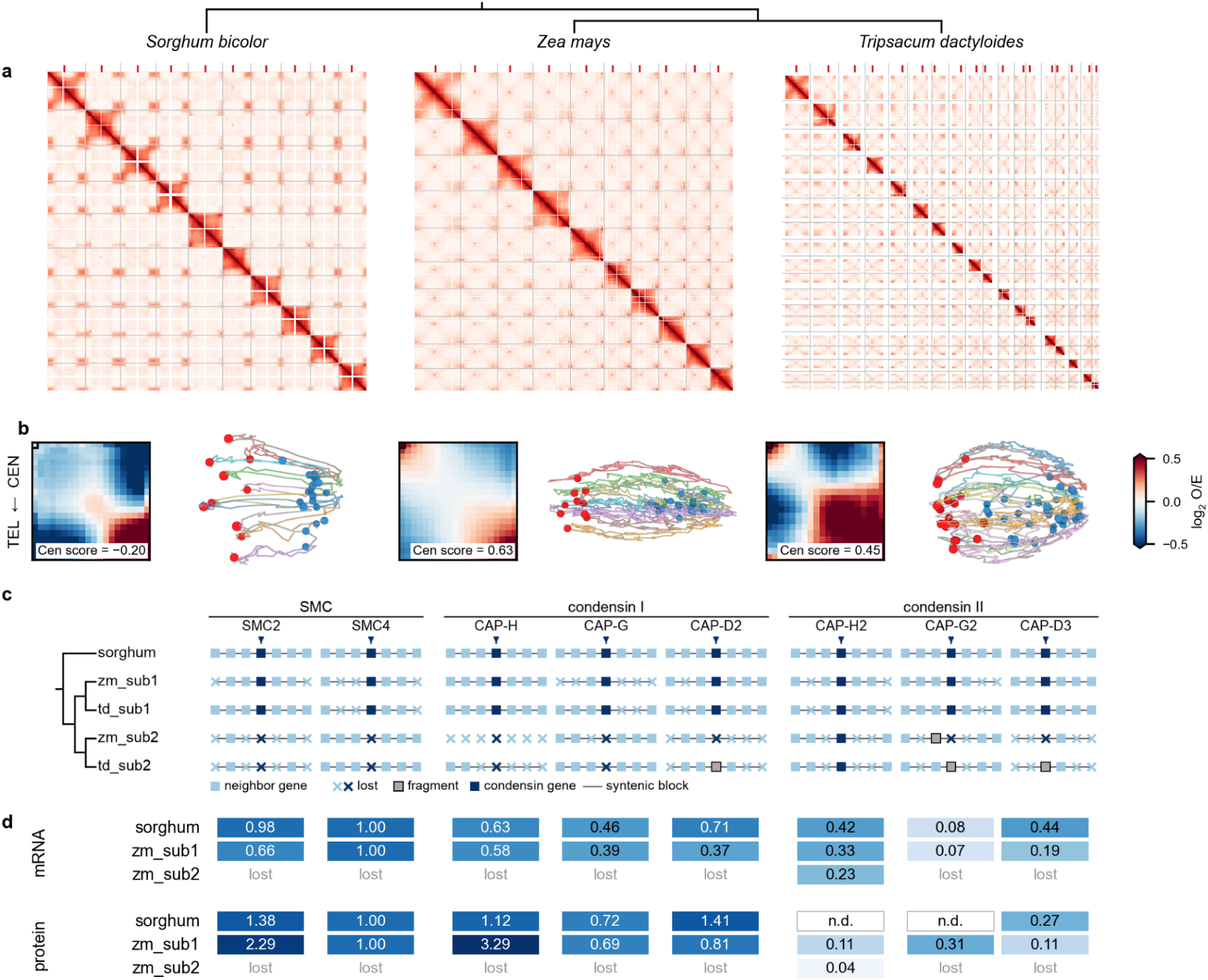
Centromere clustering is stronger in maize and tripsacum, which share a CAP-G2 and CAP-D3 dosage deficit. Top, phylogenetic relationships among the three species. **a**, Whole-genome Hi-C contact maps (1-Mb bins; log₁₀-transformed ICE-balanced contacts). Gray lines, chromosome boundaries; red ticks, centromeres. **b**, Interchromosomal contacts averaged by relative chromosome arm position (λ; latitude maps with 20 classes from the centromere (0) to the telomere (1); log₂-transformed observed/expected (O/E) contacts, capped at ±0.5; satellite-containing bins masked). Black square, centromere–centromere class. The Cen score is the log₂ ratio of centromere-proximal to mid-arm interchromosomal contacts, with higher values indicating stronger centromere clustering. Chromosome arm ends were defined by physical chromosome ends; using the outermost syntenic gene instead increases the tripsacum Cen score to 1.02 (Supplementary Table 12). Three-dimensional models of chromosome conformation were reconstructed by multidimensional scaling. Lines, chromosomes; red spheres, centromeres; blue spheres, chromosome ends. **c**, Syntenic context of the eight condensin subunit genes in sorghum and the two subgenomes of maize (zm_sub1 and zm_sub2) and tripsacum (td_sub1 and td_sub2), with three ancestral neighboring genes on either side in sorghum gene order. Dark blue boxes, condensin genes; light blue boxes, neighboring genes; crosses, lost genes; gray boxes, gene fragments; lines, syntenic blocks (crosses without connecting lines indicate the absence of a syntenic block in the corresponding subgenome). CAP-D3 in td_sub1 is full length in both Pete2 haplotypes, whereas td_sub2 retains only fragments of CAP-D2, CAP-G2 and CAP-D3 (the CAP-D3 fragment corresponds to residues 928–1284 of the 1,284-residue sorghum CAP-D3 protein). **d**, Transcript (top) and protein (bottom) abundance of each condensin subunit copy relative to SMC4 within the same sample (median across samples); color intensity indicates relative abundance. Transcript data are from seedlings (shoots and whole seedlings) of maize and sorghum; protein data are from nine proliferating maize tissues and sorghum seedlings. Tripsacum was excluded because available RNA-seq datasets represent different tissues or conditions (root tips, young inflorescences, tiller bases and cold-treated seedling leaves), relative transcript abundances vary several-fold among maize tissues (Supplementary Note 13), and proteomic data are unavailable. Lost, no retained copy; n.d., not detected.

At the scale of TADs, fractionation can remove genes together with surrounding DNA, so we asked whether intervals that lost more DNA also retained fewer TAD boundaries. We compared interval length and boundary number as log₂ ratios of the copy that lost genes to its homoeolog (Fig. 4c). Across 1,436 intervals between genes retained in both copies within one genus (580 in maize and 856 in tripsacum) in which genes were lost from only one copy, greater DNA loss was associated with fewer boundaries (Spearman ρ = 0.63; 95% CI, 0.59–0.67; P ≤ 0.001; Fig. 4d), with similar correlations before and after the split (1,048 segments of ≥ 50 kb between adjacent loci retained in all four copies, ρ = 0.54–0.76; Supplementary Table 11).

Intervals that differed in length through TE turnover alone showed a weaker but similarly directional association (ρ = 0.44; 95% CI, 0.40–0.47; P ≤ 0.001; Fig. 4d). Boundary number thus tracked the amount of DNA between conserved genes, and asymmetric fractionation accounted for an estimated 93–98% of the boundary deficit in subgenome 2. Both associations were unchanged when segments and intervals were restricted to those collinear in *Setaria* (arm position, ρ = 0.59–0.62; boundary number, ρ = 0.61 and 0.42; Supplementary Fig. 11).

### Centromere clustering accompanies a CAP-G2/CAP-D3 dosage deficit

At the highest hierarchical level of 3D folding, whole-genome contact maps showed that interchromosomal centromere–centromere contacts were more enriched in the two rediploidized species than in diploid sorghum (Fig. 5a). To isolate centromere-specific contacts, we averaged interchromosomal contacts by relative arm position (latitude maps) and scored clustering as the Cen score, which is the log₂ ratio of contacts between centromere-proximal regions of different chromosomes to contacts between mid-arm regions at the same relative position (0, no centromere-specific enrichment; higher values, tighter clustering). The Cen score was 0.63 in maize and 0.45 in tripsacum, against −0.20 in sorghum (Fig. 5b; an alternative z-score in Supplementary Table 12). We confirmed clustering in seven additional maize datasets, which, together with our leaf map, represent six tissues. Centromere clustering was, however, weak or absent in three sorghum and *Setaria* leaf datasets (Extended Data Fig. 7). In 3D chromosome models reconstructed from the Hi-C maps, centromeres were 21% and 18% closer together than mid-arm regions in maize and tripsacum, against 6% in sorghum (P ≤ 0.0005 for each genome; Supplementary Table 13). Centromere clustering therefore most likely arose after the WGD shared by maize and tripsacum.

Loss of condensin II subunits has been linked to Rabl-like configurations with clustered centromeres^9^. Because fractionation returns duplicated genes to a single copy, we predicted that some condensin II subunits had fallen below genome dosage (a dosage deficit) before maize and tripsacum split. Neither species had lost both copies of any condensin gene, but both had lost the subgenome 2 copy of every condensin gene except CAP-H2 (Fig. 5c). For the condensin II-specific subunits CAP-G2 and CAP-D3, shared deletion boundaries place this loss before maize and tripsacum diverged (Extended Data Fig. 8). Thus fractionation left CAP-G2 and CAP-D3 at a copy-number deficit in both species. In maize seedlings, the retained CAP-D3 copy was also expressed at a lower level relative to SMC4 than in sorghum (0.19 versus 0.44), whereas CAP-G2 was not (0.07 versus 0.08; Fig. 5d), consistent with the effect of dosage deficit.

### Centromere clustering is stronger in polyploid lineages with a CAP-G2/CAP-D3 dosage deficit

To test whether stronger centromere clustering consistently accompanies a CAP-G2/CAP-D3 dosage deficit, we compared intact gene copy numbers with genome copy numbers in 13 species, including recent polyploids and their diploid relatives that span grasses, Brassicales and *Xenopus* (Fig. 6a–d; Methods; Supplementary Table 14). Cen scores were calculated for species with scorable centromere crossings (Methods; Supplementary Figs. 12 and 13) and, because baseline clustering differed among lineages, compared with a corresponding sister lineage. The results across this limited number of examples support the hypothesis that gene dosage deficits are associated with increased Cen scores. Cen scores were higher, for example, in rediploidized maize and tripsacum than in sorghum (+0.83 and +0.65, respectively; Fig. 6a) and also in rediploidized *Brassica rapa* and *B. oleracea* than in *Isatis tinctoria* (+1.30 and +0.42; Fig. 6c). In all of these rediploidized species, duplicate copies of condensin II subunits were lost, resulting in a dosage deficit. The case of *Xenopus laevis* is especially interesting, because the presence of condensin II genes in this species has been used to argue that the association between centromere clustering and condensin II is not absolute^49^. However, that argument did not consider that there is a dosage deficit in *X. laevis* compared to *X. tropicalis* (Extended Data Fig. 9), along with a corresponding increase in Cen score (+0.95; Fig. 6d). Notably, for each independent event, the 95% CI of at least one species contrast excluded zero (Supplementary Table 15).

**Fig. 6.**
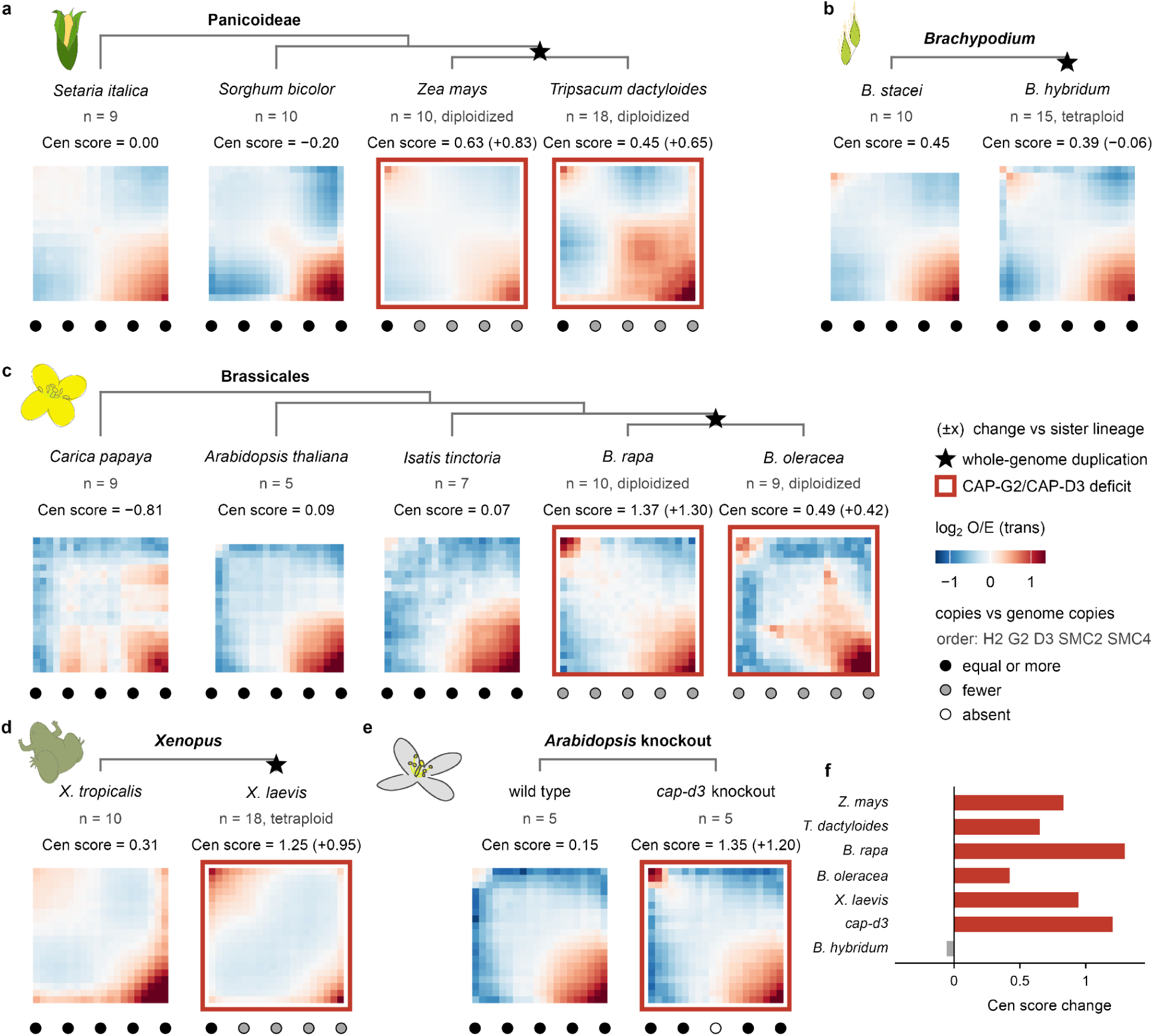
Centromere clustering is stronger in polyploid lineages with reduced CAP-G2 or CAP-D3 dosage relative to genome copy number. **a–e**, Interchromosomal latitude maps of 13 species across four taxonomic groups (Panicoideae (a), *Brachypodium* (b), Brassicales (c) and *Xenopus* (d)) and of wild-type and *cap-d3* knockout *A. thaliana* (e) (Supplementary Table 14). Both axes span 20 latitude classes from the centromere (top left) to the telomere (bottom right); colors indicate log₂-transformed observed/expected (O/E) interchromosomal contacts, capped at ±1.35. Chromosome arm ends and satellite masking were defined as in Fig. 5b, except in *Xenopus*, where only centromere-containing bins were excluded. Each map indicates the species, haploid chromosome number (n), Cen score (centromere-proximal relative to mid-arm contacts; values in parentheses indicate changes relative to the sister lineage or wild type) and, for polyploids, their status (diploidized or tetraploid). Symbols below each map indicate the number of intact copies of condensin II-specific subunits (CAP-H2, CAP-G2 and CAP-D3) and shared condensin core subunits (SMC2 and SMC4) relative to genome copy number, in that order. Black, equal to or greater than genome copy number; gray, fewer copies; open circles, no intact copies. Trees show phylogenetic relationships within each group; stars indicate whole-genome duplication (WGD) events (whole-genome triplication in *Brassica*). Red frames indicate lineages with a CAP-G2/CAP-D3 dosage deficit, defined as fewer intact copies of either subunit gene than genome copies. The tripsacum map was generated using the Pete2 v3 assembly. The wild-type and *cap-d3* knockout maps in e are from the same study^50^; the *A. thaliana* map in c was generated from the same wild-type dataset (ERR9661573) but processed separately using the cross-species pipeline (Methods). **f**, Changes in Cen score for each WGD lineage relative to its sister lineage and for the *cap-d3* knockout relative to wild type. Red, CAP-G2/CAP-D3 dosage deficit; gray, no deficit. 95% confidence intervals are given in Supplementary Table 15. Maps of species for which Cen scores could not be reliably estimated are shown in Supplementary Figs. 12 and 13.

Two additional examples merit attention. First, reanalysis of published *Arabidopsis* Hi-C data^50^ with the Cen score reproduced the increased centromere contacts reported in condensin II mutants^50,51^: the Cen score rose from 0.15 in wild type to 1.35 in the *cap-d3* mutant (difference, +1.20; 95% CI, −0.65 to 3.06, with only five chromosomes; Fig. 6e,f), whereas loss of the condensin I subunit CAP-D2 showed no corresponding increase (Cen score, −0.63; Supplementary Table 15). Second, the allotetraploid *Brachypodium hybridum* represents an interesting negative control. The allotetraploid has retained two intact copies of condensin II genes and therefore has no dosage deficit relative to diploid *B. stacei*. It also had no detectable Cen score increase relative to *B. stacei* (difference, −0.06; 95% CI, −0.61 to 0.49; Fig. 6b,f). Altogether, stronger centromere clustering accompanied a CAP-G2/CAP-D3 copy-number deficit in each of these examples.

## Discussion

The TE-silencing model attributes biased fractionation to the silencing of genes by nearby TEs^17,18,22,23^. However, studies of synthetic allopolyploids have not consistently found a direct relationship between TE content and subgenome dominance^52–54^. Here we have used sorghum as an ancestral reference to show that the ancestral A/B compartment state is strongly associated with the probability of gene loss due to fractionation (Fig. 2c). Ancestral compartment identity captures a broader chromatin context for fractionation both before the maize–tripsacum split and afterward in maize (Fig. 2g). This association persisted among loci with similar expression and promoter accessibility, suggesting that compartment status is not merely a proxy for expression and accessibility (Fig. 2e; Supplementary Table 5). Moreover, higher expression was less strongly associated with retention in ancestral B than in A (Fig. 2f), again suggesting that highly expressed genes can still differ in their likelihood of loss according to their historical chromatin context.

That is not to say that the TE-silencing model is incorrect. We have shown that CHG methylation, a prominent indicator of silencing status, was remodeled in *trans* after the WGD event (Fig. 3b,h). The rapid turnover of this silencing and the TEs themselves makes it difficult to assess TE effects over evolutionary timescales. Nonetheless, using two retained tripsacum copies as an inexact proxy for TE environment in maize homologous regions permitted us to test the TE-silencing model. The association of gene loss with highly CHG-methylated TEs in this comparison is consistent with the idea that the silencing state of nearby TEs matters for copy loss (Fig. 2h). In short, we propose two models that offer complementary explanations for biased fractionation: the TE-silencing model and the A/B compartment model. Historical compartment identity predicts whether a locus loses a duplicate copy, whereas nearby silenced TEs predict which copy is lost.

It remains debated whether 3D genome organization is conserved across species^7,11,13,55^. We have examined this issue by contrasting two species that share a WGD event 5–12 million years ago with an outgroup that lacks it. With sorghum as a reference for ancestral chromatin states, the shared allotetraploid origin of maize and tripsacum allowed us to compare distinct subgenomes that shared a nucleus with corresponding subgenomes that have evolved in separate nuclei since the split. We have found that compartment identity, TAD boundary density, promoter accessibility and gene-body CG methylation continued to be grouped by subgenome ancestry (Fig. 3a–d,f,g), despite the age of the allopolyploid event, implying ongoing conservation of these chromatin markers. By contrast, CHG methylation grouped by species, not subgenomes (Fig. 3b,h), consistent with *trans*-acting effects within a shared nucleus^56^. DNA methylation is known to be transferred between parental alleles in *trans*^56^.

The persistence of subgenome signatures suggests that broad properties of chromosome folding are retained over evolutionary time. However, fractionation illustrates how changing the DNA itself does alter 3D folding at lower hierarchical levels. For example, TAD boundary number tracked interval length where fractionation removed genes and also where TE turnover changed DNA content without gene loss (Fig. 4d). Because plant TAD-like boundaries often occur at transitions between genes and TE-rich chromatin^48,57–60^, deletion of local sequences may remove these transitions that help define boundaries. Compartment changes, in turn, tracked shifts in relative arm position due to rearrangement or other events (Fig. 4b). This contrast recalls Anfinsen’s principle, under which a protein’s amino acid sequence specifies its native fold under a given set of conditions^61^. In chromosomes, rediploidization, fusions and rearrangements change both the sequence available to fold and the conditions under which it folds. The ongoing processes that affect 3D structure make the extensive conservation of A/B compartments among our three species—even after WGD and rediploidization—all the more notable.

Fractionation may also reshape genome organization at higher scales, i.e., at the level of interactions among chromosomes. Our 3D analyses demonstrate that maize and tripsacum have enhanced centromere clustering relative to sorghum (Fig. 5a,b) and that condensin II subunits exhibit the hallmarks of fractionation (Fig. 5c). This association strengthens previous arguments that centromere clustering is associated with condensin II, because species that lack condensin II subunits, from yeast to *Drosophila* and mosquitoes, have extensive centromere clustering^9^. Moreover, knocking out CAP-H2 in human cells weakens chromosome territories and leads to centromere clusters^9^, just as centromere clustering is more pronounced in *Arabidopsis* condensin II mutants^50,51^. What differs between our results and previous studies is the suggestion that dosage is key. Maize and tripsacum retain at least one copy of every condensin II subunit, suggesting that they can make condensin II, but the loss of CAP-G2 and CAP-D3 leaves these two subunits below stoichiometric dosage. This connection between modified dosage and centromere clustering holds across the four independent polyploid lineages for which there were adequate data to test (three with a deficit and one without; Fig. 6). Interestingly, the losses of CAP-G2 and CAP-D3 occurred before maize and tripsacum diverged (Fig. 5c; Extended Data Fig. 8), so we postulate that this nuclear configuration arose after the WGD. It is an open question whether similar shifts in configuration are common after polyploid events; such shifts could help package chromosomes within a crowded nucleus after doubling. Altogether, our findings reflect reciprocal relationships among polyploidy, fractionation and 3D genome organization, because the latter is both a predictor and a product of fractionation and genome rearrangement.

## Methods

### Genome assemblies and comparative datasets

We compared *Zea mays* B73 RefGen_v5^33^, *Sorghum bicolor* BTx623 T2T^34^ and a new haplotype-resolved, chromosome-scale assembly of *Tripsacum dactyloides* accession Pete2 (Pete2 v3; haplotype 1, hap1, as reference). Gene models were Zm00001eb.1 (maize), BTx623 v5.1 (sorghum; Sobic.*.v5.1; Joint Genome Institute genebuild 2022-06) and Liftoff^62^ transfers (tripsacum). *Setaria italica*^63^ (Yugu1), with leaf mesophyll in situ Hi-C (Dong et al.^64^), was a second diploid outgroup. Accessions, tissues and uses of all public and new datasets are listed in Supplementary Table 16. *Zea* and published tripsacum assemblies (Td-FL, Td-KS) came from PanAnd^29^ (Pan-Andropogoneae genomes; MaizeGDB^65^, https://download.maizegdb.org). Because sorghum did not undergo the WGD shared by maize and tripsacum, we used its coordinates (Sb01–Sb10) as the ancestral reference. In addition, *Setaria italica*^63^ was included as an additional outgroup to assess the robustness of our inferences (see Supplementary Notes). Gene presence was called on sorghum v5 coordinates; sorghum 3D and epigenomic features were taken at each gene’s TSS in the T2T assembly, matched by gene identifier, and T2T intervals were converted to v5 (median offset of the five nearest shared genes) only when projected through v5-based alignments.

### Assembly of the tripsacum genome

Oxford Nanopore Technologies (ONT) reads ≥ 30 kb basecalled in duplex mode (LSK114, Q10; ∼5% duplex pairs) were assembled with hifiasm^66^ 0.25.0 and phased with 20% of the Pete2 Hi-C reads (--h1/--h2). Hi-C reads were mapped with chromap^67^ 0.3.2 and each haplotype scaffolded with YaHS^68^ 1.2.2. YaHS broke contigs at terminal satellite arrays, so chromosomes were rebuilt from whole hifiasm contigs with 100-bp gaps at within-chromosome joins (two in hap1, three in hap2). Contact maps were manually inspected in Juicebox^69^ 2.15 (.hic files from juicer_tools^70^ 1.22.01). Chromosomes were named and oriented to match the published Td-KS assembly^29^ by aligning 1-Mb chunks to Td-KS with minimap2^71^ (asm20). Contig N50, telomeres and completeness (compleasm^72^ 0.2.7) were assessed as described in Supplementary Note 1, and genome size estimated from ONT read depth was compared with flow cytometry^35^.

ONT 21-mers (the assembly reads) and, as an independent check, Hi-C 21-mers were counted with meryl 1.4.2 and analyzed with GenomeScope2^73^ 2.1.0 and Merqury^74^ 1.4.1; the Hi-C k-mer quality value (QV 50.6) is independent of the assembly reads (Supplementary Table 1d). Haplotype collinearity was assessed by aligning hap1 to hap2 with minimap2 2.31-r1302 (Supplementary Fig. 2a). For dot plots against Td-FL and Td-KS, sorghum coding sequences were aligned with minimap2, retaining genes with one primary hit (mapping quality (MAPQ) ≥ 20, ≥ 50% aligned) in both assemblies (Supplementary Fig. 3).

### Repeat and gene annotation

Repeats were annotated with RepeatMasker 4.1.0 (rmblast; https://www.repeatmasker.org/) using the Td-FL transposable element (TE) library built with the Extensive de novo TE Annotator (EDTA)^29,75^. One family, TE_00018388 (3.3-kb consensus, labeled DNA/DTM), formed long tandem arrays covering 0.95 Gb of hap1. Eight array windows and two gene-rich controls were searched with blastn^76^ (-task blastn, E ≤ 10⁻⁵) against *T. dactyloides* 180-bp knob clones^37^ (GenBank M32535–M32538) and maize knob180 clones (M32528–M32532); the family was classified as knob180 satellite and excluded from gene-level TE features. Sat171 was identified in gaps between knob180 sub-arrays as library family TE_00011311 (labeled DNA/DTH), whose hits fell on one ∼170-bp segment of its consensus and were spaced 171 bp apart; the family was therefore classified as a tandem satellite (Supplementary Note 2). Gene models from a Liftoff merge of the Td-FL and Td-KS annotations were transferred to hap1 and hap2 with Liftoff 1.6.3 (-polish), retaining identifiers, and used throughout (Supplementary Note 3).

### Subgenome assignment

Following Schnable et al.^17^, for each ancestral (sorghum) chromosome, the lineage retaining more ancestral genes was designated subgenome 1 (zm_sub1, td_sub1) and the other subgenome 2 (zm_sub2, td_sub2), independently in each species. Maize subgenomes of Schnable et al.^17^ were mapped to RefGen_v5 models through the MaizeGDB^65^ v3-to-v5 gene correspondence. All analyses used the AnchorWave^39^ assignment (Supplementary Table 2a; 37 segments, 20 in zm_sub1 and 17 in zm_sub2), which agreed with the gene-level classification of Zhang et al.^40^ (converted through the MaizeGDB v4-to-v5 correspondence) for 99.7% of comparable genes (23,457 of 23,522). Junctions were boundaries between adjacent segments of different ancestral origin (Supplementary Note 4).

Sorghum was aligned to tripsacum hap1 and hap2 with AnchorWave 1.2.6 proali (-R 2 -Q 1). Independently of maize, tripsacum synteny blocks (chr2, chr4, chr5 and chr10 each carry two ancestral chromosomes) with ≥ 20 sorghum gene anchors were split into two lineages per ancestral chromosome by two-coloring of their overlaps in sorghum coordinates (Supplementary Table 3; Supplementary Note 4). Disconnected components were phased by gene-weighted same-chromosome agreement. Of the 13,208 sorghum genes anchored in both species, 8,438 were retained in only one subgenome in each species and were used to match subgenomes; 99.0% of these were retained in corresponding subgenomes (6,078 in subgenome 1 of both species, 2,273 in subgenome 2 of both species and 87 in non-corresponding subgenomes).

### Gene-loss calls and branch assignment

Each single-copy sorghum gene was mapped to up to two collinear positions per species with AnchorWave (proali -R 2 -Q 1; sorghum v5 reference), and gene sets were classified by retained copy numbers (sorghum:maize:tripsacum copy numbers, e.g., 1s:2m:2t; Supplementary Table 4). A copy was retained if the sorghum gene had an anchor on a chromosome assigned to that subgenome for its ancestral chromosome. A tripsacum copy was lost only if absent from both haplotypes; sets whose hap2 copy lay only on an unplaced scaffold were excluded (Supplementary Note 5).

Losses were assigned to branches by parsimony. Specifically, loss of a homoeolog from the same subgenome in both species was assigned to the pre-split branch, whereas loss in only one species was assigned to the corresponding post-split branch. We excluded 1s:1m:1t sets in which the two species retained different homoeologs. A constant fractionation rate was tested with two-sided binomial tests against losses proportional to the periods from the whole-genome duplication (WGD; ∼5 million years ago, Ma) to the maize–tripsacum split (∼1 Ma) and from the split to the present (the WGD date has a lower bound of 4.8 Ma; Swigoňová et al.^27^); the expected post-split share was 0.2.

### Dating of chromosome fusions

Fusions were placed on branches by parsimony from their distribution among tripsacum and seven *Zea* taxa (Supplementary Table 16; PanAnd^29^ assemblies aligned to sorghum with AnchorWave), with sorghum and *Setaria* as outgroups. A constant fusion rate was tested with an exact multinomial test over three periods (boundaries at 5, 1 and 0.1 Ma: WGD, maize–tripsacum split, onset of diversification within *Zea*), repeated across the published date range of each boundary.

### Hi-C data processing

Hi-C libraries (two per species; Arima four-enzyme kit; Illumina NovaSeq X, paired-end) were processed with one fragment-aware pipeline: bwa-mem2^77^ 2.2.1 (mem -5SP) and pairtools^78^ 1.1.3 parse2 (--min-mapq 1 --max-inter-align-gap 30), sort, merge and dedup. Unique–unique (UU), unique–rescued (UR) and rescued–unique (RU) pairs on assembled chromosomes were assigned to restriction fragments (pairtools restrict), binned with cooler^79^ 0.9.3 at MAPQ ≥ 1 and ≥ 30 and balanced by iterative correction and eigenvector decomposition (ICE^80^). Public *Setaria* Hi-C was processed with the same pipeline (DpnII fragments; Supplementary Note 6). In Pete2 hap1, 99.6% of 100-kb bins with ≥50% knob180 satellite DNA lacked balancing weights. We excluded bins without balancing weights from eigenvector calculation and loops with either anchor within 500 kb of a knob180 array. Physical distances, including chromosome arm lengths, were calculated with the arrays retained.

### Relative arm position

Relative arm position was λ = |x − c|/L_arm_, where x is the midpoint of the bin, gene or segment, c the centromere and L_arm_ the gene-space arm length (centromere to outermost syntenic gene, excluding terminal knob arrays); bins with λ > 1 were excluded. Centromeres were the CentC density peak in maize and tripsacum, the centromeric satellite arrays in sorghum and, in *Setaria*, the 155-bp satellite peak within each chromosome’s gene-poorest decile (or the center of the gene-poorest 2-Mb window on Chr2 and Chr4). λ was also computed from physical arm length.

### A/B compartments and Hi-C reproducibility

The first eigenvector (E1) was computed per chromosome with cooltools^81^ 0.7.1 (eigs_cis) from ICE-balanced 100-kb MAPQ ≥ 1 matrices and oriented so that gene-rich bins were positive (compartment A). An arm was masked if, at both MAPQ ≥ 1 and ≥ 30, none of E1–E3 computed per arm reached |Spearman ρ| ≥ 0.3 with gene density; this threshold was set after inspection, and analyses were repeated without the mask and with 0.4 (Supplementary Table 17). Three tripsacum arms (chr13p, chr8q and the nucleolus organizer region arm chr18p; 130.5 Mb) and no maize or sorghum arms were masked.

Within-read contacts recorded by parse2 were retained because, at matched depth, they agreed with between-read contacts (Supplementary Fig. 7a,b; Supplementary Note 6). The sorghum and maize reads were also processed with juicer.sh (Juicer^70^ 2.0, CPU; BWA^82^ 0.7.19-r1273; Juicer Tools 1.22.01; MAPQ ≥ 30) and analyzed identically. Maize compartments were compared with an independent B73 Hi-C dataset (replicate 1)^44^, cis-ICE balanced at 100 kb on AGPv4 and lifted to B73 v5 with pyliftover 0.4.1 (https://github.com/konstantint/pyliftover).

### TAD boundaries and chromatin loops

Topologically associating domain (TAD) boundaries were called on ICE-balanced MAPQ ≥ 30 matrices at 25, 40, 50 and 100 kb (insulation score also at 10 kb) with insulation score^83^ (cooltools 0.7.1), hicFindTADs^84^ (HiCExplorer 3.7.6) and TopDom (in-house Python re-implementation of Shin et al.^85^), with parameters and consensus calls as in Supplementary Note 7. Unless stated otherwise, insulation-score boundaries were used (50-kb bins and a 500-kb window for the locus-level TAD feature in Fig. 3; 10-kb bins and a 100-kb window for segments and intervals in Fig. 4). For the gene-loss predictors in Fig. 2, sorghum TADs were intervals between adjacent 10-kb boundaries whose log₂ ratio of mean observed/expected (O/E) contacts inside versus between the interval and equal-length flanks exceeded the 95th percentile of length-matched random intervals. Robustness was assessed with the three-method sets; TADs drawn in Fig. 2b are defined in Supplementary Note 7.

To retain homoeologous contacts, loops of 20 kb–2 Mb were called on MAPQ ≥ 1 matrices with chromosight^86^ 1.6.3 (5–100 kb), hicDetectLoops^87^ (HiCExplorer 3.7.5) and Mustache^88^ 1.3.3 (Supplementary Note 7). Unless stated otherwise, chromosight loops of 20–100 kb were analyzed. Loops were evaluated by aggregate peak analysis (APA)^8^ of loops of 60 kb–2 Mb, with loops shifted by 500 kb as control (Supplementary Note 7).

### ATAC-seq and whole-genome bisulfite sequencing

Libraries for the assay for transposase-accessible chromatin with sequencing (ATAC-seq; two replicates each for sorghum and maize; three Pete2 libraries) and whole-genome bisulfite sequencing (WGBS; one per species) were made from the youngest fully expanded leaves (maize, 10 d; sorghum, 15 d; tripsacum, 21 d; three plants pooled per replicate), with a Tn5-tagmented naked-DNA control per species, and sequenced on a NextSeq 500 (75-bp paired-end reads; maize and sorghum ATAC-seq) or HiSeq 4000 (150-bp paired-end reads). ATAC-seq reads were trimmed with fastp^89^ 1.4.0, depleted of organellar reads, aligned with bwa-mem2 2.2.1 (maize, sorghum) or bwa mem 0.7.19-r1273 (tripsacum), deduplicated with samtools^90^ 1.24, filtered (proper pairs, MAPQ ≥ 30) and Tn5-shifted with deepTools^91^ 3.5.6. Peaks were called against naked DNA with MACS2^92^ 2.2.9.1 (maize, sorghum) or MACS3 3.0.4 (tripsacum) (q < 0.01).

Consensus peaks were those detected in both replicates (sorghum, maize) or at least two of three (tripsacum). Quality metrics are given in Supplementary Note 8. Promoter accessibility was calculated as log₂[(mean replicate CPM + 0.1)/(naked-DNA CPM + 0.1)] of Tn5 insertions from −1,000 to +500 bp around the transcription start site (TSS) (CPM, counts per million).

### DNA methylation

WGBS reads were aligned with bwa-meth^93^ 0.2.10, deduplicated with samtools markdup and called with MethylDackel 0.6.1 (https://github.com/dpryan79/MethylDackel). Gene-body CG and CHG (H = A, C or T) methylation was calculated as methylated/(methylated + unmethylated) calls summed over all cytosines of that context from gene start to end (missing if < 10 calls). Bisulfite conversion was estimated from chloroplast CHH sites and, conservatively, from median gene-body CHH methylation. Maize gene-body methylation was compared with an independent B73 leaf methylome^45^ over genes with ≥ 20 calls.

### Ancestral features and gene loss

Each ancestral locus (a sorghum gene with collinear copies in both polyploids, a T2T TSS position, an E1 value at its TSS bin and values for all covariates, and without opposite losses; Supplementary Table 4) was scored as having lost a copy if any homoeolog was absent in maize or tripsacum. All predictors were measured in sorghum: compartment (E1 of the TSS bin); TAD membership and distance to the nearest boundary (validated 10-kb domains; see TAD boundaries); a 20–100-kb loop anchor within 10 kb (≥ 2 of 3 callers); repeat content within 10 kb (fraction of 100-bp probes whose 21-mer occurs ≥ 5 times genome-wide); intact long terminal repeat (LTR) retrotransposons within 50 kb (EDTA); other genes within 50 kb; promoter accessibility; expression (median log₂(TPM + 0.1) over 11 tissues; TPM, transcripts per million^94^), a proxy for ancestral expression; and gene-body methylation (gbM; see below). Compartment was coded as B = 1 (E1 < 0) or 0 (A); other predictors were z-standardized. Loss was modeled on E1 by logistic regression, and the B–A difference in loss was averaged across fifths of repeat content and, separately, across the 25 groups formed by crossing fifths of expression with fifths of promoter accessibility (Extended Data Fig. 4a; Supplementary Table 5). Feature groups were then added one at a time, followed by all ten features (12,357 loci with every feature and a *Setaria* ortholog; 13,483 without the *Setaria* requirement). Percentages of A and B loci lost were predicted with B set to 0 or 1 for every locus, and terms were tested by likelihood-ratio tests (one degree of freedom, d.f.). A compartment × expression interaction was added to the final model (compartment, expression, gbM, promoter accessibility) and tested by a likelihood-ratio test and 1,000 bootstrap resamples of 5-Mb sorghum blocks (Supplementary Table 6; Supplementary Note 16).

### *Setaria* as an additional outgroup for robustness analysis

To test whether results depended on sorghum as the ancestral state, analyses of Figs. 1f,g, 2c–g, 3 and 4b,d were repeated with *Setaria* as the outgroup (Supplementary Figs. 6, 8, 9 and 11; Supplementary Table 18). In the two-outgroup analysis, *Setaria* E1 (100 kb, MAPQ ≥ 30) was taken at the bin of the collinear *Setaria* ortholog, and loci were retained if its sign matched that of sorghum E1. *Setaria* orthologs and *Setaria* features were defined as in Supplementary Note 11.

### Methylated TEs and the choice of lost copy

To test which copy was lost, we used the 1,150 genes that lost one copy in maize after the split and kept both copies in tripsacum (of the 1,802 maize-only losses, those for which both tripsacum orthologs matched an annotated gene model and had methylation calls); the two tripsacum orthologs (Pete2 v3 hap1) stood in for the two maize copies before loss. TEs within 2 kb of each ortholog’s TSS were taken from the RepeatMasker annotation (knob180 family removed), and the CHG methylation of each TE was computed from the WGBS calls on the same assembly (TEs with ≥ 10 informative CHG sites; silenced, CHG ≥ 0.5). Whether the subgenome 2 copy was lost was modeled by logistic regression on the differences between the orthologs (subgenome 2 minus subgenome 1, in s.d. units) in silenced and unsilenced TE bp, expression (mean log₂ CPM over 16 public tripsacum leaf RNA-seq runs; Supplementary Table 16), compartment score, gene density (within 50 and 500 kb), distance to the neighboring genes, relative arm position and gene length. CIs are from 1,000 bootstrap resamples of 5-Mb ancestral blocks.

### Branch-specific loss models and the gbM score

Losses on the three branches were modeled as discrete-time events among loci with both copies at the start of each branch (binomial, complementary log-log link). A feature was retained if removing it from the ten-feature model raised the Bayesian information criterion (BIC) and BIC-based stepwise selection retained it in ≥ 80% of 200 bootstrap replicates; branch-specific effects were decided by BIC. Prediction was assessed by tenfold cross-validation with 5-Mb blocks kept within folds; features were added in the order chosen by forward selection on BIC, and the gain was the percentage reduction in out-of-fold binomial deviance relative to a model with branch only.

The gbM score was calculated as standardized CG minus standardized CHG methylation, following the definition of gbM^95,96^ as CG methylation without CHG methylation, and was compared by BIC with models containing both levels separately or their sum (Extended Data Fig. 5c,d). Factor effects were estimated by shifting each locus ±0.5 standard deviation (s.d.) around its own value, and single-feature effects as accumulated local effects^97^ of a generalized additive model within observed combinations of correlated features.

### Comparison of chromatin features among subgenome copies

Chromatin features were compared at 2,954 ancestral loci retained in all four copies (2,908 with all four compartment values after the arm mask; Supplementary Note 9). Loci required an anchor on each assigned chromosome, a sorghum compartment score at the locus (50-kb bin), finite compartment, insulation and contact values at the locus bin in all four copies (MAPQ ≥ 30), balancing weights for ≥ 90% of the 21 surrounding 100-kb bins and a 50-kb compartment score in every copy; sorghum positions were converted to T2T coordinates before all sorghum Hi-C lookups (Supplementary Table 7).

Six features were scored per copy: (1) compartment, the cooltools eigenvector at 50 kb (MAPQ ≥ 30) chosen among E1–E3 per chromosome by correlation with gene density and oriented so that gene-dense bins are positive, averaged over the copy’s 100-kb bin (sorghum, the gene’s 50-kb bin), used as a continuous value for trees and with B as values < 0 for state changes; (2) TAD boundary density, the log boundary count in the locus interval with log interval length regressed out; (3) loop focal enrichment on 25-kb MAPQ ≥ 1 maps, the mean O/E of the central 3 × 3 pixels over the surrounding ring of a 7 × 7 window, maximized over partner bins 40 kb–2 Mb away (≥ 20 valid pixels), as residuals of a rank regression on valid-pixel number, eigenvector and 25-kb insulation score; (4) promoter accessibility; and (5, 6) gene-body CG and CHG methylation. Features other than compartment were dichotomized at the median across these loci.

### Grouping of changes and feature trees

At loci where exactly two of the four copies differed from sorghum, the changed pair was classified as same subgenome in both species, same genus or neither (random expectation one-third each), with confidence intervals (CIs) from 1,000 bootstrap replicates over 5-Mb ancestral blocks. The same-subgenome and neither classes were compared by 2,000 permutations swapping maize subgenome labels in a random half of 5-Mb blocks (one-sided; smallest attainable P ≈ 0.0005).

For chromosome tracks, per-locus z-scores were averaged over 15 consecutive loci. Neighbor-joining trees of the five genomes (Saitou–Nei^98^; R package tree3d), rooted with sorghum, were built from unsmoothed per-locus values with 1 − Spearman ρ as distance; support was the percentage of 500 bootstrap replicates over 5-Mb ancestral blocks recovering the same split of the four copies.

### Segments and rearrangement index

Segments lay between consecutive sorghum genes retained in all four copies, with at least one ancestral gene between the anchors, a sorghum span ≤ 2 Mb and both anchors on the same chromosome within 3 Mb in every copy (1,715 segments; 1,048 spanning ≥ 50 kb, analyzed for TADs; 1,554 with a rearrangement status for both anchors, 1,544 of them with E1 in both genera). Because both copies of a species share one Hi-C map, indices and 3D features were within-species differences (subgenome 2 − subgenome 1).

λ of each copy was computed at the midpoint between the anchor TSSs; the rearrangement index was Δλ = λ_sub2_ − λ_sub1_, and ΔE1 = E1_sub2_ – E1_sub1_ used the mean 100-kb E1 over the segment. A segment was moved on a branch when both anchors of a copy lay on a chromosome whose centromere region derives from a different sorghum chromosome, excluding the shared Sb01–Sb10 translocation. Five arm-end definitions were compared (Supplementary Note 10; Supplementary Tables 9 and 10).

### Fractionation index

DNA length L was the distance between the anchor TSSs in each copy, and ΔL = log₂(Lsub2/Lsub1). The fractionation index F of a segment was the excess of ancestral genes lost from subgenome 2 over subgenome 1, divided by the number of ancestral genes in the segment, computed separately for losses before the split and after it in each genus. With B the number of TAD boundaries between the anchors, Δlog₂ B = log₂((Bsub2 + 0.5)/(Bsub1 + 0.5)). Segment-level tests of ΔL against Δlog₂ B, including the prespecified test, are in Supplementary Table 11. The share of the subgenome 2 boundary deficit attributable to fractionation was the summed Bsub2 − Bsub1 over segments where subgenome 2 had lost more genes than subgenome 1, divided by the sum over all segments ≥ 50 kb.

### Interval analyses and branch partitioning

Interval analyses used intervals of 50 kb–3 Mb in both compared copies, bounded by consecutive ancestral genes positioned in both. Fractionation intervals compared subgenomes within a species and contained genes lost from one copy only (DNA change, log₂(Llost/Lkept); boundary change, log₂((Blost + 0.5)/(Bkept + 0.5))). TE-only intervals compared the same subgenome between maize and tripsacum and contained no lost gene.

Differences in compartment and arm position (ΔE1, Δλ; Supplementary Table 10) were partitioned among branches by parsimony: when maize and tripsacum differences had the same sign, the smaller absolute value (sign kept) was assigned to the shared branch and the remainder to each genus; otherwise the shared part was zero. For boundary change (Supplementary Table 11), the part before the split was the mean of the maize and tripsacum differences and the part after it was the maize minus tripsacum difference. Associations were measured with Spearman’s ρ, with nulls from permuting the index among segments within sorghum chromosomes (200 permutations for ΔL, 1,000 for Δλ; Supplementary Tables 10 and 11) and CIs from 500 bootstrap replicates over 5-Mb blocks. For pooled associations (one value per segment and branch with Δλ ≠ 0, or per interval), P values came from 1,000 permutations of whole segments or intervals within sorghum chromosomes and 95% CIs from 1,000 bootstrap replicates over 5-Mb sorghum blocks.

### Interchromosomal latitude maps and Cen score

Interchromosomal (*trans*) contacts were summarized as latitude maps: each arm was divided into 20 classes from centromere (0) to telomere (1), and log₂ O/E *trans* contacts (250-kb bins) were averaged across chromosome pairs. Except in *Xenopus*, matrices were MAPQ ≥ 30, satellites were masked with Tandem Repeats Finder^99^ (TRF) 4.09 (tripsacum) or 4.10.0 (other species; arrays ≥ 1 kb, period ≥ 100 bp) and 250-kb bins > 5% satellite were excluded; the centromere bin was always excluded. Arm ends were physical chromosome ends (alternatives in Supplementary Table 12). The hub statistic was the mean contact between centromere-proximal classes (first unmasked class) divided by the mean diagonal contact of mid-arm classes (latitude 0.3–0.7); the centromere-clustering score (Cen score) was its log₂ (0, no centromere-specific enrichment); an alternative z-score, zCEN, is defined in Supplementary Note 12. Public Hi-C runs for tissue and outgroup comparisons were processed as in Supplementary Note 12.

### Three-dimensional chromosome models

Models were fitted with HLM-Genome^100^ (commit 2683c9a; PHi-C2 core, α = 1 × 10⁻⁵) to genome-wide 1-Mb ICE-balanced matrices (MAPQ ≥ 30) merged into 2-Mb beads. The tripsacum model was fitted on CPU with a NumPy^101^ port of the GPU code, validated on *Setaria* (identical results). Beads with > 50% zero off-diagonal contacts were removed before fitting (a filter set after inspecting the unfiltered fit; 265 of 1,630 tripsacum beads, mostly unmappable knob180, and none in other species).

Centromere clustering in each model was the centromere core ratio: the median interchromosomal distance among beads within ±1 Mb of centromeres divided by that among mid-arm beads (≥ 10 Mb from centromere and chromosome end), tested one-sided against 2,000 random draws of one position per chromosome. Display models came from multidimensional scaling of interchromosomal contacts between 2-Mb beads (target distance (trans O/E)^(−1/1.5); weighted stress minimized with SciPy^102^ L-BFGS-B from ten random starts; medoid shown).

### Condensin gene copies

The eight condensin subunit genes (SMC2, SMC4, CAP-H, CAP-G, CAP-D2, CAP-H2, CAP-G2 and CAP-D3) were traced in *Setaria*, sorghum and both subgenomes of maize and tripsacum by subgenome-resolved synteny, using the 25 nearest ancestral neighbors on each side of each locus in sorghum gene order; presence, remnant and loss calls are defined in Supplementary Note 13.

In other lineages, copies were traced in synteny windows of ±20 rice genes (*Brachypodium*), ±30 *Arabidopsis* genes (Brassicaceae) or ±10 genes of the unduplicated sister (*Xenopus*), without an identity filter. Sorghum has a second annotated CAP-H2 gene (SORBI_3001G252200, chromosome 1) that arose by recent duplication in the sorghum lineage after its divergence from the Tripsacinae. The two sorghum copies are each other’s closest homologs (d_S_ = 0.086), and the chromosome 1 copy has no ortholog in maize, tripsacum or *Setaria*. We therefore show one ancestral CAP-H2 copy for sorghum in Fig. 5c; the duplicate does not affect the CAP-G2/CAP-D3 deficit (Fig. 6).

### Condensin expression and protein abundance

Transcript abundance was taken from the EBI Expression Atlas for sorghum and maize seedlings (shoot and whole seedling). Protein abundance was taken from nine dividing maize tissues (dNSAF)^103^ and 29 sorghum seedling proteomes (MaxLFQ). The maize CAP-D3 protein value is based on a truncated v3 gene model (the v5 model is full length) and may be underestimated. Each subunit copy was normalized to SMC4 within each sample and summarized as the median across samples. Tripsacum was not included because its available RNA-seq comes from other tissues or conditions (Supplementary Note 13).

### Centromere clustering across lineages

Centromere clustering was compared across 13 species and an *Arabidopsis thaliana* knockout pair using latitude maps from matrices downsampled to equal depth within each study. Centromeres were TRF satellite clusters confirmed within 2 Mb by a second method or by published data on the centromeric histone variant CENH3 (CENP-A); *Xenopus laevis* centromeres came from CENP-A data^104^ and were transferred by synteny to *Xenopus tropicalis*. Hi-C sources are listed in Supplementary Table 14.

### Condensin II copy number across lineages

Intact CAP-H2, CAP-G2 and CAP-D3 copies were counted by aligning the focal gene and its neighbors in the unduplicated relative (window sizes as above) with miniprot^105^ 0.18-r281 (-N 5 -p 0.3 --outs 0.3). For *X. laevis*, the v10.1 genome was searched with *X. tropicalis* as the unduplicated relative. A block required ≥ 5 neighbors within 8 Mb; a copy was intact if it covered ≥ 80% of the protein without frameshifts or premature stops. A loss required neighbors on both sides of the expected position and no assembly gap within 100 kb; maize and tripsacum calls were cross-checked with tblastn. SMC2 and SMC4 were counted from one miniprot search per genome (Supplementary Note 14).

A dosage deficit in the condensin II-specific subunits CAP-G2 and CAP-D3 was defined as min(nG2, nD3) < g, where nG2 and nD3 are intact copy numbers and g is the number of genome copies from WGDs within the last 30 million years: 2 in *Zea*, tripsacum, *Brachypodium hybridum* and *X. laevis*; 3 in *Brassica*; 1 elsewhere, including *A. thaliana* and *Isatis tinctoria* (At-α, ∼32 Ma, not counted). Polyploids were labeled tetraploid when the parental subgenomes remain separate chromosome sets (*B. hybridum*, *X. laevis*) and diploidized when they have been rearranged into a reduced, diploid-like karyotype (*Zea*, tripsacum, *Brassica*).

### Sister-lineage contrasts and species filtering

To account for lineage differences predating duplication, each WGD lineage was compared with its unduplicated sister by the difference in Cen score: maize and tripsacum with sorghum; *Brassica rapa* and *B. oleracea* with *I. tinctoria* (the closest sampled species without the Brassiceae triplication); *X. laevis* with *X. tropicalis*; *Brachypodium hybridum* with *B. stacei*; and the *cap-d3* knockout with its wild type. 95% CIs combined delete-one-chromosome jackknife standard errors of the two maps (delta method, log₂ scale).

Species were filtered in three steps on block-normalized whole-genome maps: (1) map quality, removing *Thlaspi arvense* (misplaced centromere annotation) and *Noccaea caerulescens* (unmappable centromeres); (2) readability of centromere crossings, removing species with X-shaped arm-to-arm alignment over the crossings (*Phaseolus vulgaris*, *Otatea glauca*, *Guadua angustifolia*) or centromeres too close to chromosome ends (*Lithachne pauciflora*, *Carassius gibelio*); and (3) contrast, removing species without a scorable sister lineage (*Olyra latifolia*, *Glycine max*); maps excluded at step 1 are in Supplementary Fig. 12 and representative maps excluded at step 2, together with a Triticeae example, are in Supplementary Fig. 13. Triticeae with Rabl configurations (barley, *Aegilops tauschii*, durum and bread wheat) were excluded before analysis.

### Hi-C of *Arabidopsis* condensin II mutants

*Arabidopsis* wild-type, *cap-d3* and *cap-d2* knockout Hi-C data^50^ were processed and scored as above with TAIR10 centromeres (34.8, 31.4 and 37.1 million contacts for the wild type, *cap-d3* and *cap-d2*, respectively); the *A. thaliana* map in the cross-species comparison was made from the same wild-type run in the cross-species pipeline (46.4 million contacts; satellite-based centromere calls).

### Statistics and reproducibility

Because neighboring genes are not independent, CIs and P values came from resampling 5-Mb sorghum blocks unless stated otherwise (1,000 bootstrap replicates for branch-wise loss percentages, 500 for the branch-specific hazard model and 300 for the factor effects in Fig. 2e; bootstrap P values two-sided). Other tests were Spearman’s ρ, binomial and exact multinomial tests, likelihood-ratio tests (1 d.f.) and permutation tests (200–2,000 permutations), two-sided unless stated as one-sided. Further replicate and permutation numbers are given in the subsections, and additional software parameters in Supplementary Note 15. Models were fitted in R 4.3.1 (https://www.r-project.org/; glm for logistic and complementary log-log regression; mgcv^106^ 1.9.1 for generalized additive models).

## Data availability

Raw Oxford Nanopore and Hi-C reads of the tripsacum accession Pete2 are deposited in the NCBI Sequence Read Archive under BioProject PRJNA1560357 (BioSample SAMN65131567). The Pete2 v3 haplotype assemblies have been submitted to GenBank under BioProject PRJNA1560940. Hi-C, ATAC-seq and whole-genome bisulfite sequencing reads of maize B73, sorghum BTx623 and tripsacum are available under BioProject PRJNA1560357 and PRJNA1569101. Accessions of all public data used are given in Supplementary Table 16. The Pete2 v3 hap1 gene annotation, processed contact matrices, compartment, TAD and loop calls, and gene-loss calls are available at [Zenodo 10.5281/zenodo.24663297].

## Code availability

The R script tree3d is available on GitHub (https://github.com/JianhaiChen/tree3d).

## Acknowledgements

We thank the UCI Research Cyberinfrastructure Center for access to the HPC3 cluster.

We thank the greenhouse staff for plant cultivation, maintenance and sample collection. This work was supported by the US National Science Foundation Plant Genome Research Program (award 2414478 to B.S.G. and J.J.E.) and the Initial Complement funds from the University of California Riverside (to S.K.K.R).

## Author contributions

J.J.E., B.S.G., and S.K.K.R. conceived the study. J.-H.C. assembled and annotated the Pete2 genome and performed analyses. J.-Y.W. sequenced the nanopore data. B.S.G. and J.J.E. prepared the samples and generated the Hi-C data. S.K.K.R., Y.C. and N.S. generated ATAC-seq and whole-genome bisulfite sequencing data. J.-H.C., B.S.G. and J.J.E. wrote the manuscript with input from all authors. S.K.K.R., E.C. and T.W. revised the manuscript. All authors read and approved the final manuscript.

## Extended Data Figures

**Extended Data Fig. 1.**
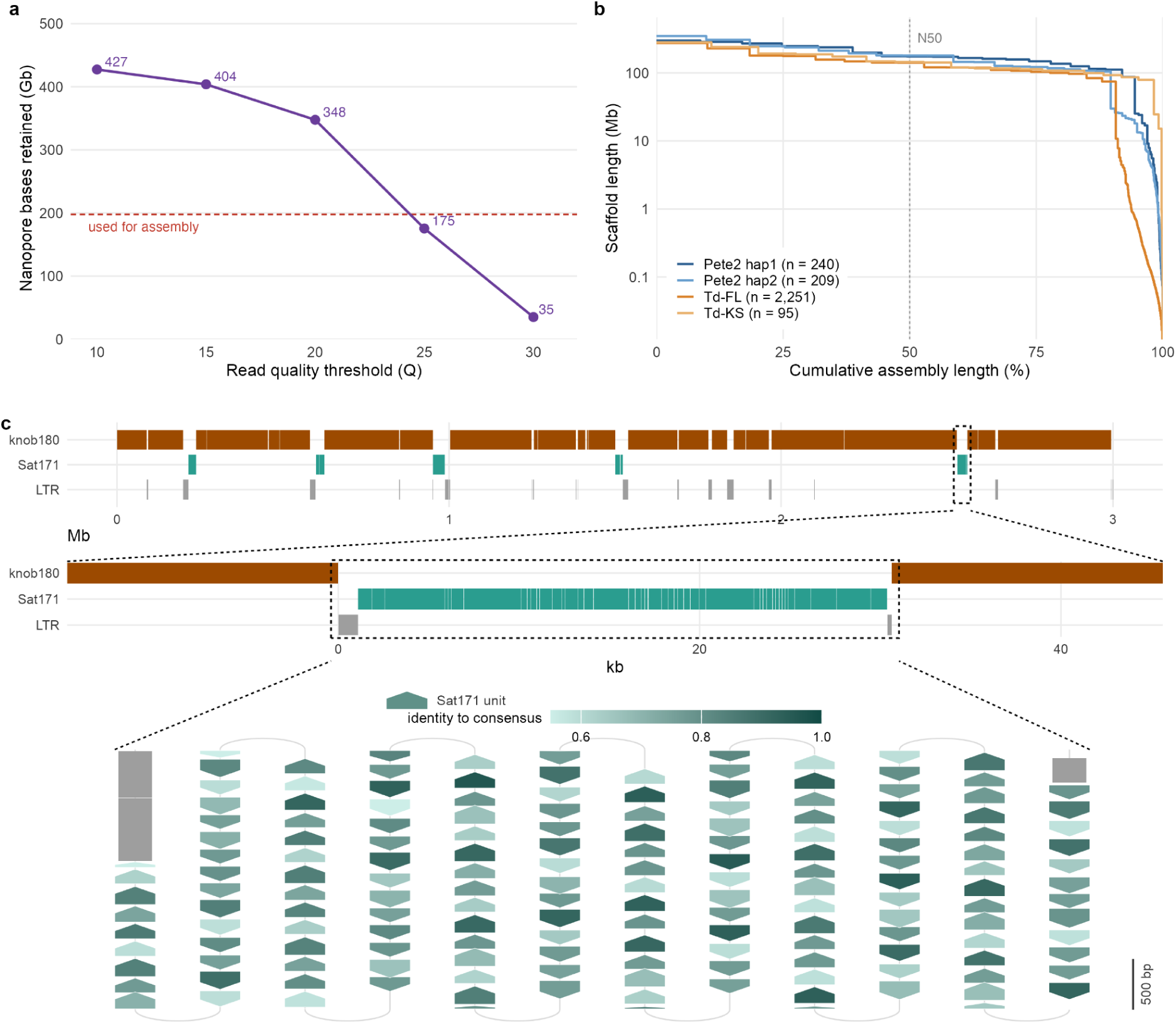
Assembly quality of the haplotype-resolved Pete2 genome and characterization of the Sat171 satellite. **a**, Oxford Nanopore read yield as a function of the per-read quality threshold. Dashed line, yield of the reads ≥ 30 kb used for assembly (198 Gb; approximately 58× coverage of the 3.39-Gb genome estimated from read depth). The full dataset comprised 34.4 million reads totaling 427.5 Gb (126× coverage), with a read N50 of 28.0 kb, a maximum read length of 1.03 Mb and a median quality score of 22.2; 70.7% of reads had quality scores ≥ 20. **b**, Scaffold size distributions of the two Pete2 haplotype assemblies and two published PanAnd reference assemblies (Td-FL and Td-KS)^29^, showing scaffold length (log scale) against cumulative assembly length. Dotted line, scaffold N50. Contig N50, assembly gaps and gene-space completeness are shown in Fig. 1b and Supplementary Fig. 2c. **c**, Organization of Sat171, a 171-bp satellite located between knob180 sub-arrays, shown at successive magnifications. Dashed boxes and connecting lines indicate regions enlarged below. Top, a 3-Mb knob block on chromosome 15 of Pete2 haplotype 1 (119,638,653–122,638,653); tracks show knob180, Sat171 and long terminal repeat (LTR) retrotransposons. The x axis indicates distance (Mb) from the start of the block. Middle, a 30.6-kb interval between two knob180 sub-arrays (chr15:122,169,042–122,199,677), almost entirely occupied by a 29-kb Sat171 array. The x axis indicates distance (kb) from the start of the interval. Bottom, the same interval displayed in 12 columns of 2.56 kb, with alternating downward and upward reading directions indicated by gray curves. Each arrow represents a 171-bp repeat unit (167 units in total), oriented according to its genomic orientation and colored by sequence identity to the consensus (median, 0.77; interquartile range, 0.66–0.83). Gray bars indicate LTR retrotransposon fragments at the ends of the interval. All Sat171 units are arranged head-to-tail in the same orientation. The Sat171 consensus sequence is provided in Supplementary Note 2.

**Extended Data Fig. 2.**
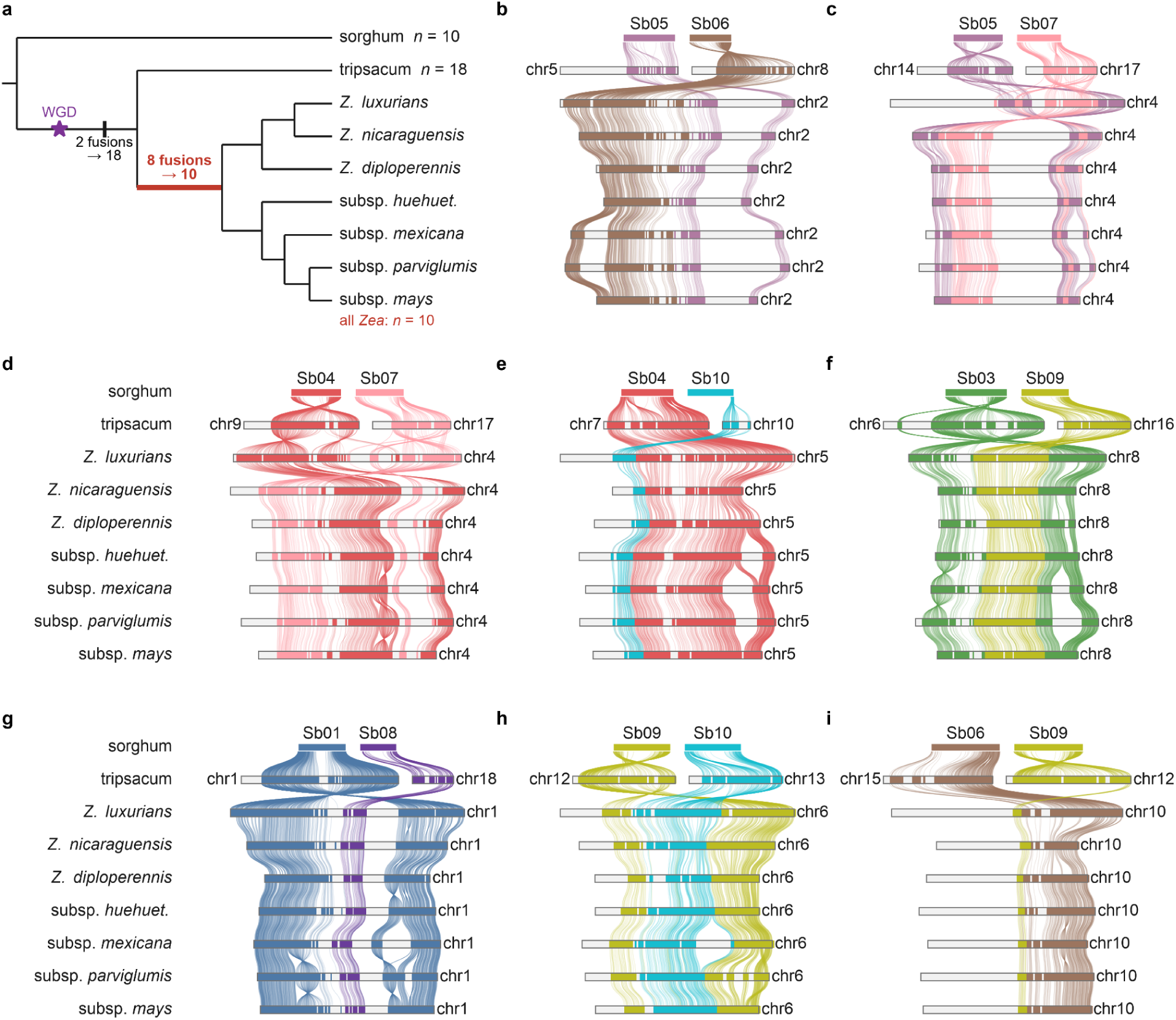
Eight chromosome fusions on the *Zea* stem lineage. **a**, Expected history of chromosome number evolution in the sampled taxa. Following whole-genome duplication (WGD; 2 × 10 = 20 chromosomes), two fusions shared with tripsacum reduced the chromosome number to 18 (Fig. 1e), and eight additional fusions are required to account for the reduction to n = 10 in *Zea*. If these eight fusions occurred on the *Zea* stem lineage (red), their syntenic configurations should be shared across all sampled *Zea* taxa and absent from tripsacum. The cladogram follows published *Zea* phylogenies^43^ (branch lengths not to scale), with tips aligned to the corresponding rows in b–i. Purple star, WGD; black tick, two fusions shared with tripsacum. **b–i**, Syntenic configurations of the eight *Zea*-specific fusions, each labeled by the two focal ancestral chromosome units defined relative to sorghum. Rows represent sorghum, *Tripsacum dactyloides* and seven *Zea* taxa. A single bar indicates that the two ancestral units reside on the same chromosome, whereas two bars indicate that they remain on separate chromosomes. Ribbons, AnchorWave syntenic anchors; bar colors, the focal unit with more anchors in each 2-Mb bin (gray, fewer than three anchors); labels at bar ends, chromosome identifiers in the respective assemblies. All eight configurations are shared across the sampled *Zea* taxa and absent from tripsacum.

**Extended Data Fig. 3.**
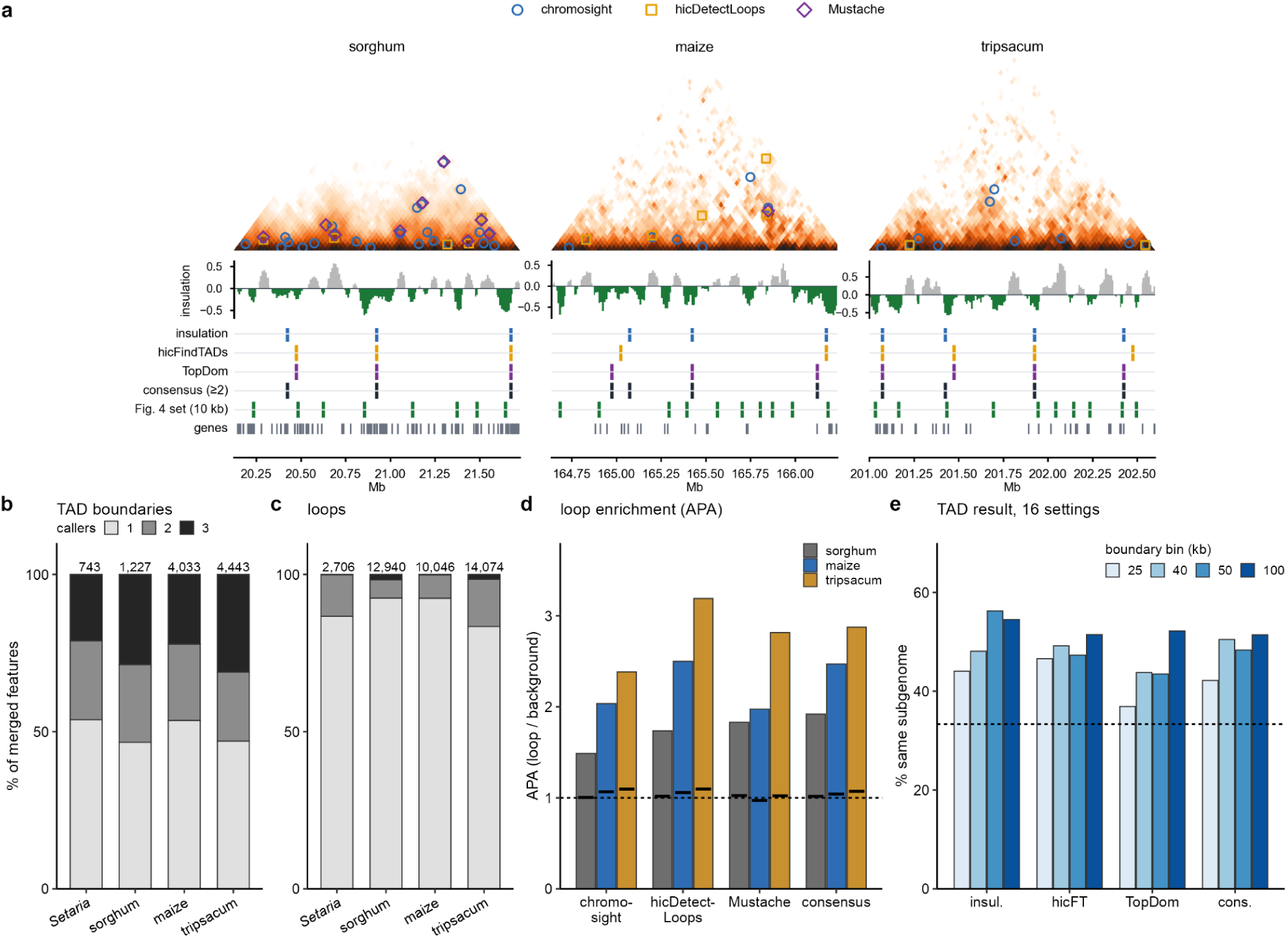
Consistency of TAD boundary and loop calls across methods in sorghum, maize and tripsacum. **a**, Representative 1.6-Mb regions in sorghum (Chr01:20.12–21.73 Mb), maize (chr4:164.64–166.24 Mb) and tripsacum (chr6:201.00–202.60 Mb). Top, Hi-C contact maps (25-kb bins) with loops identified by chromosight (circles), hicDetectLoops (squares) and Mustache (diamonds). Middle, insulation scores (10-kb bins, 80-kb window; for visualization only); green, stronger insulation (negative scores); gray, weaker insulation (positive scores). Bottom, topologically associating domain (TAD) boundaries identified at 50-kb resolution using insulation scores, hicFindTADs and TopDom; consensus boundaries supported by at least two methods; insulation-based boundaries at 10-kb resolution (100-kb window) used in Fig. 4d; and gene positions. **b**, Percentage of TAD boundaries (50-kb resolution) supported by one (light gray), two (gray) or three (black) methods across the four species, including *Setaria*. Numbers indicate the total number of boundaries after merging calls across methods. **c**, As in b, but for loops spanning 20 kb–2 Mb. Mustache identified few loops in *Setaria*, for which Hi-C sequencing depth was approximately one-ninth that of sorghum. **d**, Aggregate peak analysis (APA) of loops spanning 60 kb–2 Mb identified by each caller and of consensus loops. Gray, sorghum; blue, maize; ochre, tripsacum; black lines, control loops shifted by 500 kb; dashed line, no enrichment (Methods). **e**, Locus-level analysis of TAD boundary changes (Fig. 3d) repeated using 16 boundary sets (insulation scores, hicFindTADs, TopDom and their consensus, each at 25-, 40-, 50- and 100-kb resolution, indicated by light to dark shading). Bars indicate, among loci at which exactly two of the four copies differed in TAD boundary state from sorghum, the percentage at which both changed copies belonged to the same ancestral subgenome. Dashed line, random expectation (one-third). Subgenome bias was significant in 15 of the 16 boundary sets (P ≤ 0.002, one-sided permutation tests), with TopDom at 25-kb resolution being the only exception (37%, P = 0.116).

**Extended Data Fig. 4.**
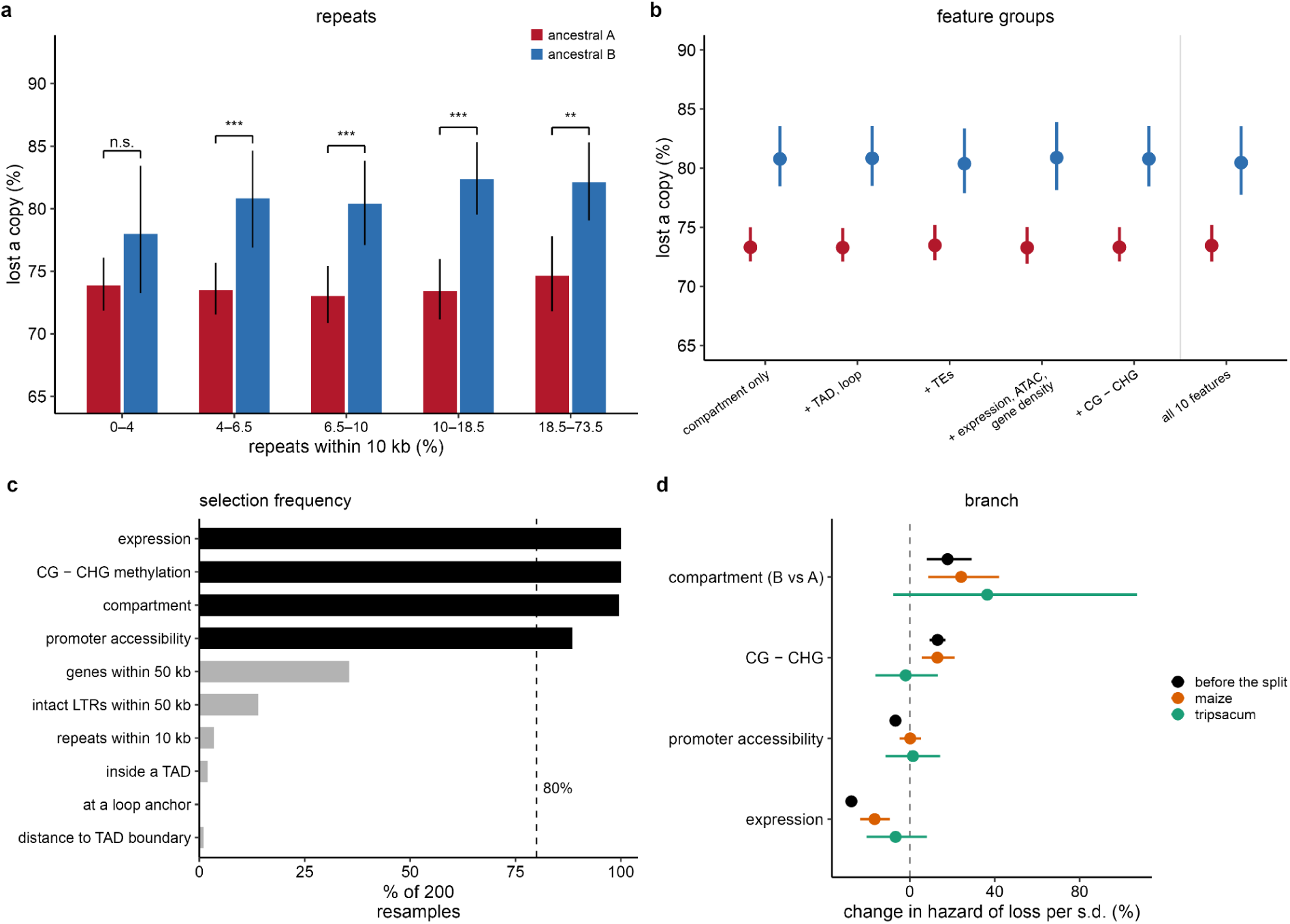
The effect of ancestral compartment identity on gene loss after accounting for local repeats and other ancestral features. **a**, Percentage of ancestral A- (red) and B-compartment (blue) loci that lost a gene copy across quintiles of repeat content within 10 kb (n = 13,483). Brackets indicate comparisons between A and B within each quintile (***P ≤ 0.001; **P < 0.01; n.s., P ≥ 0.05). The compartment effect remained significant in a model including both compartment identity and repeat-content quintile (P ≤ 0.001). **b**, Predicted percentages of ancestral A- and B-compartment loci that lost a gene copy from logistic regression models including compartment identity alone, compartment identity with each feature group separately, or compartment identity with all nine other features (A versus B, P ≤ 0.001 in all models). **c**, Percentage of 200 bootstrap replicates in which each feature was retained by Bayesian information criterion (BIC)-based selection in a discrete-time model of gene loss across the three evolutionary branches. Black bars indicate features retained in at least 80% of replicates; dashed line, 80% threshold. **d**, Branch-specific effects of the four features retained in the final discrete-time model (black, before the maize–tripsacum split; orange, maize; green, tripsacum), expressed as the relative change in the hazard of gene loss (hazard ratio − 1) per standard deviation increase in each feature or for B versus A compartment identity. **b–d**, Analyses were based on 12,357 loci. Error bars, 95% confidence intervals estimated by bootstrapping 5-Mb ancestral blocks.

**Extended Data Fig. 5.**
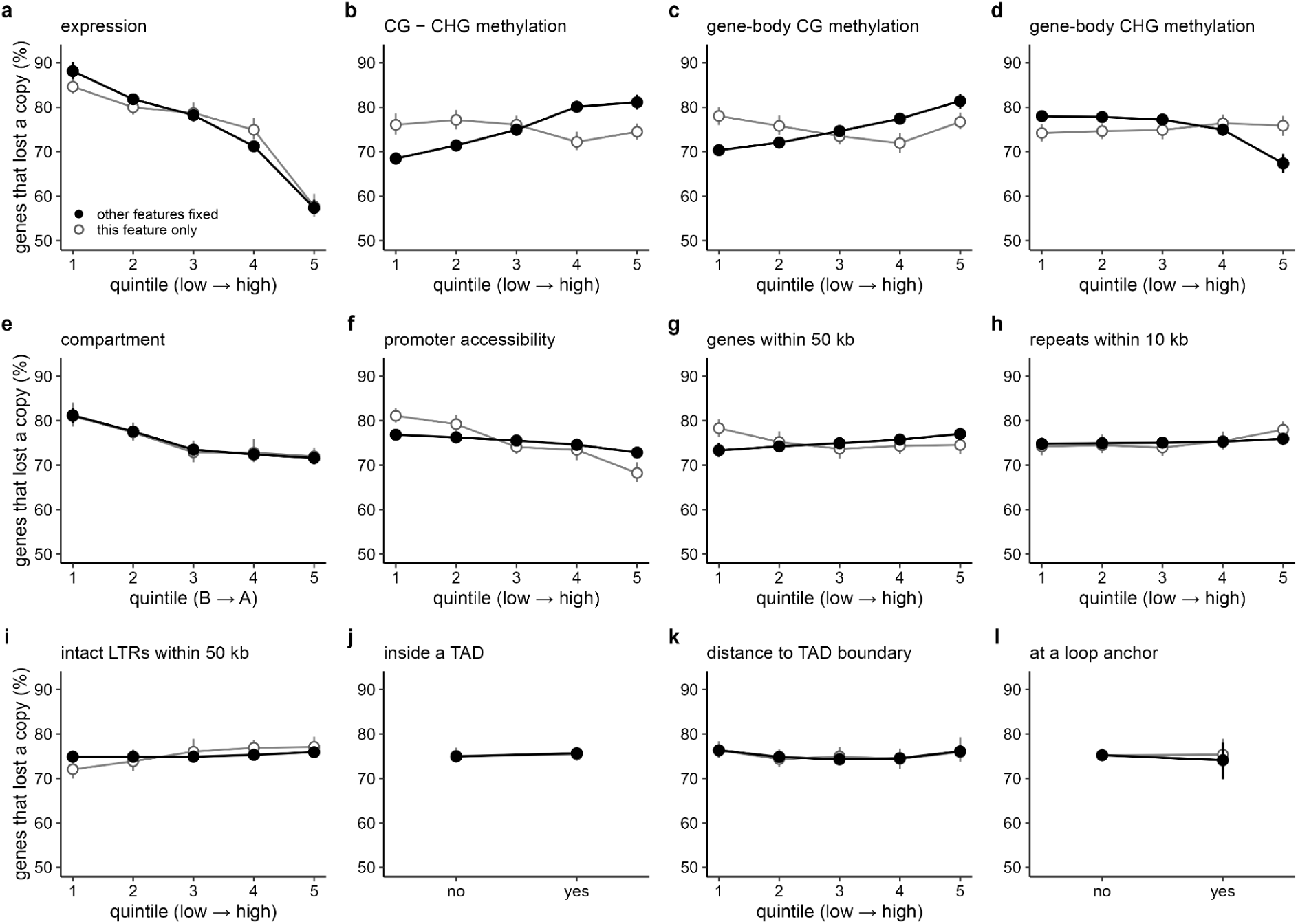
Effects of ten ancestral features on gene loss before and after adjustment for other features. **a–l**, Percentage of loci that lost a gene copy across quintiles of each ancestral (sorghum) feature (two groups for binary features), with adjustment for all other features (filled symbols; accumulated local effects from a generalized additive model including all features) or without adjustment (open symbols; single-feature models). **b**, Difference between standardized gene-body CG and CHG methylation (CG − CHG); the individual effects of CG (c) and CHG (d) methylation were estimated from a model including both. Analyses were based on 12,357 loci. Error bars, 95% confidence intervals estimated by bootstrapping 5-Mb ancestral blocks. Features retained in the final model (Extended Data Fig. 4c): expression (a), gene-body methylation (b), compartment identity (e) and promoter accessibility (f).

**Extended Data Fig. 6.**
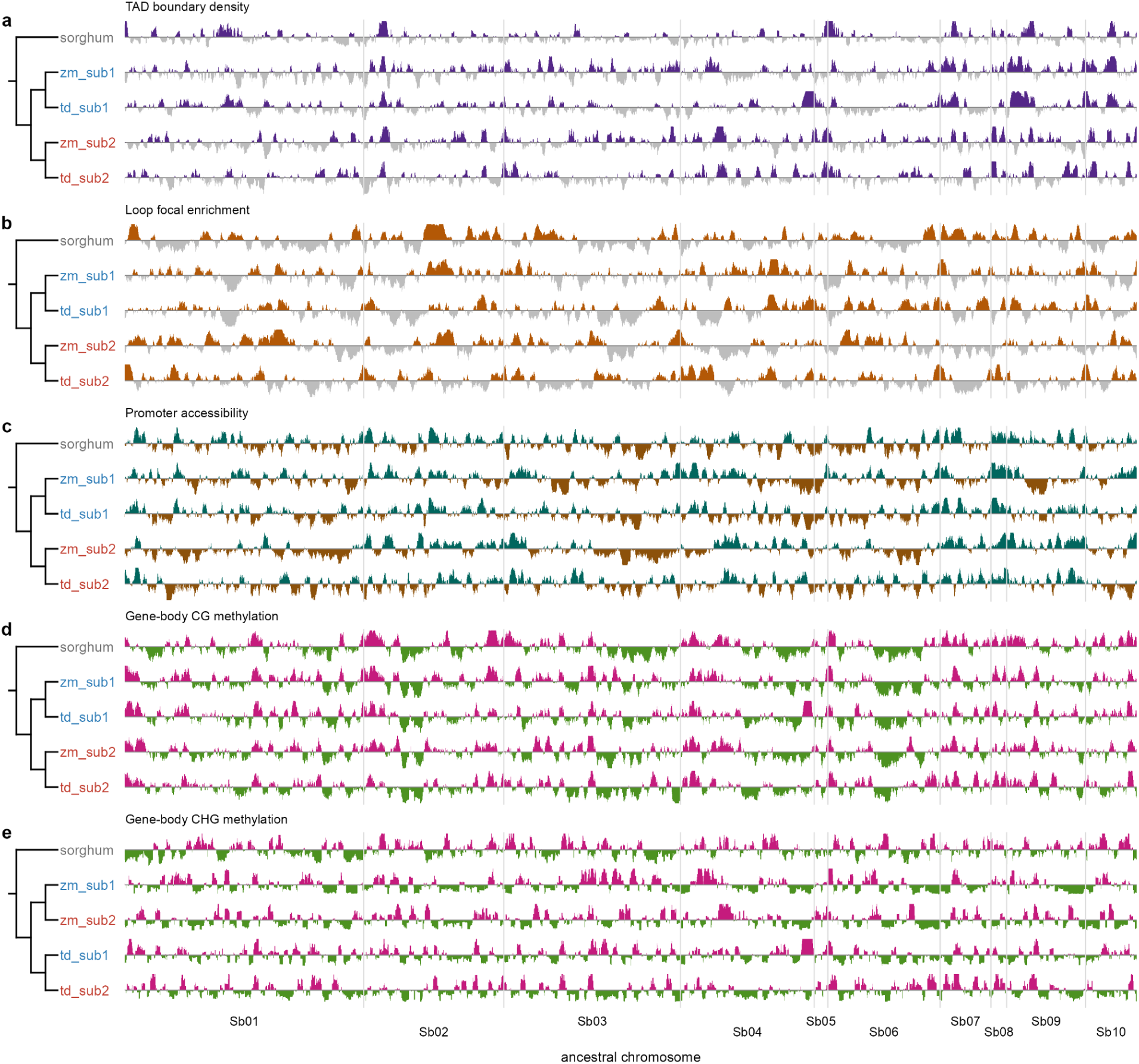
TAD boundaries, loops, promoter accessibility and gene-body CG methylation group by subgenome, whereas CHG methylation groups by species. a–e, Profiles of topologically associating domain (TAD) boundary density (a), loop focal enrichment (b), promoter accessibility measured by ATAC-seq (c), gene-body CG methylation (d) and CHG methylation (e) (H = A, C or T) in sorghum and the four subgenomes (zm_sub1, zm_sub2, td_sub1 and td_sub2), plotted along the ten ancestral chromosomes (Sb01–Sb10) in ancestral gene order for 2,954 loci retained in all four subgenomes. Positive and negative deviations from the genome-wide mean are shown in purple and gray (a), orange and gray (b), green and brown (c), and pink and green (d,e), respectively. Neighbor-joining trees were constructed from genome-wide profiles of each feature as in Fig. 3a. Bootstrap support (500 replicates resampling 5-Mb ancestral blocks) for grouping by subgenome is 100% (a), 74% (b), 100% (c) and 97% (d), and for grouping by species is 79% (e). All features except CHG methylation group the four subgenomes by ancestral subgenome identity, albeit with weaker support for loops, whereas CHG methylation groups them by species.

**Extended Data Fig. 7.**
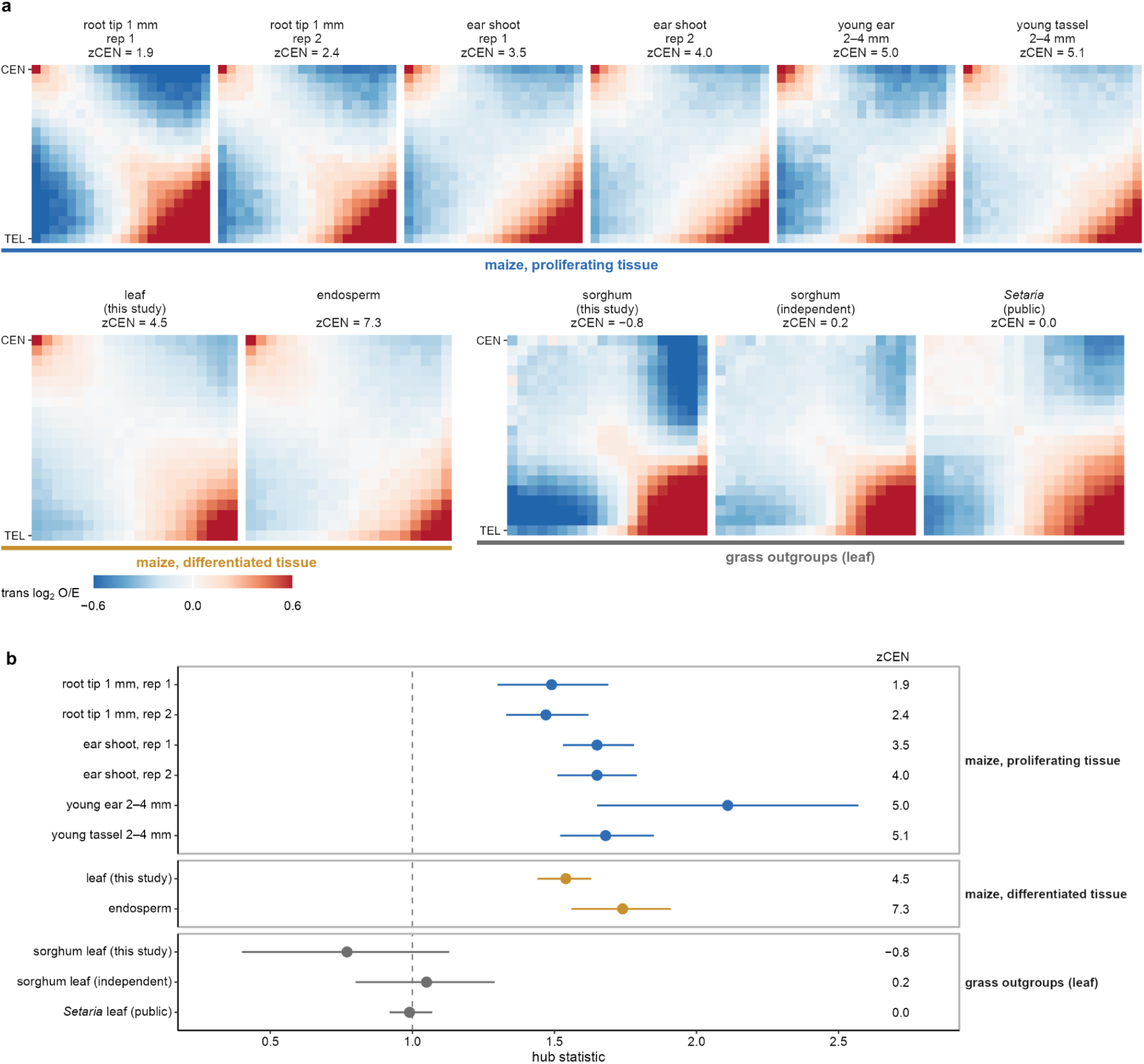
Centromere clustering in maize is stable across tissues. **a**, Interchromosomal latitude maps (20 chromosome arm-position classes from the centromere (CEN) to the telomere (TEL); log₂-transformed observed/expected (O/E) interchromosomal contacts, capped at ±0.6; satellite-masked; 250-kb bins). Proliferating maize tissues include root tips (1 mm) and ear shoots (two replicates each), and young ears and tassels (2–4 mm)^107^. Differentiated maize tissues include leaves (B73, this study) and endosperm. Grass outgroups include leaves of sorghum (this study and an independent dataset, SRR28982497) and *Setaria*^64^ (SRR7700687). Public maize datasets: root tips and ear shoots, PRJNA1211164^108^; young ears and tassels, SRR10873350 and SRR10873342, respectively; endosperm, SRR7700695. Lines below the maps indicate sample groups; zCEN, centromere-clustering z-score (Methods; Supplementary Note 12). **b**, Quantification of centromere clustering using the hub statistic (1 indicates no enrichment), with 95% confidence intervals estimated by leave-one-chromosome-out jackknifing. Numbers indicate zCEN scores. To minimize sequencing-depth effects, maps were randomly downsampled to 12.25 million contacts (the median depth of the public maize tissue datasets), except those already at or near this depth (11.5–12.5 million contacts). All maps were rebalanced and scored at 250-kb resolution using the same satellite-masking and centromere-identification criteria. For sorghum (this study), zCEN is −0.8 after downsampling, compared with −0.4 for the full-depth map (249 million contacts; Supplementary Table 12).

**Extended Data Fig. 8.**
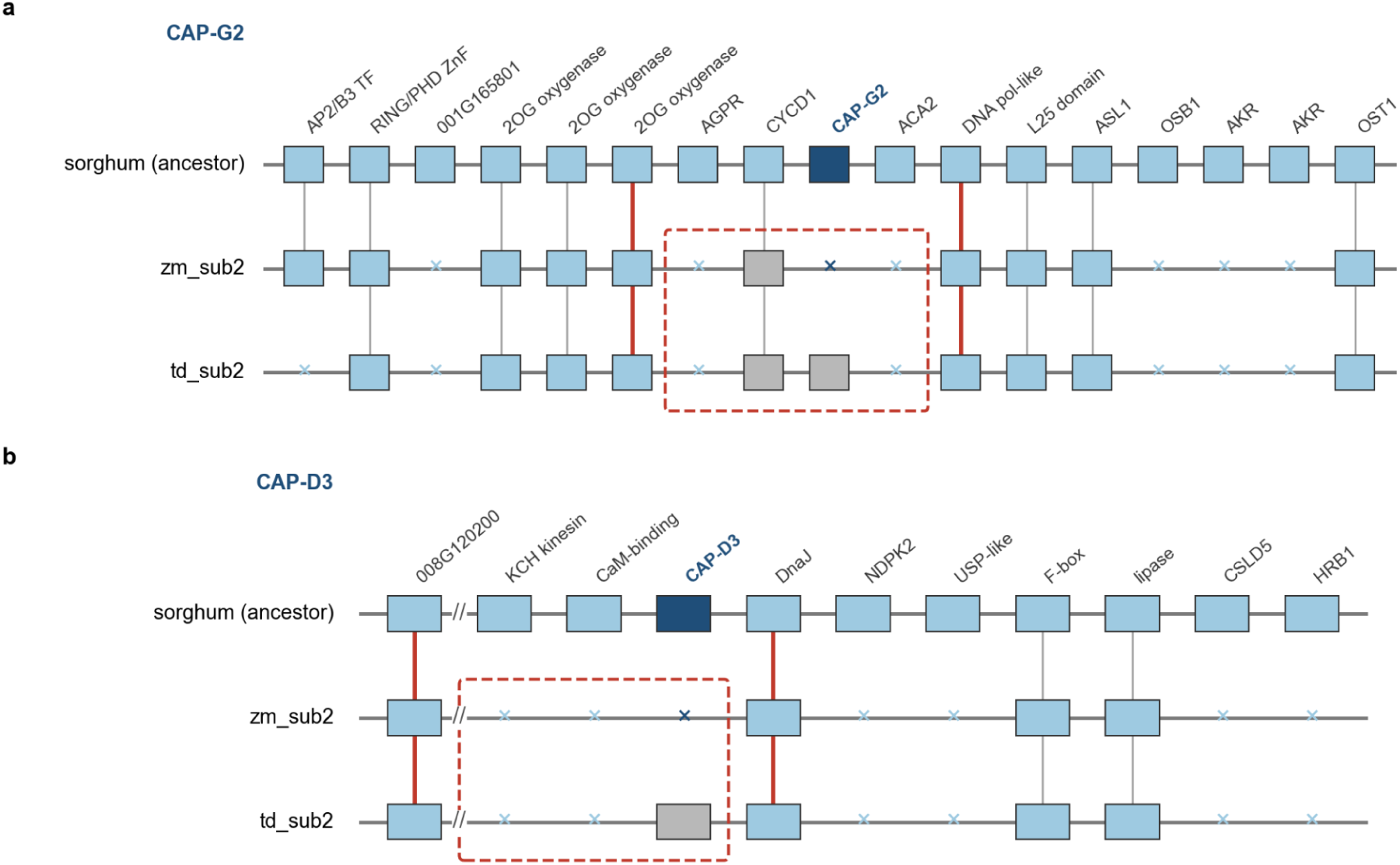
Inferred shared loss of the condensin II genes CAP-G2 and CAP-D3 in maize and tripsacum. **a**,**b**, Gene-level microsynteny around CAP-G2 (a) and CAP-D3 (b), showing the ancestral gene order in sorghum and the corresponding subgenome 2 regions in maize and tripsacum. Dark blue boxes, condensin II genes; light blue boxes, neighboring genes; gray boxes, gene fragments; crosses, lost genes; gray vertical lines, retained homologs; red lines, conserved flanking genes shared by maize and tripsacum. Dashed outlines delineate regions of shared gene loss or fragmentation, encompassing four ancestral genes at the CAP-G2 locus and three at the CAP-D3 locus. Both species retain partial copies of CYCD1, and tripsacum also retains fragments of CAP-G2 and CAP-D3. Double slashes indicate an omitted ∼1.3-Mb interval on sorghum chromosome 8, within which no ancestral genes are retained in subgenome 2 of either species. The position of the gene immediately to the left of the break (008G120200) was inferred from AnchorWave anchors.

**Extended Data Fig. 9.**
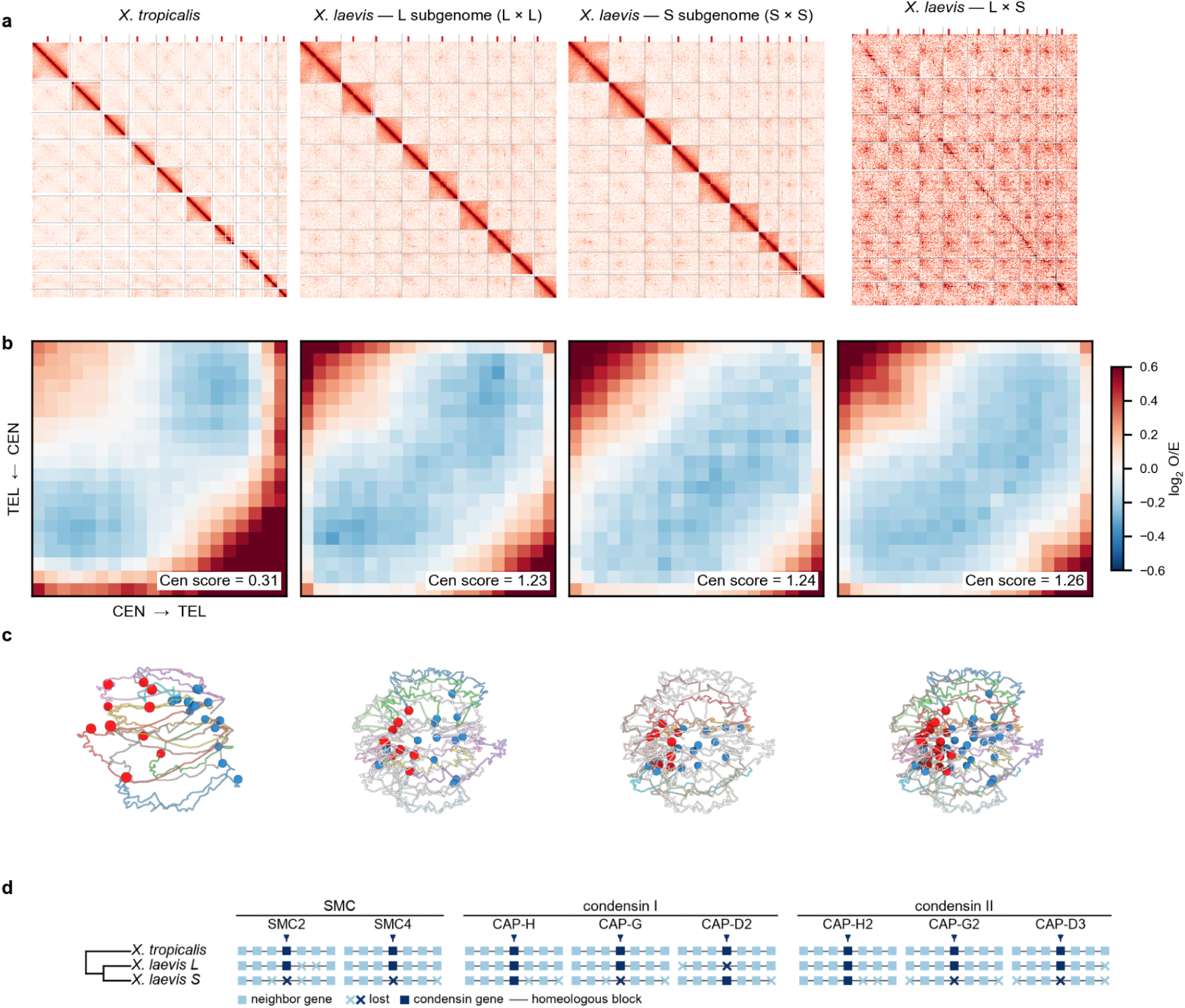
Centromere clustering in *X. laevis* involves both subgenomes and coincides with loss of CAP-G2 and CAP-D3 from subgenome S. **a**, Sperm Hi-C contact maps of diploid *X. tropicalis* (n = 10) and allotetraploid *X. laevis* (n = 18) (GEO GSM5931557 and GSM6749323^109^; each downsampled to 28 million contacts; 1-Mb bins; log₁₀-transformed ICE-balanced contacts). Contacts in *X. laevis* are shown separately within the L (L × L, 36 chromosome pairs) and S (S × S, 36 pairs) subgenomes and between them (L × S, 81 pairs; L chromosomes as rows). Red ticks, centromeres (identified from CENP-A data for *X. laevis*^104^ and by synteny for *X. tropicalis*). The faint diagonal in the L × S map corresponds to homoeologous chromosome pairs and may reflect ambiguous read assignment (mapping quality ≥ 1). **b**, Latitude maps of interchromosomal contacts from a (250-kb bins; 20 latitude classes; observed/expected (O/E) contact ratios averaged within each group). Centromere-containing bins were excluded, but satellite sequences were not masked. Numbers indicate Cen scores, calculated as in Fig. 5b. The combined Cen score across all *X. laevis* chromosome pairs is 1.25. **c**, Three-dimensional chromosome models reconstructed by multidimensional scaling (2-Mb beads). Red and blue spheres indicate centromere-proximal and terminal beads, respectively. The L × L and S × S panels show the same *X. laevis* model, with the other subgenome shown in gray. Models are for illustrative purposes only. **d**, Retention of condensin genes in *X. laevis*, inferred from synteny with *X. tropicalis*. CAP-H2 is retained in both subgenomes, whereas CAP-G2 and CAP-D3 are retained only in L, despite the conservation of their flanking syntenic regions in S. Symbols as in Fig. 5c; lines connect homoeologous blocks. Gene order follows *X. tropicalis*, with three neighboring genes shown on either side of each condensin gene. Among condensin I subunits, CAP-G is retained only in L and CAP-D2 only in S.

