## Supplementary notes for "Whole-genome duplication drives reciprocal coevolution of rediploidization and 3D genome architecture"


#### Index



- **Supplementary Notes 2**
  - Supplementary Note 1: Tripsacum genome assembly and assembly quality 2
  - Supplementary Note 2: Repeat annotation and identification of knob180 arrays 3
  - Supplementary Note 3: Gene annotation 3
  - Supplementary Note 4: Subgenome assignment 3
  - Supplementary Note 5: Gene-loss classification and timing 4
  - Supplementary Note 6: Hi-C data processing 4
  - Supplementary Note 7: TAD boundaries and chromatin loops 5
  - Supplementary Note 8: ATAC-seq and whole-genome bisulfite sequencing 5
  - Supplementary Note 9: Comparison of chromatin features among subgenome copies 6
  - Supplementary Note 10: Rearrangement and fractionation indices 6
  - Supplementary Note 11: Ancestral compartment and gene loss 6
  - Supplementary Note 12: Centromere clustering and 3D chromosome models 7
  - Supplementary Note 13: Condensin gene copies and expression 7
  - Supplementary Note 14: Condensin II dose and centromere clustering across lineages 8
  - Supplementary Note 15: Additional software parameters 8
  - Supplementary Note 16: Additional results 8
- **Supplementary Tables 10**
  - Supplementary Table 1 10
  - Supplementary Table 2 11
  - Supplementary Table 3 11
  - Supplementary Table 4 11
  - Supplementary Table 5 11
  - Supplementary Table 6 11
  - Supplementary Table 7 11
  - Supplementary Table 8 11
  - Supplementary Table 9 11
  - Supplementary Table 10 11
  - Supplementary Table 11 12
  - Supplementary Table 12 12
  - Supplementary Table 13 12

- Supplementary Table 14 ... 12
- Supplementary Table 15 ... 12
- Supplementary Table 16 ... 12
- Supplementary Table 17 ... 12
- Supplementary Table 18 ... 12

**Supplementary Figures ... 13**

- Supplementary Figure 1 ... 13
- Supplementary Figure 2 ... 14
- Supplementary Figure 3 ... 15
- Supplementary Figure 4 ... 17
- Supplementary Figure 5 ... 19
- Supplementary Figure 6 ... 21
- Supplementary Figure 7 ... 23
- Supplementary Figure 8 ... 25
- Supplementary Figure 9 ... 27
- Supplementary Figure 10 ... 29
- Supplementary Figure 11 ... 30
- Supplementary Figure 12 ... 31
- Supplementary Figure 13 ... 33

**References ... 34**



### Supplementary Notes

Supplementary Notes 1–15 provide additional methodological details, broadly following the order of the Methods subheadings; Supplementary Note 16 reports additional results.

#### Supplementary Note 1: Tripsacum genome assembly and assembly quality

*Assembly.* As described in Methods, we used duplex basecalling of Oxford Nanopore reads, hifiasm[1] phasing with a 20% subsample of Hi-C reads (--h1/--h2), chromap[2] mapping, and YaHS[3] scaffolding. Chromosomes were constructed by joining whole hifiasm contigs with 100-bp gaps (two joins in hap1, three in hap2); all other gaps lay within hifiasm contigs. Chromosome names and orientations were matched to Td-KS by rank correlation of 1-Mb windows aligned with minimap2[4] (asm20). Contact maps were manually curated in Juicebox[5].

*Assembly quality.* Contig N50 was computed after splitting scaffolds at runs of ≥ 10 Ns. A chromosome end was classified as containing a telomere if its terminal 20 kb contained ≥ 50 TTTAGGG/CCCTAAA units. Gene-space completeness was assessed with compleasm[6] (poales_odb12 and four broader odb12 lineages; release 2026-05-22). Genome size was estimated by dividing the number of primary-aligned ONT bases by their mean depth across

23,649 10-kb windows unique in hap1 (3.39 Gb, 95% CI 3.36–3.42 Gb; flow cytometry yielded ~3.6 Gb[7]). ONT 21-mers and, as an independent check, Hi-C 21-mers were analyzed with meryl, GenomeScope2[8] ($p = 2$; $p = 4$ for sensitivity analysis) and Merqury[9] (Supplementary Table 1d).

*Haplotype comparison and dot plots.* To assess haplotype collinearity, we masked hap1 knob180 arrays, split hap1 into 10-Mb chunks and aligned the haplotypes with minimap2 (-cx asm5 --secondary=no). Primary alignments ≥ 10 kb with mapping quality (MAPQ) ≥ 1 were retained (Supplementary Fig. 2a). Dot plots against Td-FL and Td-KS used the sorghum CDS alignments described in Methods (Supplementary Fig. 3). To compare chromosome ends among the four assemblies (Supplementary Fig. 5), sorghum genes were aligned directly to each assembly using the same approach (minimap2 -x splice; same filters), without liftover. In this comparison, knob satellite was identified with a knob k-mer set, defined as 21-mers occurring ≥ 5 times in a 3% sample of hap1 TE_00018388 arrays (the knob180 family; Supplementary Note 2).

#### Supplementary Note 2: Repeat annotation and identification of knob180 arrays

Repeats were annotated as in Methods. Family TE_00018388 (labeled DNA/DTM in the Td-FL library; 0.95 Gb of hap1) was classified as knob180 by searching eight 20-kb windows from its arrays with blastn[10] against the *T. dactyloides* and maize 180-bp knob clones listed in Methods. Hits covered 68–100% of each array window at 93.3–93.9% identity to the *T. dactyloides* clones. Sat171, identified by matches to TE_00011311 (3,005-bp consensus), was present in 375 of the 432 gaps (< 100 kb) between knob180 sub-arrays. The Sat171 consensus (Extended Data Fig. 1c; majority rule from 425 units) is
TTGTCATGTTTGACATGTCATAGCAAACAAAAATCCTAGGAATCAGAAACCCAAAATA
GCGAAAAAAACTCATGACCCCGGGTATTTGAGCTCCTCTCGGGTGTAAAATTTTGCCC
AAACCACACTAAAAATTTAGAGAACTCGTTGTTTGTAAGCAAAAACTAGTCAGTA.
Repeat-unit identity was measured by local alignment against a doubled consensus.

#### Supplementary Note 3: Gene annotation

Gene models were transferred to both haplotypes with Liftoff[11] (-polish), using the combined published Td-FL and Td-KS annotations as the source.

#### Supplementary Note 4: Subgenome assignment

*Maize.* AnchorWave[12] blocks (proali -R 2 -Q 1; B73 v5) were assigned using the rule described below for tripsacum, yielding 37 segments (20 zm_sub1, 17 zm_sub2; Supplementary Table 2a,b). All 37 assignments agreed with the blocks reported by Schnable *et al.*[13] after conversion to v5 through the MaizeGDB v3-to-v5 gene correspondence; at the gene level, 23,457 of 23,522 comparable genes (99.7%) agreed with the classification of Zhang *et al.*[14], converted through the MaizeGDB v4-to-v5 correspondence.

*Tripsacum.* AnchorWave blocks with ≥ 20 sorghum anchors were assigned to two lineages for each ancestral chromosome. Blocks overlapping by ≥ 30% of the shorter block in sorghum coordinates were assigned to different lineages, whereas blocks on the same tripsacum chromosome that overlapped by < 5% and lay < 5 Mb apart in sorghum and < 20 Mb apart in tripsacum were assigned to the same lineage. The lineage retaining more genes was designated subgenome 1 (Supplementary Table 3). Subgenomes were matched between maize and tripsacum using 13,208 sorghum genes anchored in both species.

*Junctions.* In maize, segments were defined as runs of consecutive AnchorWave blocks (≥ 20 sorghum gene anchors) with the same ancestral chromosome and subgenome; in tripsacum, they were runs of ≥ 25 anchors after majority smoothing over ±12 anchors. Junctions were defined as boundaries between adjacent segments of different ancestral origin. A junction was considered shared by maize and tripsacum when both joined the same pair of ancestral chromosomes and had an internal endpoint (> 3 Mb from the sorghum chromosome end) within 1 Mb of each other in sorghum coordinates; both ends of a nested insertion were classified together.

#### Supplementary Note 5: Gene-loss classification and timing

As described in Methods, we scored copy retention, restored missing hap1 copies from hap2, excluded sets whose hap2 copy lay on an unplaced scaffold and assigned losses and fusions to branches by parsimony (Fig. 1f,g and Extended Data Fig. 2).

#### Supplementary Note 6: Hi-C data processing

*Pipeline.* As described in Methods, reads were aligned with bwa-mem2[15] and parsed with pairtools[16] parse2, then sorted, merged and deduplicated (pairtools dedup --max-mismatch 3). Pairs on the assembled chromosomes were assigned to Arima four-enzyme fragments (DpnII for *Setaria*), and same-fragment pairs were removed. For pairs whose ligation junction was not sequenced, inward- and outward-facing pairs were also removed if their separation was below the library-specific distance at which the frequency of that orientation converged to the ++/−− level. Valid pairs were then binned and balanced genome-wide by iterative correction (ICE[17]; settings in Supplementary Note 15). Public *Setaria* Hi-C data[18] were processed in the same way, and *Setaria* E1 (100 kb) was computed from the MAPQ ≥ 30 matrix and agreed with the estimate from the MAPQ ≥ 1 matrix ($r = 0.997$).

*Compartments and arm mask.* E1 was computed with cooltools[19] eigs_cis, and chromosome arms were masked according to the gene-density criterion described in Methods (Supplementary Table 17).

*Controls.* Because Arima four-enzyme fragments are often shorter than reads, parse2 also records contacts within a single read. To assess the reliability of within-read contacts, we compared them with between-read contacts downsampled to the same depth. Agreement between two random halves of the between-read contacts provided a benchmark. Agreement between within-read and between-read maps was at least as high as agreement between the two halves (Pearson r of $\log_2$ O/E, 0.42–0.52 versus 0.40–0.50; Supplementary Fig. 7a,b). The same sorghum and maize reads were also processed with Juicer[20] (Supplementary Fig. 7c). For both comparisons, matrices were binned identically, re-balanced with cis-ICE and analyzed with the same code, and topologically associating domain (TAD) boundaries (insulation minima) were compared by the Jaccard index (shared boundaries divided by all boundaries in either set; ±25-kb tolerance). Maize compartments were compared with the independent B73 dataset described in Methods, with the eigenvector and its sign selected for each chromosome according to gene density (Supplementary Fig. 7d).

#### Supplementary Note 7: TAD boundaries and chromatin loops

To define consensus TAD boundaries, boundaries were called at 25, 40, 50 and 100 kb (insulation score also at 10 kb) with the insulation score (cooltools; ten-bin window, Li threshold), hicFindTADs[21] (300 kb–1 Mb, $q < 0.01$) and TopDom (in-house Python re-implementation of Shin *et al.*[22]; five-bin window; one-sided Mann–Whitney $P < 0.05$). Boundaries within one bin of each other were merged, and consensus boundaries were defined as those detected by at least two methods. Loops were called with chromosight[23] (--pearson 0.3; 5–100 kb tiers), hicDetectLoops[24] (-pit 0; 10–25 kb merged with hicMergeLoops; ≤ 2 Mb) and Mustache[25] (10 and 25 kb; ≤ 2 Mb). Calls were merged when both anchors lay within 25 kb, and consensus loops were defined as those detected by at least two callers. Aggregate peak analysis (APA) used loops of 60 kb–2 Mb on 10-kb MAPQ ≥ 1 matrices (O/E relative to the median of each diagonal; central 3 × 3 pixels relative to four 5 × 5 corners; loops shifted by 500 kb as a control). The TADs shown in Fig. 2b were defined as intervals between adjacent boundaries whose internal contacts exceeded same-distance contacts crossing either boundary by ≥ 0.2 in mean $\log_2$ O/E (25-kb matrix; expected value, mean of each diagonal).

#### Supplementary Note 8: ATAC-seq and whole-genome bisulfite sequencing

*ATAC-seq.* Reads were processed, peaks were called and consensus peaks were defined as described in Methods. To assess data quality, we measured the fraction of reads in consensus peaks (FRiP), enrichment at transcription start sites (TSSs; insertions within ±50 bp of the TSS relative to ±2-kb flanks) and the correlation of promoter insertions (TSS −1,000 to +500 bp, $\log_2$ counts per million) between replicates (Supplementary Fig. 7e).

*Whole-genome bisulfite sequencing.* WGBS reads were aligned with bwa-meth[26], duplicates were removed with samtools[27] markdup, and methylation was called with MethylDackel. Bisulfite conversion was estimated from CHH sites in chloroplast DNA: two million read pairs per species were aligned with bwa-meth (MAPQ ≥ 20) to the maize (NC_001666; also used for tripsacum) or sorghum (NC_008602) chloroplast genome (Supplementary Fig. 7f). Maize gene-body methylation was compared with an independent B73 leaf methylome (GSE120304)[28], whose per-cytosine calls were transferred to B73 v5 coordinates and compared across the same gene bodies (≥ 20 calls per gene; Supplementary Fig. 7g).

#### Supplementary Note 9: Comparison of chromatin features among subgenome copies

Ancestral loci retained in all four copies were defined on Pete2 (Supplementary Table 7). Features were scored and used to construct chromosome tracks (Fig. 3a) and neighbor-joining trees (Fig. 3a,b), as described in Methods. TAD boundary density was computed from insulation-score boundaries at 50 kb (500-kb window), and trees were constructed from unsmoothed values.

#### Supplementary Note 10: Rearrangement and fractionation indices

*Arm-end definitions.* Five arm-end definitions were compared with the same code: the physical end; the outermost annotated gene; the outermost syntenic gene (primary); the outermost gene with ≥ 5 genes within ±500 kb; and the first 100-kb bin, moving inward from the telomere, at which the cumulative share of unweighted bins fell below 0.5 (Supplementary Tables 9 and 10).

#### Supplementary Note 11: Ancestral compartment and gene loss

*Loss model.* The analysis in Fig. 2 included the 13,483 sorghum genes in Supplementary Table 4 that had a TSS in the T2T assembly, a 100-kb sorghum E1 value (cooltools eigs_cis, phased by gene density) and values for all sorghum covariates. Loss of a copy (0/1) was modeled by logistic regression on the sorghum compartment, entered as a binary term (B = 1 for ancestral B loci), together with nine other standardized sorghum features (Methods). The model was fitted on the 12,357 genes with all features and a *Setaria* ortholog (13,483 genes without the *Setaria*-ortholog requirement). Effects are average marginal effects (percentage points per s.d.; B versus A for compartment). The 95% CIs and P values were estimated from 300 (effects) or 1,000 (P values, predicted percentages) bootstrap replicates over 5-Mb sorghum blocks, and each term was also evaluated by a likelihood-ratio test comparing the full model with a model lacking that term ($\chi^2$, 1 d.f.). Nearby repeat content was the fraction of 21-mer probes (one every 100 bp within 10 kb of the TSS) that occur ≥ 5 times in the genome (Jellyfish[29] 2.3.0); intact LTR retrotransposons and gene density were measured within 50 kb. To assess sensitivity to ancestral compartment assignment, the model was refitted on loci whose compartment agreed between sorghum and the *Setaria* ortholog (Supplementary Table 6).

*Setaria outgroup.* A *Setaria* ortholog was classified as collinear with a sorghum gene when that ortholog lay on the *Setaria* chromosome carrying most orthologs of the ten sorghum genes on either side and within 2 Mb of their median position; segments and intervals additionally required anchor genes on one *Setaria* chromosome, ≤ 3 Mb apart, with the intervening genes in the same order. *Setaria* compartments, TADs and loops were inferred from public Hi-C data

(Supplementary Note 6); promoter accessibility came from young-leaf ATAC-seq (with genomic DNA as background) and gene-body methylation from bundle-sheath WGBS, both processed as for the other species (Supplementary Table 16). Expression was quantified with Salmon[30] 1.10.3 (Ensembl Plants release 63 transcripts) from 11 RNA-seq runs of untreated Yugu1 as $\log_2$(median TPM across six tissue groups + 0.1). Intact LTR retrotransposons were identified with EDTA[31] 2.3.0 (LTR module, as for sorghum), and repeat content and gene density were computed as for sorghum. To separate the outgroup from the expression data, the sorghum model was also refitted with *Setaria* expression in place of sorghum expression.

#### Supplementary Note 12: Centromere clustering and 3D chromosome models

*Latitude maps.* Satellites were masked as in Methods (Supplementary Table 12), except that in *X. laevis* and *X. tropicalis* only the centromere bin was excluded. Arm ends were defined as the physical chromosome ends in all species (outermost-syntenic-gene values in Supplementary Table 12). In sorghum, the unmappable centromere cores (0.5–4.7 Mb) were excluded. In an aggregate map of unbalanced *trans* contacts around all centromere crossings (500 kb, MAPQ ≥ 30, bins with at least half the median coverage), contacts 3–6 Mb from the crossings exceeded those 12–15 Mb away 1.29-fold in maize, 1.47-fold in tripsacum and 1.07-fold in sorghum. Public Hi-C runs for tissue and outgroup comparisons were subsampled to the first 60 million read pairs, mapped to RefSeq assemblies (bwa-mem2 -5SP; pairtools, MAPQ ≥ 30) and scored using centromere positions inferred from each assembly’s satellite arrays. The alternative score zCEN was calculated by subtracting the diagonal baseline from the centromere–centromere class and dividing by the s.d. of interior cells.

*Model fitting.* Models were fitted with HLM-Genome[32] as described in Methods. Beads with > 50% zero off-diagonal contacts were removed; most of them lay in knob180 arrays.

#### Supplementary Note 13: Condensin gene copies and expression

*Grasses.* Proteins from each sorghum ±25-gene window were aligned with DIAMOND[33] 2.2.8 (--more-sensitive, $E \leq 10^{-10}$) to the maize, tripsacum and *Setaria* proteomes and with miniprot[34] to Pete2 hap1. A gene was scored as present if it was an AnchorWave subgenome copy or had a hit with ≥ 70% identity (≥ 60% only for defining *Setaria* orthologs of the window genes) and ≥ 50% coverage within 3 Mb of that copy’s syntenic region. A remnant was defined as a tblastn[10] locus ($E \leq 10^{-5}$) in the expected block that covered < 70% of the protein. A gene was classified as lost if the syntenic block was present but no hit was found.

*Expression.* Data sources are listed in Supplementary Table 16, and the normalization to SMC4 is described in Methods. Tripsacum was not included in Fig. 5d because its available RNA-seq (root tips, young inflorescences, tiller bases and cold-treated seedling leaves) does not match the seedling tissues used for maize and sorghum, and subunit-to-SMC4 ratios vary up to sixfold among maize tissues.

#### Supplementary Note 14: Condensin II dose and centromere clustering across lineages

*Centromeres.* Centromeres were defined as described in Methods; for *X. laevis*, positions were obtained from CENP-A data[35]. Chromosomes without a confirmed centromere were omitted.

*Copy calling.* Each condensin gene and its neighbors in an unduplicated relative (±10 genes from the sister lineage for *Xenopus*; ±30 *Arabidopsis* genes for Brassicaceae; ±20 rice genes for *Brachypodium*; the sorghum window for maize and tripsacum) were aligned with miniprot as in Methods, and a loss was called only when the syntenic block was present and uninterrupted by an assembly gap. *Setaria* CAP-G2, which has two frameshifts in the reference, was counted as one copy. SMC2 and SMC4 (shared with condensin I) were counted from one miniprot search of each whole genome. *Arabidopsis thaliana* SMC2 was counted as two copies (AT5G62410 and AT3G47460).

*Species set.* Triticeae were excluded because of their Rabl configuration (Supplementary Fig. 13). *Arabidopsis* wild-type, *cap-d3* and *cap-d2* Hi-C data (PRJEB52473, PRJEB67305)[36] were processed using the same approach as for the other species. Data sources are listed in Supplementary Table 14.

#### Supplementary Note 15: Additional software parameters

*Parameters not listed in Methods.* hifiasm: --ont --rl-cut 30000 -l 2 --telo-m TTTAGGG --dual-scaf, three error-correction rounds; chromap: --preset hic --remove-pcr-duplicates; minimap2 (sorghum coding sequences to assemblies): -x splice -k 12 -p 0.4 -N 20 -c; pairtools parse2: --min-mapq 1 --max-inter-align-gap 30 --report-position outer --report-orientation pair --add-pair-index --flip; ICE balancing: ignore_diags = 2, mad_max = 5, min_nnz = 10; hicFindTADs: --minDepth 300 kb, --maxDepth 1 Mb, --step bin size, delta 0.01; chromosight: detect --pattern loops --pearson 0.3; MACS2 and MACS3: -f BAMPE --keep-dup all; DIAMOND: --more-sensitive; TRF: 2 7 7 80 10 50 500; display models: chain bonds weighted 100, non-adjacent cis pairs weighted 1; liftover of the independent maize Hi-C: UCSC chain B73_RefGen_v4_to_Zm-B73-REFERENCE-NAM-5.0; chloroplast references for bisulfite conversion: maize NC_001666 (also used for tripsacum) and sorghum NC_008602.

#### Supplementary Note 16: Additional results

*Assembly.* Contig N50 was 165.6 Mb (hap1) and 156.7 Mb (hap2); the 18 chromosomes contained 12 (hap1) and 5 (hap2) gaps, and telomeric repeats were detected at 27 and 28 of 36 chromosome ends (Supplementary Table 1a–c). Differences in assembly size between the two haplotypes were mainly attributable to knob satellite. Hap2 was 0.10 Gb larger in total (3.56 versus 3.46 Gb), but its 18 chromosomes were 73 Mb shorter (3.19 versus 3.27 Gb; Supplementary Table 1b), because more sequence remained unplaced (366 versus 190 Mb). Using the knob k-mer set (Supplementary Note 1), we estimated that knob satellite accounted for

85% (hap2) and 84% (hap1) of the unplaced sequence. In total, hap2 carried 1,009 Mb of knob satellite versus 915 Mb in hap1 (699 versus 756 Mb on the chromosomes; knob k-mer set). After excluding knob satellite, the two haplotypes differed by 9 Mb (2,552 versus 2,543 Mb).

*Satellites and annotation.* In tripsacum, knob180 sub-arrays (median 1.4 Mb) alternated with short arrays of a diverged 171-bp satellite (Sat171), whereas in maize the gaps between knob180 arrays were filled by LTR retrotransposons. Knob180 monomers were homogeneous (identity ~0.94), whereas Sat171 was more diverged, consistent with an older repeat population (identity ~0.77). TR-1 arrays (8.5 Mb in hap1) lay at the chromosome tips, distal or adjacent to the knob blocks. None of these three satellites was detected in sorghum. Liftoff transferred 99.0% of gene models to hap1, and the two haplotypes were collinear along all 18 chromosomes (Supplementary Fig. 2a).

*Rate of fractionation in maize and tripsacum.* To assess whether fractionation rates changed after the maize–tripsacum split, we compared the observed share of post-split losses with the share expected under a constant rate of gene loss since the WGD. Across WGD ages of 4.8–11.9 Ma and split ages of 0.7–1.2 Ma, the expected post-split share ranged from 6% to 25%, which includes the maize share (17%). In tripsacum, 212 of 8,969 losses (2%) were assigned to the post-split branch, fewer than expected under every combination of these dates (two-sided binomial test; $P < 10^{-56}$).

*Data quality and reproducibility.* The numbers of valid pairs were 456, 421 and 234 million (MAPQ $\geq 1$; 191, 249 and 102 million at MAPQ $\geq 30$) in maize, sorghum and tripsacum, respectively; parsing all ligation junctions within reads gave 1.55 and 1.30 times as many valid contacts as standard Juicer processing in maize and sorghum. Compartment and insulation profiles were highly correlated between our pipeline and Juicer ($r = 0.95–1.00$; Supplementary Fig. 7c). Maize compartments agreed with an independent B73 dataset ($r = 0.90$; Supplementary Fig. 7d), and promoter accessibility correlated between ATAC-seq replicates 1 and 2 (Pearson $r = 0.88–0.94$; Supplementary Fig. 7e). Bisulfite conversion estimated from chloroplast CHH was $\geq$ 99% (Supplementary Fig. 7f), and maize gene-body CG methylation was highly correlated with an independent methylome ($r = 0.99$; Supplementary Fig. 7g). In the WGBS libraries (one per species), 98.9–99.5% of reads mapped, and median gene-body CHH methylation was 1.5% in sorghum, 0.9% in maize and 1.3% in tripsacum. Loops identified by each caller showed enrichment in aggregate peak analysis (1.5–3.2-fold across callers; 1.9–2.9-fold for consensus loops; Extended Data Fig. 3). A compartments accounted for 29.3% (sorghum), 32.0% (maize) and 40.9% (tripsacum) of 100-kb bins with a compartment eigenvector.

*Correlations among features.* Compartment state, TAD boundary density and promoter accessibility were weakly correlated at individual loci ($|\rho| \leq 0.15$ in all genomes), yet each grouped copies by subgenome, so the subgenome signals in Fig. 3 are largely independent. By contrast, gene-body CG and CHG methylation were strongly correlated ($\rho = 0.64–0.81$ in maize and tripsacum copies), but CG grouped copies by subgenome and CHG by species.

*Compartment and gene loss.* In the full model (binary compartment term and nine other features; Methods), the predicted proportions of loci with copy loss were 80.5% for ancestral B loci and 73.5% for ancestral A loci (likelihood-ratio $\chi^2 = 42.5$, $P = 7 \times 10^{-11}$). With E1 entered as a continuous score instead of the binary term, the compartment effect was +3.4 percentage points per s.d. toward B (95% CI 1.8–5.3), and this coding was used for the following sensitivity analyses. With gene density measured within 25 or 100 kb instead of 50 kb, the effect was +3.6 and +2.6, respectively ($P \leq 0.007$). With gene density over 250 kb ($\rho = 0.77$ with E1), it was +1.7 ($P = 0.15$). On the 9,870 model loci whose compartment agreed between sorghum and Setaria (of 9,877 such loci; Supplementary Fig. 8b), it was +3.4 (95% CI 1.7–5.3; $P = 0.001$; binary term, 79.9% versus 72.7%; Supplementary Table 6). When a compartment × expression term was added to the final model (compartment, expression, gbM and promoter accessibility), the interaction coefficient was positive (0.14 on the logit scale; likelihood-ratio $P = 0.014$; 5-Mb block bootstrap 95% CI 0.02–0.25, $P = 0.024$), indicating a weaker negative association between expression and copy loss at B loci. Across expression quintiles from lowest to highest, loss frequencies at B versus A loci were 86.4% versus 83.8%, 82.4% versus 79.2%, 84.6% versus 76.9%, 82.3% versus 72.6% and 66.7% versus 54.9% (odds ratios 1.23, 1.23, 1.65, 1.75 and 1.64). The interaction coefficient had the same sign without the *Setaria*-ortholog requirement (13,483 loci; $P = 0.043$) and on the 9,870 compartment-concordant loci ($P = 0.066$).

*Pairwise contrasts.* To quantify differences in centromere clustering, we subtracted the Cen score of the sister lineage or wild type from that of each whole-genome duplication (WGD) lineage in Fig. 6 or the *cap-d3* knockout, respectively. The 95% CIs combined the delete-one-chromosome jackknife standard errors of the two maps ($\log_2$ scale, delta method). The estimated contrasts were: *Zea mays* +0.83 (0.28 to 1.38) and tripsacum +0.65 (0.07 to 1.23) against sorghum; *Brassica rapa* +1.30 (0.46 to 2.13) and *B. oleracea* +0.42 (−1.26 to 2.10) against *Isatis tinctoria*; *X. laevis* +0.95 (0.71 to 1.18) against *X. tropicalis*; *cap-d3* +1.20 (−0.65 to 3.06) against wild type; and *Brachypodium hybridum* −0.06 (−0.61 to 0.49) against *B. stacei*.

#### Supplementary Tables

Supplementary Tables 1–18 are provided as a separate Excel file.

##### Supplementary Table 1

a, Assembly statistics: haplotype-resolved Pete2, two published tripsacum references and maize B73. b, Chromosome lengths of Pete2 haplotypes (Mb). c, Hap1 chromosome ends: telomere repeat (kb within 500 kb of the end) and knob satellite content (Mb within the outer 1, 5 and 20 Mb). d, k-mer quality of Pete2: GenomeScope2 and Merqury ($k = 21$).

#### Supplementary Table 2

a, Ancestral-chromosome and subgenome assignment of the 37 maize segments painted in Fig. 1d. b, Reconstruction of the two post-WGD ancestral chromosome lineages per sorghum chromosome.

#### Supplementary Table 3

Tripsacum subgenome assignment per chromosome (Pete2 hap1).

#### Supplementary Table 4

Fractionation timing per ancestral locus (two-haplotype rule for tripsacum).

#### Supplementary Table 5

Ancestral (sorghum) predictors of gene loss: agreement with the retained maize and tripsacum copies, and collinearity among predictors; compartment difference within strata; maize–tripsacum agreement of local TE content.

#### Supplementary Table 6

Estimates of the gene-loss models (Fig. 2d–g; Extended Data Fig. 4b–d).

#### Supplementary Table 7

Loci retained in all four copies, defined on Pete2: compartment results.

#### Supplementary Table 8

Bootstrap support of the loop subgenome tree and CHG species tree for the Pete2 locus set.

#### Supplementary Table 9

Share of A compartment at the arm end under five arm-end definitions.

#### Supplementary Table 10

Compartment change versus rearrangement index (Spearman $\rho$) under five arm-end definitions, and by route of the arm-position change (Fig. 4b).

#### Supplementary Table 11

TAD boundary change versus DNA length change and versus the fractionation index (pre-specified measures; a), and share of the subgenome 2 boundary deficit in segments with extra subgenome 2 gene loss (post hoc; b).

#### Supplementary Table 12

Centromere-clustering z-score (zCEN) and hub statistic under five arm-end definitions, with and without TRF satellite masking.

#### Supplementary Table 13

HLM centromere-core ratio per genome ($\alpha = 10^{-5}$; 2,000 random draws, so the smallest attainable P is 1/2,001).

#### Supplementary Table 14

Species, genome copies, condensin II and SMC copy numbers, CAP-G2/CAP-D3 dosage deficit and Cen score (Fig. 6).

#### Supplementary Table 15

Change in Cen score of each WGD lineage relative to its unduplicated sister lineage, and of Arabidopsis condensin mutants relative to wild type (Fig. 6f).

#### Supplementary Table 16

Genome assemblies and sequencing datasets used in this study: species, data type, tissue, accession and use.

#### Supplementary Table 17

Sensitivity of the subgenome compartment result to the arm mask.

#### Supplementary Table 18

Ancestral-state results repeated with Setaria italica as a second diploid outgroup (Supplementary Figs. 6, 8, 9 and 11).

### Supplementary Figures

#### Supplementary Figure 1

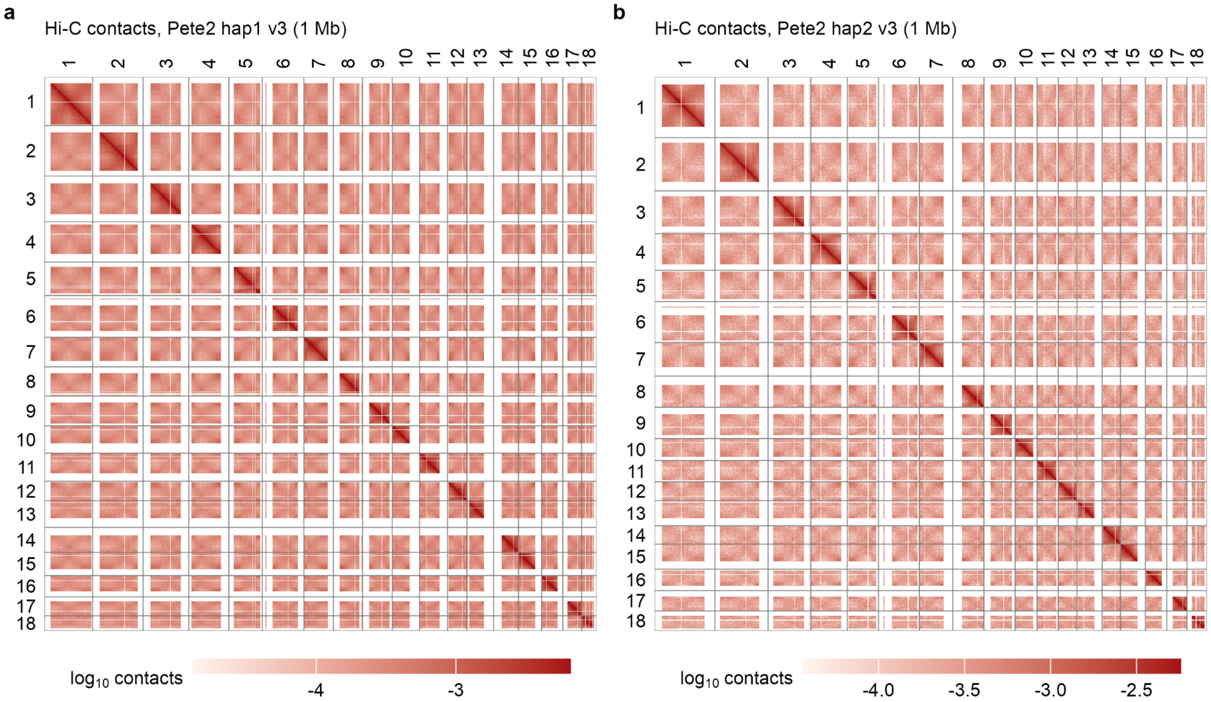


***Genome-wide Hi-C contact maps of the two Pete2 haplotypes.*** Maps show $\log_{10}$ ICE-balanced contacts in 1-Mb bins. **a**, Hap1 processed with the fragment-aware pairtools pipeline used for all 3D analyses (all reads; mapping quality (MAPQ) $\geq 30$ in the map shown). **b**, Hap2 processed with chromap using 20% of reads (the subsample used for phasing and scaffolding). Color scales differ between panels. Bins inside knob180 arrays were assigned no balancing weight because reads could not be mapped uniquely within them.

### Supplementary Figure 2

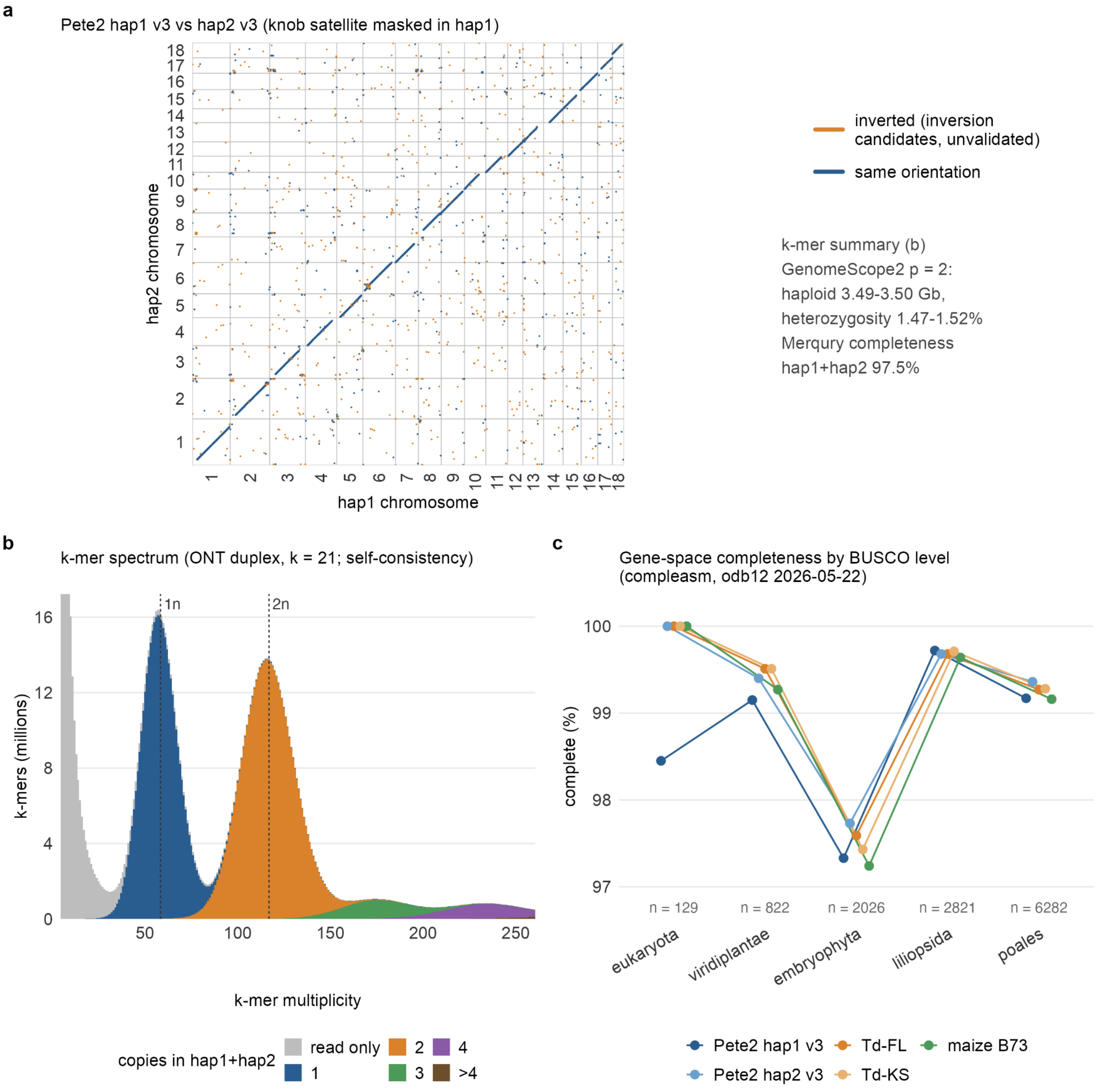



***Haplotype collinearity, k-mer consistency and gene-space completeness.*** **a**, Whole-genome alignment of hap1 (knob satellite masked) against hap2 (Supplementary Note 1; primary hits ≥ 10 kb). Blue, same orientation; orange, inverted. **b**, Copy-number spectrum of Oxford Nanopore (ONT) 21-mers in hap1+hap2 (Merqury): the 1n peak (~58×) contains k-mers present once in the two haplotypes (heterozygous sequence), and the 2n peak (~117×) contains k-mers present twice (shared sequence). GenomeScope2 (ploidy p = 2): haploid length 3.49–3.50 Gb, heterozygosity 1.47–1.52%; Merqury completeness of hap1+hap2, 97.5%. **c**, compleasm completeness at five Benchmarking Universal Single-Copy Orthologs (BUSCO) levels (odb12, release 2026-05-22) for the two Pete2 haplotypes, the published tripsacum assemblies Td-FL and Td-KS, and maize B73; n, number of BUSCO genes at each level. Poales completeness: hap1 99.2%, hap2 99.4%, Td-FL 99.3%, Td-KS 99.3%, B73 99.2%.

#### Supplementary Figure 3

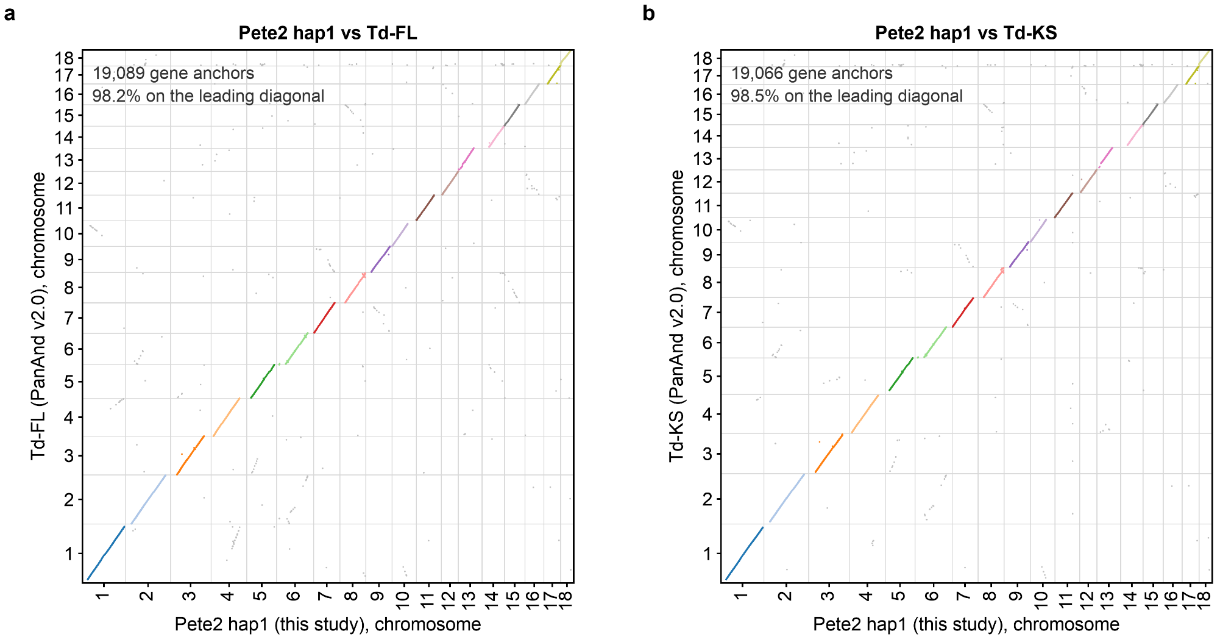


***Chromosome-level correspondence between Pete2 and both published Tripsacum dactyloides references.*** **a**,**b**, Whole-genome gene-anchor dot plots between Pete2 hap1 (this study, x axis) and Td-FL_9056069_6 (a) or Td-KS_B6_1 (b) (Pan-Andropogoneae (PanAnd) v2.0; y axis). Each point is a sorghum gene anchor aligned directly to the two assemblies compared (Methods), without a chromosome constraint; leading-diagonal anchors are colored by chromosome. All 18 chromosomes show one-to-one correspondence in the same orientation; 98.2% (Td-FL; $n = 19,089$) and 98.5% (Td-KS; $n = 19,066$) of anchors lie on the leading diagonal, and the largest off-diagonal group contains 29 genes.

### Supplementary Figure 4

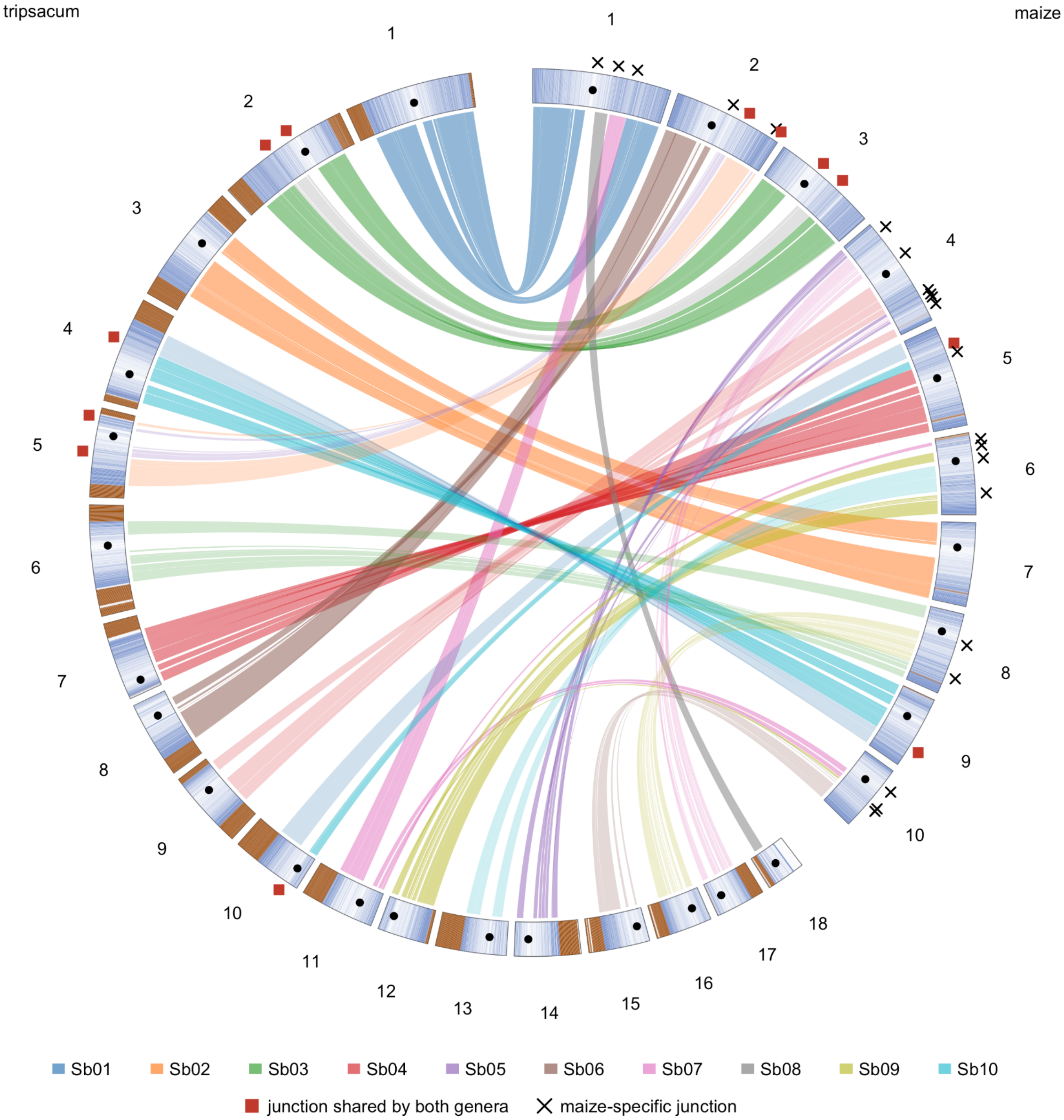


***Chromosome composition and synteny of tripsacum Pete2 hap1 and maize B73.*** Circular plot of the 18 tripsacum chromosomes (left) and the 10 maize chromosomes (right), scaled by physical length. Outer track, knob satellite (brown; fraction of each 1-Mb bin) over gene density (blue); knob satellite is knob180 (RepeatMasker family TE_00018388; Methods) in tripsacum and EDTA knob features in maize. Black dots, centromeres. Symbols outside the ring, rearrangement junctions shared by maize and tripsacum (red squares; $n = 6$) and specific to maize (black crosses; $n = 21$). Ribbons, syntenic blocks of at least five consecutive conserved genes between the same subgenome of the two genera, colored by ancestral sorghum chromosome (Sb01–Sb10); dark shades, subgenome 1; light shades, subgenome 2.

### Supplementary Figure 5

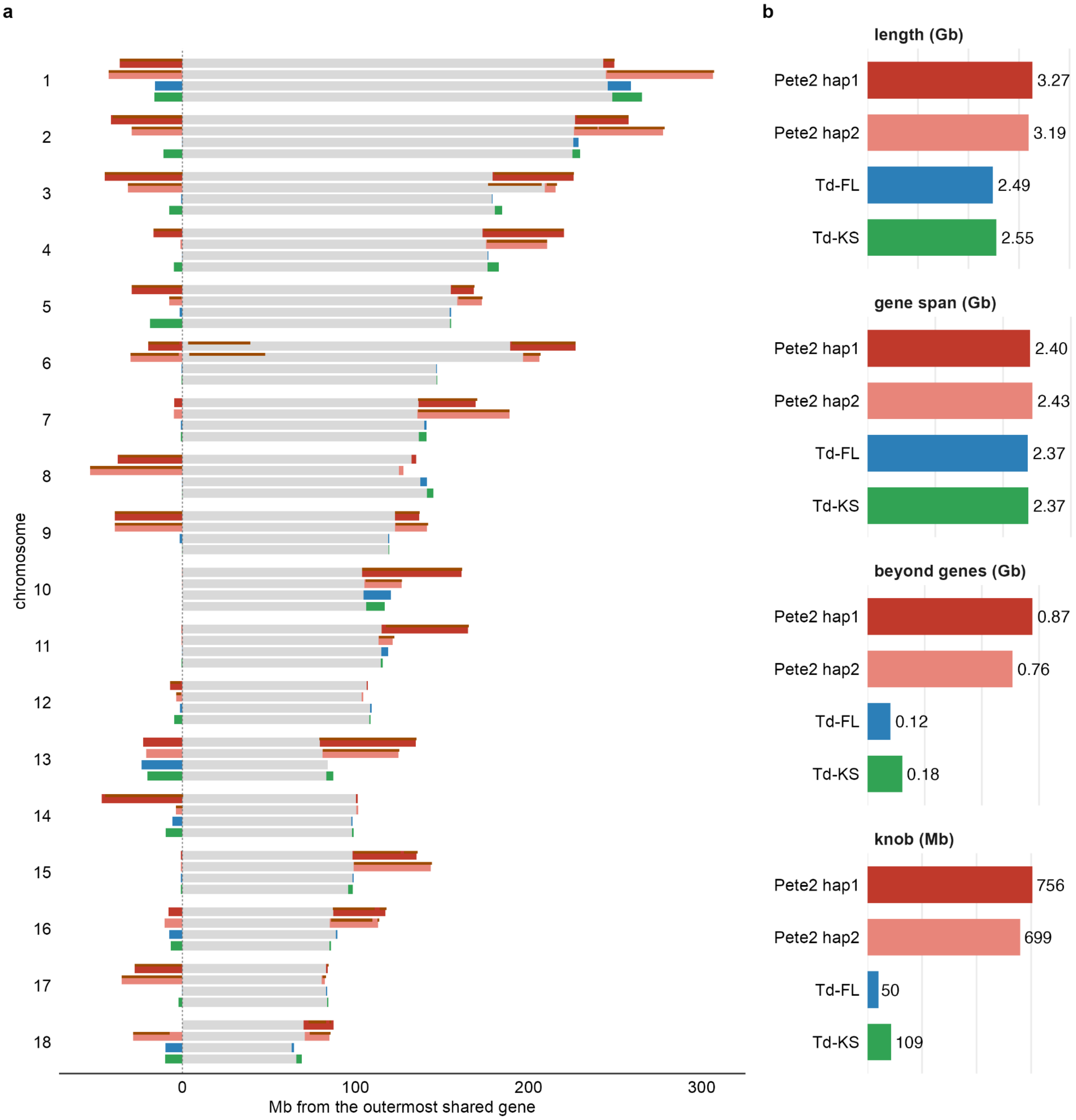



***Terminal knob satellite extends beyond the gene space shared by Pete2 and published tripsacum assemblies.*** **a**, Chromosomes 1–18 of Pete2 hap1 (dark red) and hap2 (light red), Td-FL (blue) and Td-KS (green), aligned at the outermost shared gene anchor (dotted line, 0 Mb). Gray, span between the outermost shared anchors; colored, sequence beyond them at each end; brown strip, Pete2 knob satellite (1-Mb bins in which ≥ 50% of 21-mers belong to the knob k-mer set). Anchors, 17,810 sorghum genes on the same chromosome in all four assemblies (≥ 362 per chromosome; Supplementary Note 1). **b**, Totals over chromosomes 1–18: assembly length, gene-anchored span, sequence beyond the outermost shared genes, and knob satellite. The gene-anchored span is similar across the four assemblies (2.37–2.43 Gb), and the additional 0.58–0.75 Gb in Pete2 lies beyond the outermost genes (hap1 0.87 Gb, hap2 0.76 Gb, versus 0.12 Gb in Td-FL and 0.18 Gb in Td-KS). This additional sequence consists mostly of knob satellite (knob k-mer set: hap1 756 Mb, hap2 699 Mb, versus 50 and 109 Mb). In hap1, knob satellite forms terminal blocks of 12–54 Mb on 26 of 36 chromosome ends (28 in hap2). Blocks consist of knob180 sub-arrays (~1.4 Mb) alternating with ~41-kb Sat171 spacers (Extended Data Fig. 1c; Supplementary Note 16). Telomere arrays were found at 0 of 36 chromosome ends in Td-FL and 13 of 36 in Td-KS.

### Supplementary Figure 6

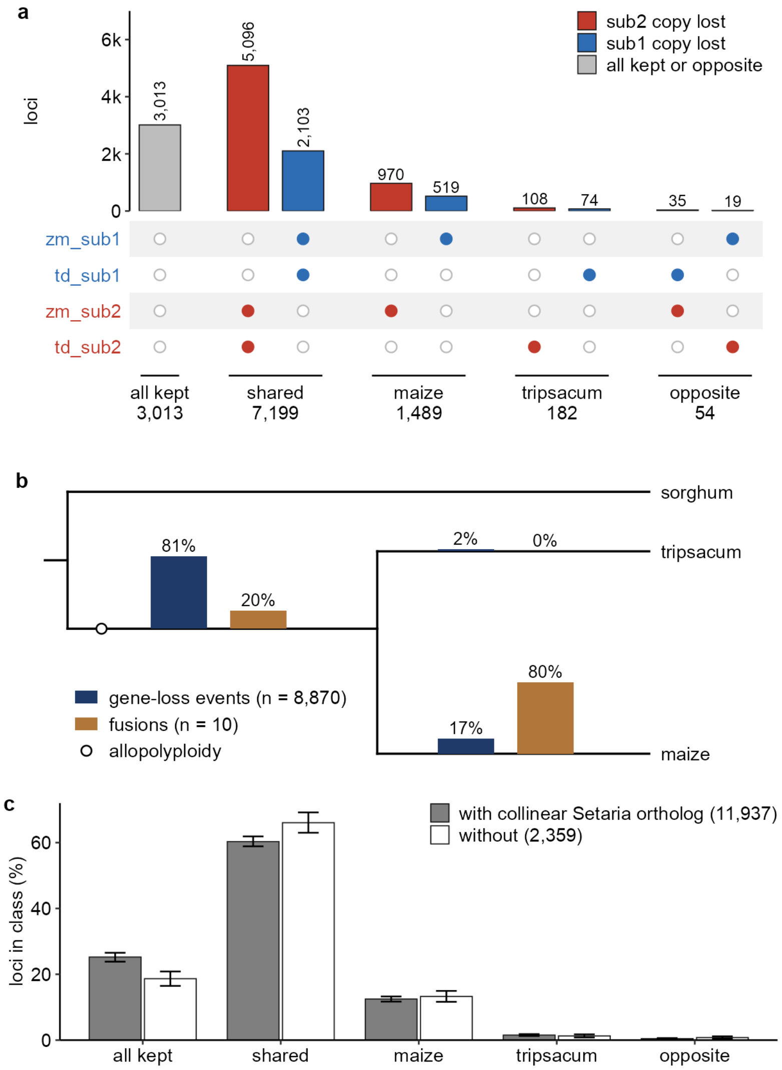


***Gene-loss classes and timing are similar after excluding loci without collinear Setaria orthologs.*** **a**, Copy retention as in Fig. 1f for the 11,937 sorghum-anchored loci (of 14,296) that have a collinear *Setaria* ortholog, that is, genes present in both diploid outgroups. Filled dot, lost copy; open dot, retained copy; bars, sub2 lost (red), sub1 lost (blue), or all retained or opposite (gray); totals for each class are shown below. Class shares are within 1 percentage point of Fig. 1f (shared 60.3% versus 61.3%), and the sub2 share of shared losses is similar (70.8% versus

70.9%). **b**, Share of the 8,870 gene-loss events (navy) and of the 10 fusions (brown; already polarized with *Setaria* and sorghum) on each branch, as in Fig. 1g; open circle, allopolyploidy. Of the losses, 81.2% fall before the maize–tripsacum split (81.3% for all loci). **c**, Percentage of loci in each class for loci with (gray; 11,937) or without (white; 2,359) a collinear *Setaria* ortholog. Loci without a collinear *Setaria* ortholog are less often fully retained (18.7% versus 25.2%) but show a similar distribution of losses across branches (82.0% versus 81.2% before the split). Error bars, 95% CIs from a 5-Mb block bootstrap (1,000 replicates). Values are provided in Supplementary Table 18.

### Supplementary Figure 7

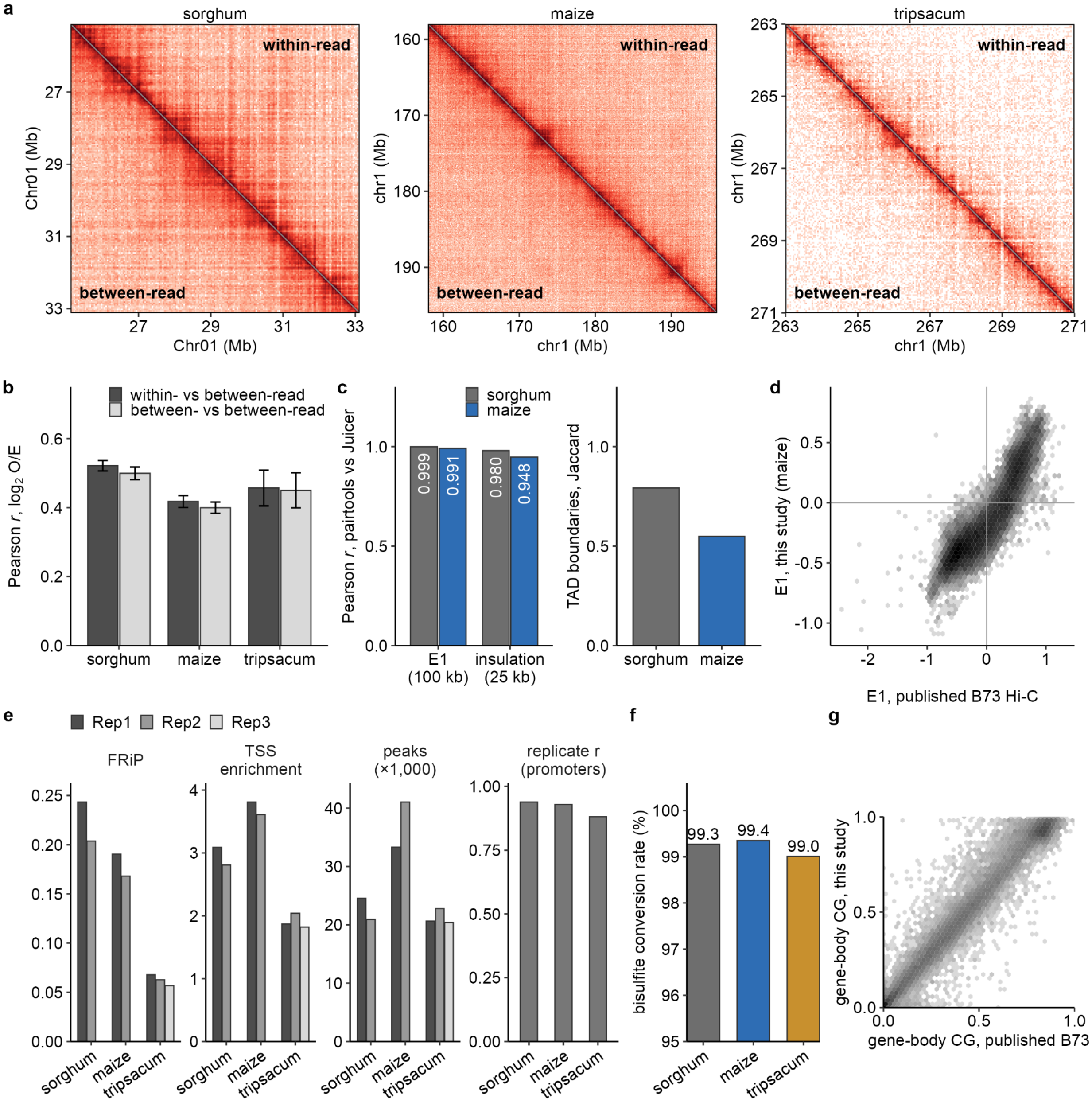


***Multi-segment parsing increases contact recovery from four-enzyme Hi-C while retaining similar estimates of 3D genome organization.*** **a**, Contact maps of one chromosome 1 window per species (sorghum Chr01:25.1–33.1 Mb and tripsacum chr1:263–271 Mb, 40-kb bins; maize chr1:158–196 Mb, 100-kb bins; MAPQ $\geq$ 30). Upper triangle, within-read contacts; lower triangle, between-read contacts; both downsampled to the same depth (sorghum, 388,888; maize, 709,717; tripsacum, 59,457); color, $\log_{10}(\text{count} + 1)$. **b**, Agreement of $\log_2$ O/E maps (10-kb bins, 20 kb–2 Mb, MAPQ ≥ 30) at matched depth: within-read contacts versus half the between-read contacts (dark), and two halves of the between-read contacts (light). Bars, means across chromosomes (sorghum and maize, $n = 10$; tripsacum, $n = 18$); error bars, s.d. **c**, Comparison of this pipeline with Juicer (same reads, MAPQ ≥ 30): Pearson r for E1 (100 kb) and insulation score (25-kb bins, 250-kb window), and Jaccard index for TAD boundaries. Gray, sorghum; blue, maize. **d**, Maize E1 (100 kb) versus an independent B73 dataset (GSE161294, replicate 1); shading, number of bins (darker shading indicates more bins). Pearson $r = 0.90$; 84% of 19,923 bins had the same A/B assignment. **e**, ATAC-seq quality per replicate: fraction of reads in peaks, TSS enrichment, peak number (shades, Rep1–Rep3) and correlation of promoter insertions between replicates 1–2 (gray). **f**, WGBS bisulfite conversion estimated from chloroplast CHH sites. **g**, Maize gene-body methylation versus an independent B73 leaf methylome (GSE120304)[28]: Pearson $r = 0.99$ (CG) and 0.98 (CHG) ($n = 36,443$ and 36,483 genes); density is shown for CG (shading as in d). See Supplementary Notes 6 and 8.

### Supplementary Figure 8

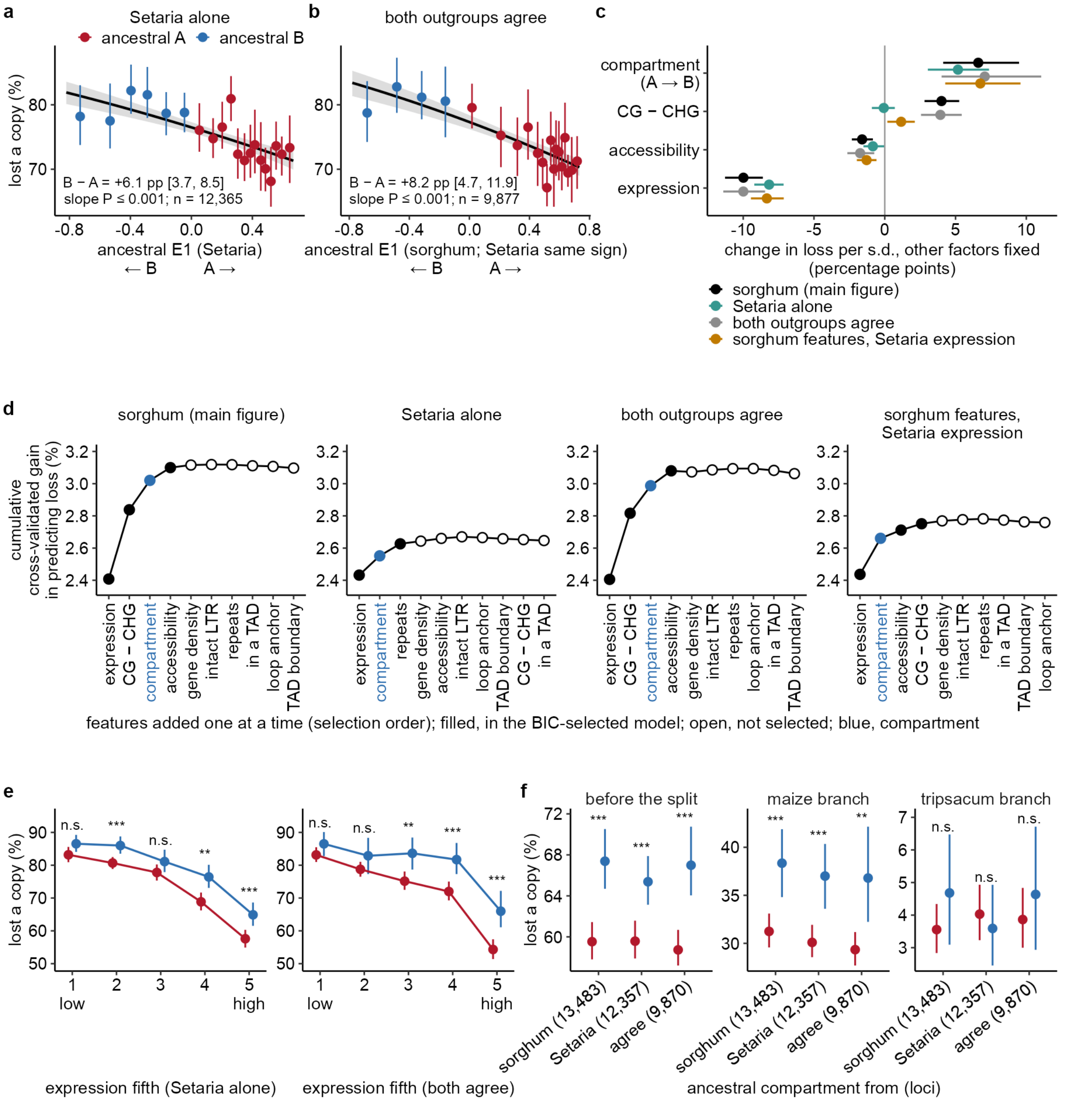



***The association between compartment and gene loss is retained when ancestral features are derived from Setaria.*** **a**,**b**, Fig. 2c with ancestral E1 from *Setaria* (a; B − A = +6.1 percentage points (pp), 95% CI 3.7–8.5; n = 12,365) or at loci where sorghum and *Setaria* E1 have the same sign (b; +8.2 pp, 95% CI 4.7–11.9; n = 9,877). Points, 20 E1 groups (red, ancestral A; blue, ancestral B); line, logistic fit with 95% CI. **c**, Change in predicted loss per s.d. in the final model, holding other factors fixed (compartment, A → B). With *Setaria*, the compartment odds ratio is 1.35 (+5.2 pp, 95% CI 3.0–7.4) versus 1.48 with sorghum; the CG − CHG term is not retained with *Setaria* features. **d**, Cumulative cross-validated gain in predicting loss as ancestral features are added one at a time in forward-selection order (BIC), as in Fig. 2d, for the four model versions in c. Filled points, features in the BIC-selected model; open points, not selected; blue, compartment, which is selected in every version (second, after expression, with *Setaria* features). **e**, Loss of ancestral A and B loci by quintile of ancestral expression. **f**, Loss on each branch among loci with both copies at the start of the branch; ancestral compartment from sorghum, *Setaria* or both (number of loci below). With *Setaria*, the excess loss at B loci is +5.8 pp before the split and +6.9 pp on the maize branch (both $P \leq 0.001$). Error bars, 95% CIs (5-Mb block bootstrap). Asterisks, two-sided bootstrap P values for B − A (n.s., $\geq 0.05$; *, $< 0.05$; **, $< 0.01$; ***, $\leq 0.001$). Values are provided in Supplementary Table 18.

### Supplementary Figure 9

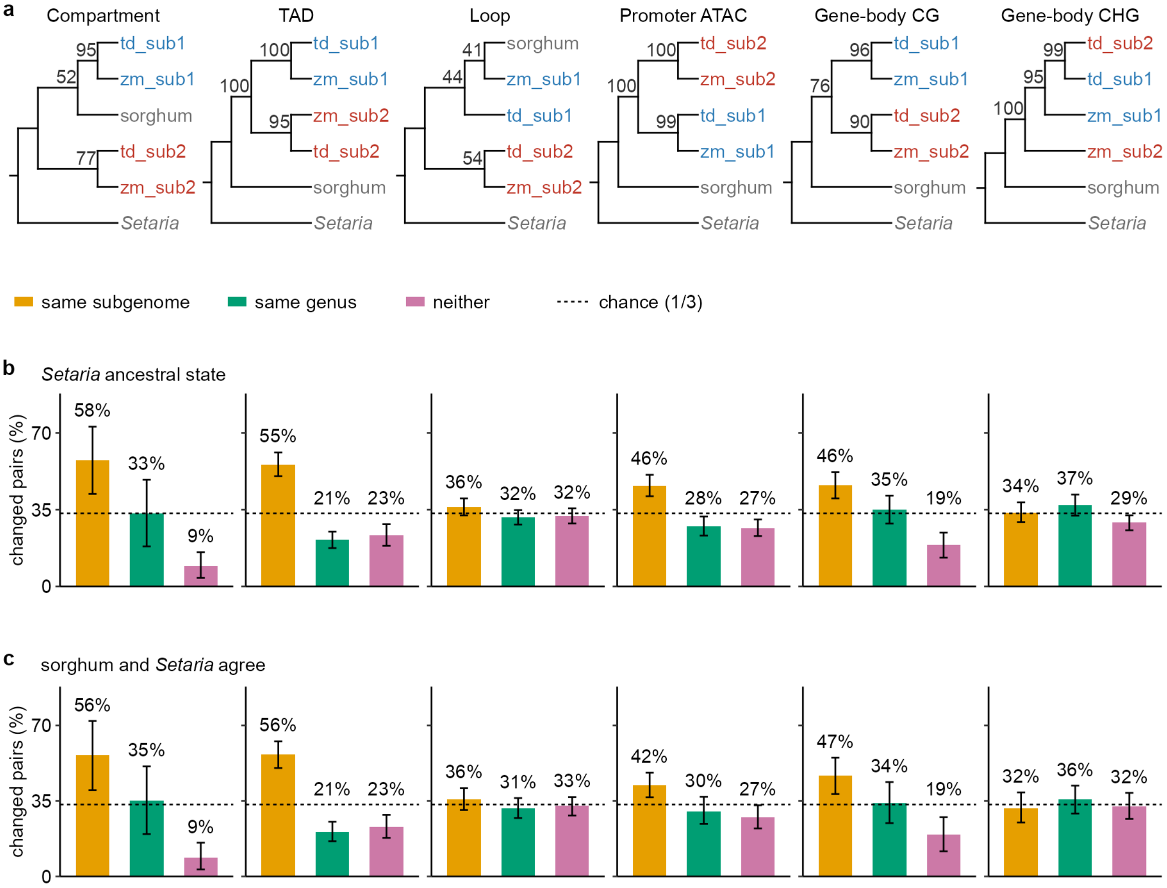


***Subgenome relationships among the four copies are supported using alternative outgroups.*** **a**, Neighbor-joining trees of *Setaria*, sorghum and the four copies (td, tripsacum; zm, maize; blue, sub1; red, sub2) for each feature (distance $1 - \text{Spearman } \rho$ across ancestral loci with values in all six genomes), rooted on *Setaria*. Node labels, percentage support from 500 bootstrap replicates over 5-Mb ancestral blocks. Trees use 2,666 (compartment), 1,109 (TAD), 2,647 (loop), 2,145 (ATAC), 2,140 (gene-body CG) and 2,141 (gene-body CHG) loci. After both outgroups are pruned, the subgenome split is recovered for compartment (99.6%), TAD (100%), ATAC (100%), gene-body CG (96.6%) and loop (77%); gene-body CHG groups copies by genus

(99.2%). **b**,**c**, Loci at which exactly two of the four copies differ from the ancestral state, classified by the pair of copies with the changed state: same subgenome (orange), same genus (green) or neither (pink). The ancestral state is defined by *Setaria* (b), or the analysis is restricted to loci at which sorghum and *Setaria* share a state (c). Dashed line, chance expectation (1/3). Error bars, 95% CIs from 1,000 block bootstraps; P, one-sided permutation test of maize subgenome labels within 5-Mb blocks (compartment, TAD, loop, ATAC, CG and CHG: b, $n =$ 446, 325, 924, 480, 169 and 487, $P = 0.001$, $\leq 0.0005$, 0.11, $\leq 0.0005$, $\leq 0.0005$ and 0.089; c, $n =$ 347, 239, 432, 291, 103 and 237, $P = 0.002$, $\leq 0.0005$, 0.22, 0.0025, 0.0015 and 0.6). Values are provided in Supplementary Table 18.

### Supplementary Figure 10

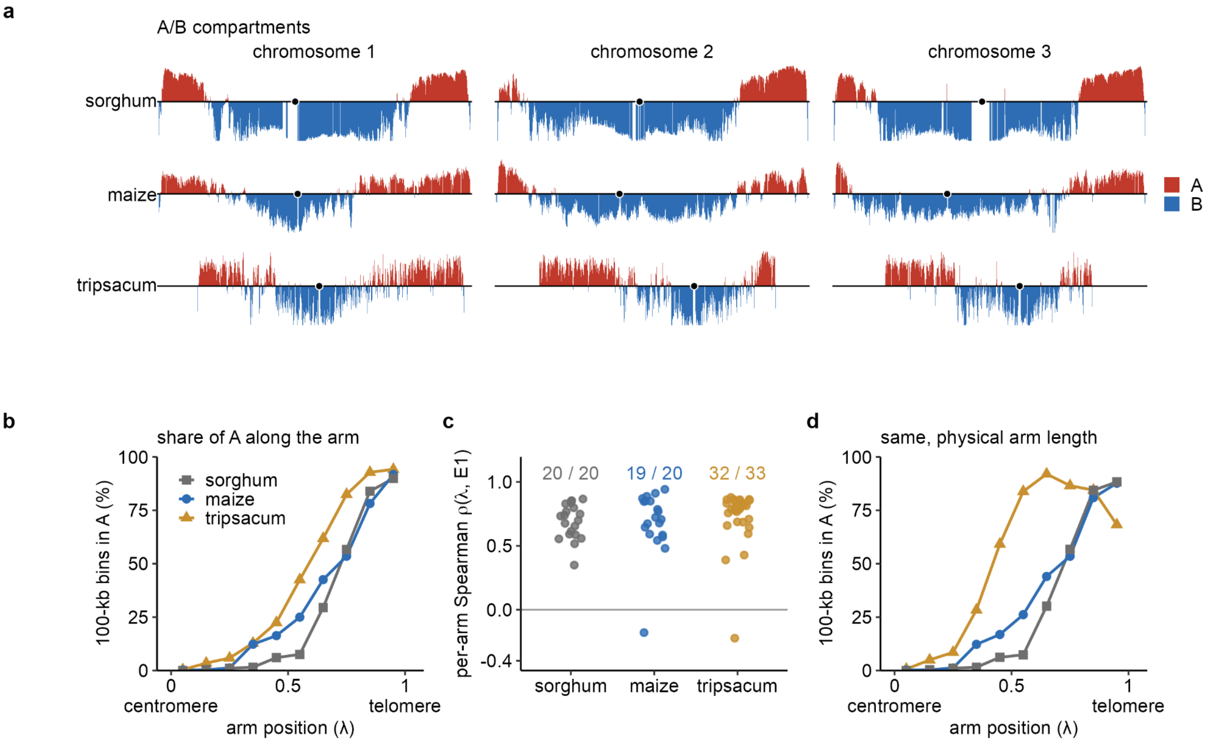


***A/B compartment identity is associated with position along chromosome arms in all three genomes.*** **a**, A/B compartment profiles of chromosomes 1–3 in sorghum, maize and tripsacum at 100-kb resolution (red, A; blue, B), with chromosomes scaled to the same width; in tripsacum, the gene-free terminal knob arrays have no compartment score and are left blank. Black dots indicate centromeres (centromeric satellite arrays in sorghum; CentC satellite arrays in maize and tripsacum). **b**, Percentage of 100-kb bins in compartment A in ten intervals of relative arm position $\lambda = |x - c|/Larm$, where x is the bin midpoint, c is the centromere and Larm is the gene-space arm length (Methods); the same $\lambda$ is used for genes and segments in Fig. 4. **b–d**, Gray, sorghum; blue, maize; ochre, tripsacum (squares, circles and triangles in b and d). The percentage of A bins increases from nearly 0% at $\lambda < 0.1$ to 89.9% (sorghum), 91.8% (maize)

and 94.2% (tripsacum) at $\lambda > 0.9$; in tripsacum this value depends on the arm-end definition (62.5–94.2% across five definitions; Supplementary Table 9). **c**, Spearman correlation ($\rho$) between $\lambda$ and the compartment score (E1, first eigenvector of the Hi-C matrix) for each chromosome arm (points); numbers, counts of arms with positive $\rho$ relative to all arms (sorghum, 20 of 20; maize, 19 of 20; tripsacum, 32 of 33 unmasked arms). **d**, As in b, with $\lambda$ calculated from the physical arm length (centromere to chromosome end). In tripsacum, the terminal knob arrays lengthen the arms, and the share of A bins peaks at 92% at $\lambda = 0.6–0.7$ and falls to 68% at $\lambda > 0.9$.

#### Supplementary Figure 11

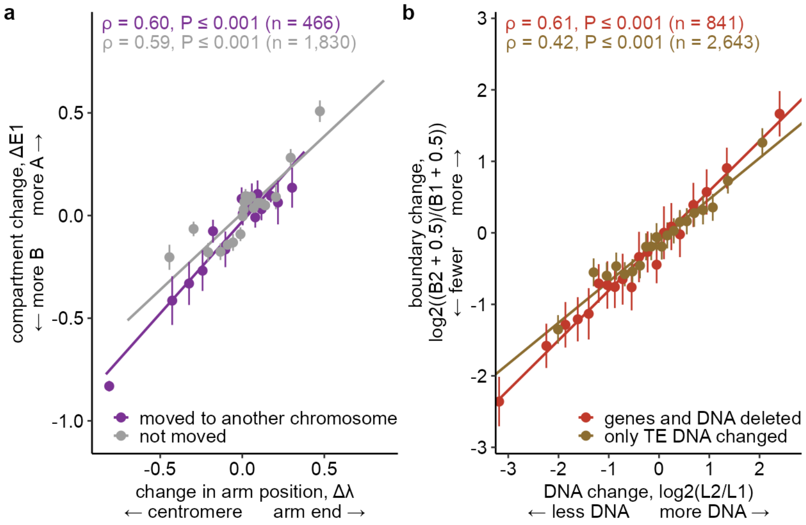


***Arm-position and TAD-boundary associations are retained in Setaria-collinear segments and intervals.*** **a**, Fig. 4b restricted to segments whose anchor genes have syntenic *Setaria* orthologs (same definition as Supplementary Fig. 6), on one *Setaria* chromosome and in collinear order. Association between compartment change and change in arm position: $\rho = 0.60$ (95% CI 0.34–0.79) for segments moved to another chromosome (purple; n = 466 segment–branch pairs)

and 0.59 (95% CI 0.45–0.69) for segments not moved (gray; n = 1,830). Assigning moved or not-moved status only where sorghum and *Setaria* agree on the ancestral chromosome gives $\rho$ = 0.62 (n = 458) and 0.59 (n = 1,822). **b**, Fig. 4d restricted to *Setaria*-collinear intervals in which every lost gene also has a syntenic *Setaria* ortholog. Association between TAD-boundary change and DNA change: $\rho$ = 0.61 (95% CI 0.55–0.67) for intervals where genes and their DNA were deleted (red; n = 841) and 0.42 (95% CI 0.38–0.46) for intervals where only TE DNA was lost or gained (brown; n = 2,643). Points, means of 20 bins ± 1.96 s.e.m.; lines, least-squares fits; $\rho$, Spearman correlation, with 95% CIs from 1,000 bootstrap replicates over 5-Mb sorghum blocks. P values (all ≤ 0.001) are from 1,000 permutations within sorghum chromosomes. Values are provided in Supplementary Table 18.

#### Supplementary Figure 12

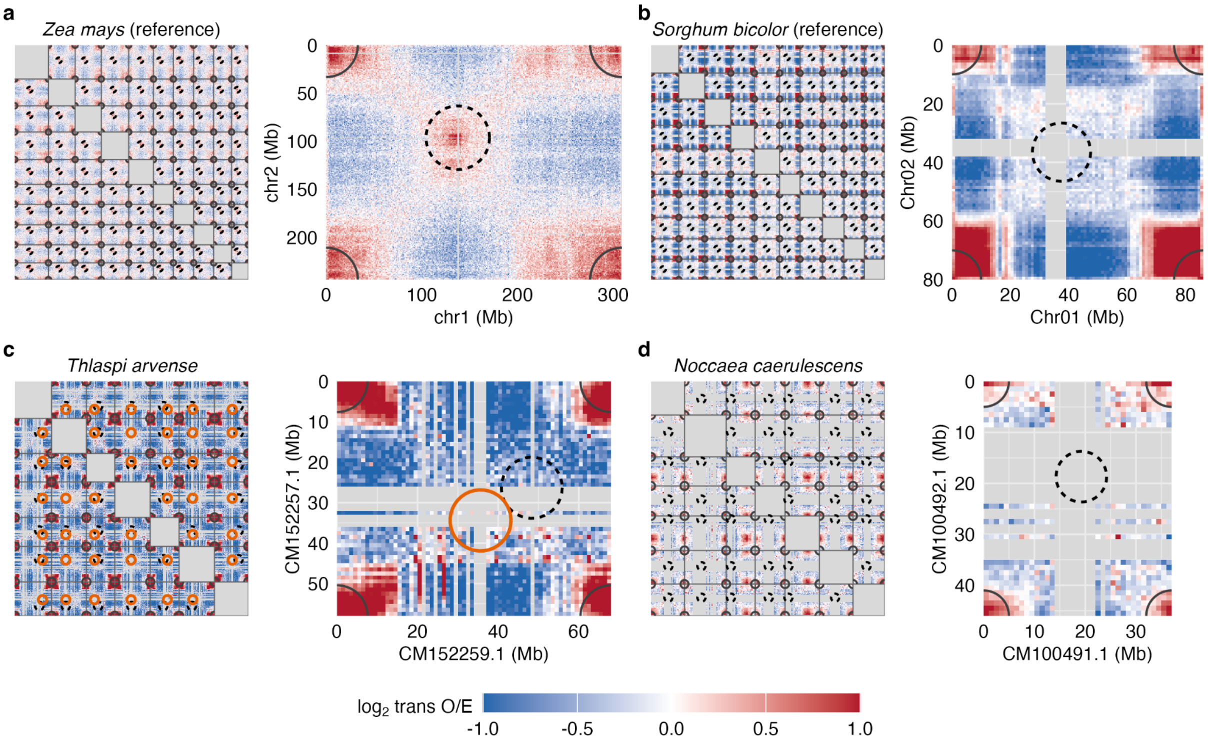

***Species whose centromere crossings could not be scored because of map quality.*** a–d, Left, whole-genome interchromosomal map (contacts for each chromosome pair divided by their mean, $\log_2$ observed/expected, −1 to 1; gray, unmappable bins and intrachromosomal blocks); right, enlarged view of one chromosome pair. Dashed circles, centromere crossings (intersections of the centromeric rows and columns of a chromosome pair); gray arcs, telomere corners. **a**, Maize (reference): contact enrichment at every centromere crossing, seen as a central spot in the enlarged pair. **b**, Sorghum (reference): no enrichment at centromere crossings. **c**, *Thlaspi arvense*: the published centromere positions (black) lie 6–13 Mb from the coverage-defined centromeres (orange) on 4 of 7 chromosomes; the enlarged view shows the two chromosomes with the largest offsets. **d**, *Noccaea caerulescens*: the centromeric regions are unmappable, leaving no mapped contacts at the crossings.

### Supplementary Figure 13

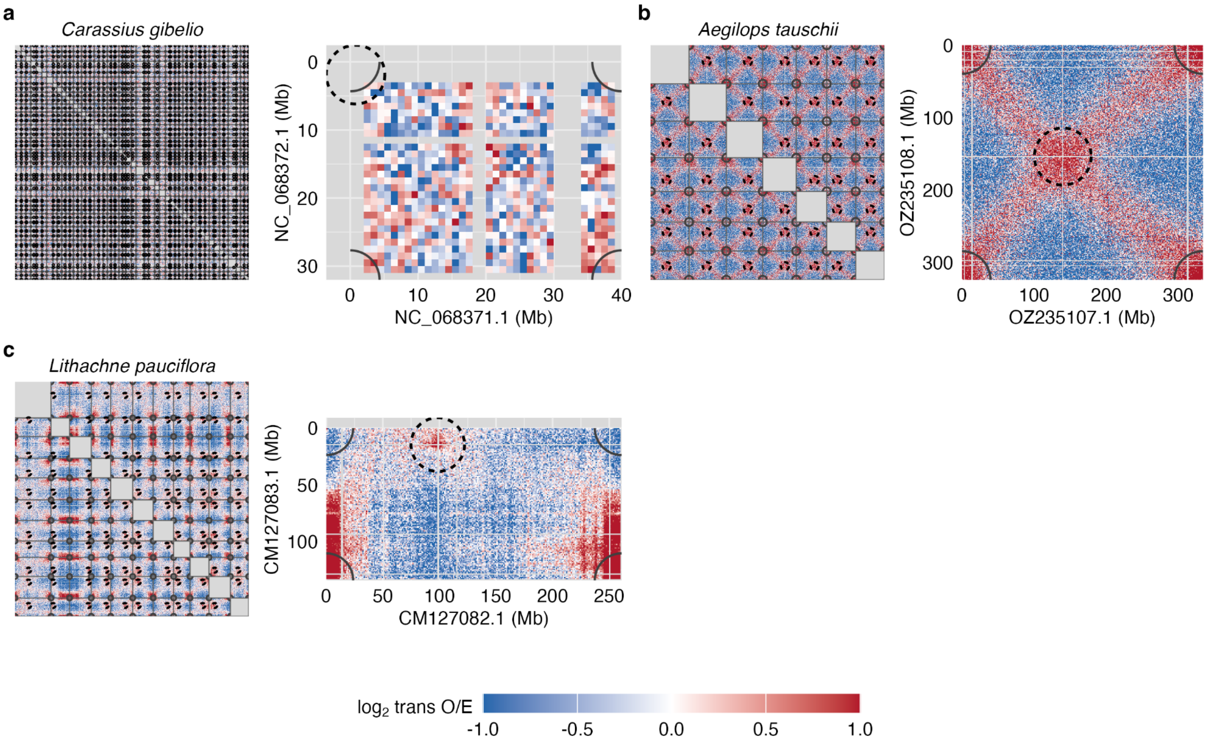


***Species whose centromere crossings could not be scored because of chromosome shape.*** **a–c**, Maps and symbols as in Supplementary Fig. 12 (left, whole-genome interchromosomal map; right, enlarged view of one chromosome pair), which includes the maize and sorghum reference maps. **a**, *Carassius gibelio*: most centromeres lie at chromosome ends, and crossings therefore coincide with telomere corners. **b**, *Aegilops tauschii* (Triticeae, excluded before analysis): X-shaped arm-to-arm alignment passes through the crossings; *Phaseolus vulgaris*, *Otatea glauca* and *Guadua angustifolia* show the same pattern and were also excluded (not shown). **c**, *Lithachne pauciflora*: centromeres lie close to chromosome ends, preventing separation of centromere and telomere contacts.
